# Strand-specific Cas13 knockdown reveals regulatory roles of enhancer RNA transcripts in zebrafish development

**DOI:** 10.64898/2026.12.21.775776

**Authors:** Simone Kess, Andreas Pittroff, Juliana Schwab, Jonah Luka Voigt, Peter Walther-Richter, Elisabetta Ada Cavalcanti-Adam, Gerrit Begemann, Claus-D. Kuhn

**Affiliations:** RNA Biochemistry, Medical Campus Upper Franconia (MCO), University of Bayreuth, Bayreuth, Germany; Cellular Biomechanics, University of Bayreuth, 95447 Bayreuth, Germany; Developmental Biology, University of Bayreuth, 95447 Bayreuth, Germany

## Abstract

Enhancers control the spatial and temporal expression of genes throughout development and adult life. Besides orchestrating target gene expression, enhancers are themselves transcribed into capped, non-polyadenylated and thus short-lived enhancer RNAs (eRNAs). Although eRNAs have been implicated in transcriptional regulation, direct evidence for a functional role in an organismal context remains scarce. Here, we profiled enhancer transcription at three stages of zebrafish embryogenesis using capped small RNA sequencing and integrated it with histone modifications to identify active enhancers. We then used CRISPR–RfxCas13d to deplete eRNAs from two uni-directionally transcribed *tbxta* enhancers and from the bidirectionally transcribed Lateral Stripe Element (LSE) of the proneural gene *neurog1*. Knockdown of *tbxta*-associated eRNA reduced *tbxta* expression without an overt phenotype. In contrast, depleting the LSE eRNAs individually or in combination had distinct effects on *neurog1* expression and impaired Rohon-Beard neuron development. Last, using single-molecule fluorescence in situ hybridization to quantify *neurog1* transcription at single cell level, we demonstrated that sustained *neurog1* transcription depends on the presence of LSE eRNAs. Our findings establish CRISPR–RfxCas13d as a tool for the functional analysis of eRNAs *in vivo*, and they show that individual transcripts from the same enhancer might contribute unequally to target gene regulation.

**GRAPHICAL ABSTRACT:** 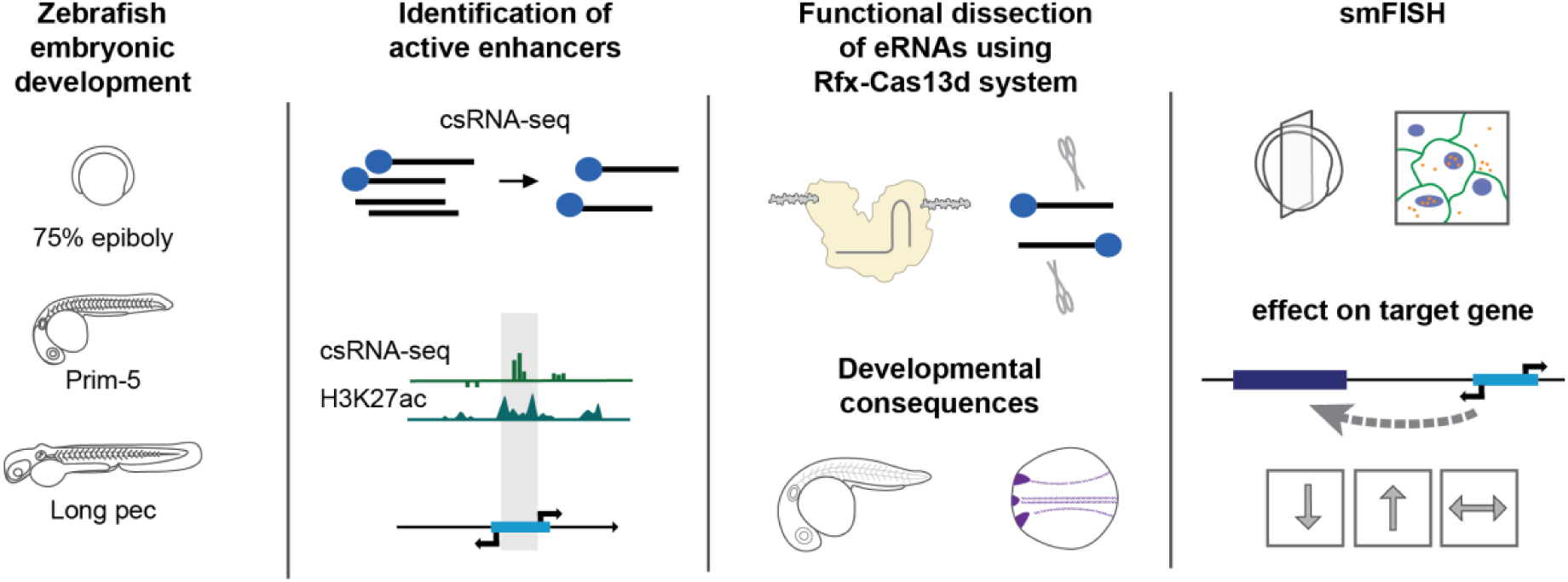

## INTRODUCTION

Enhancers are regulatory DNA elements that control the spatiotemporal gene expression programs that are essential for development, cell fate determination, and tissue homeostasis (Heinz et al., 2015; Schoenfelder & Fraser, 2019; J. H. Yang & Hansen, 2024). Apart from serving as transcription factor binding platforms, it is now well established that many active enhancers are transcribed by RNA polymerase II, which results in short, generally unstable non-coding transcripts termed enhancer RNAs (eRNAs) (Andersson et al., 2014; De Santa et al., 2010; Kim et al., 2010; Kristjánsdóttir et al., 2020; Pefanis et al., 2015; Schwalb et al., 2016). The biological relevance of enhancer-derived transcripts has long been a subject of debate. On the one hand, eRNA production has been proposed to reflect pervasive or stochastic transcription arising from an accessible chromatin environment and the recruitment of RNA polymerase II to active enhancers, rather than producing functionally relevant RNA molecules (Lewis et al., 2019; W. Li et al., 2016). On the other hand, evidence supporting functional roles for eRNAs has accumulated over the last years, demonstrating that at least a subset of these transcripts actively contributes to transcriptional regulation. Proposed mechanisms of eRNA functionality include facilitating RNA polymerase II pause release through direct interaction with the negative elongation factor (NELF) complex (Gorbovytska et al., 2022; Schaukowitch et al., 2014), stabilizing enhancer-promoter communication through interactions with transcriptional regulators such as BRD4, YY1, and CBP/p300 (Bose et al., 2017; Carullo et al., 2020; Lai et al., 2013; Rahnamoun et al., 2018; Sigova et al., 2015), and promoting the formation of phase-separated transcriptional condensates (Du et al., 2024; Henninger et al., 2021; Sabari et al., 2018). Recent findings further highlight the potential of non-coding RNAs to directly influence long-range enhancer–promoter interactions, suggesting that eRNA abundance may contribute to modulating the spatial organization of regulatory elements and, consequently, target gene transcription (Batut & Levine, 2026; Sagropoulou et al., 2026).

Together, these findings support the idea that eRNAs directly modulate enhancer activity and target gene expression. Despite these advances, several key mechanistic questions about eRNA function remain unsolved. Trancription at active enhancers is typically initiated bidirectionally, which results in the production of two distinct eRNAs (Andersson et al., 2014; Henriques et al., 2018; Kristjánsdóttir et al., 2020; Sartorelli & Lauberth, 2020). However, most approaches used to investigate enhancer function have treated enhancers as a single regulatory unit, without distinguishing between the potential functions of individual transcripts that arise from the same regulatory element. For example, CRISPR interference (CRISPRi) approaches target the enhancer DNA itself, repressing its activity either through recruitment of transcriptional repressor domains or, depending on the system, through steric hindrance by DNA-bound dCas9, which blocks transcription factor binding (Chan et al., 2025; Chong-Morrison et al., 2023). Similarly, CRISPR/Cas9-mediated genome editing disrupts enhancer function by removing the underlying regulatory DNA sequence, thereby affecting the entire regulatory element rather than selectively targeting its transcriptional products (Thompson et al., 2020; Torbey et al., 2018; Ye et al., 2021). Consequently, whether distinct transcripts that originate from the same enhancer possess equivalent, redundant or divergent biological functions, remains largely unexplored. In particular, the extent to which transcripts produced from opposite strands of a bidirectionally transcribed enhancer might possess distinct contributions to target gene regulation, remains poorly understood. Although previous studies have investigated the functional contributions of individual eRNAs using RNA interference-based approaches, including small interfering RNAs (siRNAs) (M. Yang et al., 2020) and short hairpin RNAs (shRNAs) (Lee et al., 2026; Refael et al., 2024; Schaukowitch et al., 2014), these investigations have primarily been conducted in cell culture systems. Consequently, whether individual eRNA transcripts exert distinct regulatory functions *in vivo*, particularly during embryonic development, is to date unknown.

To close this gap, we exploited a key advantage of the zebrafish embryo: microinjection at the one-cell stage allows manipulation from the very beginning of development (Kimmel et al., 1995; Lieschke & Currie, 2007). This makes it an ideal system for probing the functions of individual eRNAs *in vivo*. Moreover, zebrafish enhancers have been catalogued extensively - the DANIO-CODE atlas lists more than 140,000 candidate elements (Baranasic et al., 2022). Yet, for most of them, their developmental window of activity is still unknown. We therefore planned to map active enhancers across zebrafish embryogenesis in a time-resolved manner, using nascent transcription as one of the most reliable indicators of enhancer activity (Yao et al., 2022), in combination with the presence of H3K27ac, which marks active regulatory regions (Bonn et al., 2012; Creyghton et al., 2010; Heintzman et al., 2009; Rada-Iglesias et al., 2011). This catalogue then would allow us to select enhancers of genes with readily scorable loss-of-function phenotypes and to deplete their transcripts with the CRISPR-RfxCas13d system, which degrades RNA efficiently in zebrafish embryos (Hernandez-Huertas et al., 2022; Kushawah et al., 2020; Moreno-Sánchez et al., 2025).

As test cases, we selected two genes, *tbxta* and *neurog1*, that combine well-characterized enhancers with clear loss-of-function phenotypes and whose enhancers are transcribed unidirectionally and bidirectionally, respectively. *tbxta* encodes the transcription factor T-box transcription factor Ta, which is required for early mesoderm development (Bruce & Winklbauer, 2020) and has been depleted successfully in zebrafish with RfxCas13d (Kushawah et al., 2020), providing a benchmark for our approach. Of its four characterized cis-regulatory elements (Harvey et al., 2010; Ye et al., 2021), we focused on Hox elements 1 and 2, which are conserved across vertebrates and active during gastrulation and subsequently in the posterior tailbud (Ye et al., 2021). *neurog1* encodes a basic helix-loop-helix transcription factor that is essential for primary neurogenesis in the zebrafish neural plate (Blader et al., 2003). It is controlled by three characterized upstream enhancers: the lateral stripe element (LSE), the anterior neural plate element (ANPE) and LATE (Blader et al., 2003, 2004). All three lie within non-coding sequence blocks that are conserved between zebrafish and mammals and are annotated in the DANIO-CODE atlas (Baranasic et al., 2022). Additional regulatory elements that control *neurog1* expression have been characterized in mammals (Quiñones et al., 2010). Of these elements, we focused on the LSE because it is active across several developmental stages.

To address the role of eRNAs during zebrafish development, we identified active enhancers at three developmental timepoints by capped small RNA-seq (csRNA-seq), a technique that captures short, capped transcripts including unstable species such as eRNAs. Integrating these transcription initiation signals with the enhancer-associated histone mark H3K27ac allowed us to define approximately 94,300 active enhancers. Because csRNA-seq maps enhancer transcription start sites (TSSs) at single-nucleotide resolution, guide RNAs (gRNAs) can be designed to deplete the transcripts of an individual enhancer and, at bidirectional loci such as the LSE, of each strand separately. Pairing these precisely targeted gRNAs with RfxCas13d therefore allowed us to ask how individual enhancer-derived transcripts contribute to target gene regulation *in vivo*, without perturbing the underlying DNA element. At the *tbxta* locus, depletion of either Hox-element transcript significantly reduced *tbxta* expression without producing apparent developmental abnormalities. At the *neurog1* locus, perturbation of the two LSE transcripts affected *neurog1* expression differently and was accompanied by defects in the development of Rohon–Beard neurons. Single-molecule fluorescence in situ hybridization (smFISH) finally demonstrated that sustained *neurog1* transcription required the presence of eRNAs from both the sense and the antisense direction of the LSE. Together, our findings establish transcript-specific enhancer perturbation as a feasible approach *in vivo*, provide evidence that eRNAs contribute to the regulation of nascent target-gene transcription, and raise the question of how transcripts arising from opposite strands of a single enhancer can exert different effects on a shared target gene.

## MATERIAL AND METHODS

### Zebrafish husbandry and embryo collection

Wild-type zebrafish (*Danio rerio*) of the Tübingen/Bayreuther (Tu/BT) strain were maintained and bred under standard conditions and according to housing and husbandry recommendations (Aleström et al., 2020; Westerfield, 2000). Fish were kept at 28.5°C under a 14h light/10-h dark cycle. Embryos were obtained by natural mating of Tu/BT adults. Mating groups were selected randomly from the available adult fish, with four males and three females per breeding box. Embryos were raised at 28.5°C in E3 embryo medium and staged according to Kimmel et al. (1995).

### Embryo collection and RNA preparation for csRNA-seq

For csRNA-seq, embryos were collected at three developmental stages (75% epiboly, Prim-5 and Long pec), staged, incubated in RNAlater™ Stabilization Solution, snap-frozen and stored at −80°C until further processing. Four biological replicates were prepared per developmental stage. Each replicate consisted of 350–694 embryos at 75% epiboly, 200–260 embryos at Prim-5 and 201–250 embryos at Long pec. Total RNA was extracted using peqGOLD TriFast™ according to Green & Sambrook (2020). RNA concentration was determined using the Qubit RNA High Sensitivity Assay, and RNA integrity was assessed using the Agilent 5200 Fragment Analyzer System.

### csRNA-seq library preparation

csRNA-seq libraries were prepared based on the protocol described by Duttke et al. (2019), with modifications. Briefly, short RNAs (20–70 nt) were enriched by denaturing urea-polyacrylamide gel electrophoresis (UREA-PAGE), followed by gel extraction and crush-and-soak elution. To enrich for capped RNA species, recovered RNA was treated with Terminator 5′-phosphate-dependent exonuclease to remove uncapped RNA species bearing 5′-monophosphate ends. Residual terminal phosphates were subsequently removed by two rounds of Quick CIP treatment. Following phenol-chloroform extraction and ethanol precipitation, RNA was decapped using RNA 5′ pyrophosphohydrolase (RppH). Sequencing adapter ligation was performed using truncated T4 RNA ligase 2 for 3′ DNA adapter ligation and T4 RNA ligase 1 for 5′ RNA adapter ligation. The 5′ adapter contained a barcode and unique molecular identifier (UMI). Adapter-ligated RNA was reverse-transcribed using SuperScript IV reverse transcriptase and amplified by PCR using Phusion High-Fidelity DNA Polymerase for 12–15 cycles. Libraries were purified using AMPure XP beads, followed by size selection by PAGE to isolate fragments of approximately 153–202 bp and remove residual primers and adapter dimers. Final library quality and fragment-size distribution were assessed using the Agilent 5200 Fragment Analyzer System, and library concentration was determined using the Qubit dsDNA High Sensitivity Assay. A detailed description of the csRNA-seq library preparation is provided in the Supplementary Methods. Sequencing was performed on an Illumina NovaSeq platform, generating paired-end reads of 150 bp (2 × 150 bp), with a 5% PhiX control library spike-in. Only R1 reads were analyzed to determine the 5’ positions of fragments in this study.

### Processing and mapping of csRNA-seq data

Adapters were trimmed from R1 reads using trimmomatic in single-end mode (ILLUMINACLIP:2:30:10, SLIDINGWINDOW:5:20, MINLEN:29; (Beier et al., 2026; Bolger et al., 2014). UMI sequences were extracted by running umi_tools extract with the parameters: --extract-method=regex, --bc-pattern=”^(?P<umi_1>(.{3})((CGA))(.{3})((TAC))(.{3})).*” (Smith et al., 2017). rRNA reads were filtered using sortMeRNA (Kopylova et al., 2012) with standard parameters against a reference database of zebrafish rRNA sequences. Remaining reads were filtered for tRNA reads aligning against a reference tRNA database using bowtie (-q, -v 1, -k 1; Langmead et al., 2009). Both reference sequence sets were gathered from the UCSC table browser (Casper et al., 2026). Filtered reads were mapped to the zebrafish genome (GRCz11 without alternate loci and unplaced scaffolds, release 109; Yates et al., 2026) using STAR with parameters adjusted for short read alignment and preserving the 5’ position of reads (--outSAMtype BAM SortedByCoordinate, --outFilterMismatchNoverLmax 0.3, --outFilterScoreMinOverLread 0, --outFilterMatchNminOverLread 0, --outFilterMatchNmin 0, --alignEndsType Extend5pOfRead1 –alignIntronMax 1, Dobin et al., 2013). umicollapse was then used to collapse PCR duplicates introduced during library preparation (--two-pass, Liu, 2019).

### Calling transcription start sites from csRNA-seq data

Genome-mapped and UMI-collapsed reads were normalized for sequencing depth and 5’ end coverage was calculated using STAR (--runMode inputAlignmentsFromBAM, --outWigType bedGraph read1_5p, --outWigStrand Stranded, –outWigNorm RPM; (Dobin et al., 2013). Prior to normalization, a virtual spike-in of ten reads was added at position 1 of chromosome 1 of each library. After normalization, the signal at this position directly gives the normalized value that corresponds to ten reads. We determined cutoffs for active transcription by evaluation of housekeeping genes and established enhancers. To this end, we calculated a mean threshold of all 4 replicates per timepoint before combining them into one normalized track per strand and timepoint using bedtools unionbedg (Quinlan & Hall, 2010) and summing their coverage.

For calling of transcription start sites we adjusted the TSSCall algorithm (Henriques et al., 2018) to work with float numbers instead of integers, so that we were able to call from our RPM normalized signal using the determined threshold values (--set_read_threshold, --annotation_search_window 750, --annotation_join_distance 200, --utss_search_window 250, --utss_filter_size 750). The final thresholds applied to the combined, RPM-normalized tracks were 0.40649 (8 hpf), 0.49683 (24 hpf) and 0.37315 (48 hpf). As reference annotation for TSSCall, Ensembl release 109 for GRCz11 (Yates et al., 2026) was used after removing lncRNA transcripts, so that potential uncharacterized enhancer RNAs would not be absorbed into annotated TSSs. TSSs called within the 750 nt search window around an annotated TSS were classified as observed annotated TSSs (obsTSS), whereas TSSs outside of these windows were classified as unannotated TSSs (uTSS) and considered candidate enhancer start sites. The adjusted TSSCall script is available at https://github.com/kuhnlab-bayreuth/TSSCall_float. Identified transcription start sites were further characterized using the TSSclassify script that is provided along with the TSSCall utility (Henriques et al., 2018).

### Peak Calling of ChIP-seq and ATAC-seq data

Publicly available ChIP-Seq datasets for H3K4me3, H3K4me1 and H3K27ac in zebrafish embryos at 80% epiboly (used as the 8 hpf timepoint), 24 hpf and 48 hpf (GEO accessions GSM915190–GSM915192, GSM915194–GSM915196 and GSM915198–GSM915200, respectively; Bogdanović et al., 2012) were lifted over to GRCz11 using UCSC’s liftover tool (Hinrichs et al., 2006). Fragment sizes were estimated for each dataset using MACS2 predicted (Zhang et al., 2008) (H3K4me3: 191, 162 and 311 bp; H3K4me1: 198, 188 and 193 bp; H3K27ac: 299, 298 and 299 bp at 8, 24 and 48 hpf, respectively). Since H3K4me3 typically forms sharp peaks, H3K4me3 peaks were called using MACS2 callpeak (-f BED -g 1.4e9 --nomodel --extsize [dataset-specific fragment size] --call-summits). The broader H3K4me1 and H3K27ac domains were called using HOMER (Heinz et al., 2010): tag directories were generated with makeTagDirectory and peaks were called with findPeaks (-style histone -o auto) using the estimated fragment size as peak size (-size). HOMER peak files were converted to BED format using pos2bed.pl. ATAC-Seq peak calls for 8, 24 and 48 hpf embryos, each with two replicates, were obtained from DanioCode (DCD003086SQ/DCD003089SQ, DCD000394SQ/DCD000395SQ and DCD003079SQ/DCD003088SQ, respectively; (Bogdanović et al., 2016; Marlétaz et al., 2018) and converted from bigBed to BED using bigBedToBed (Kent et al., 2010). To obtain reproducible accessible regions, peaks of the two replicates were intersected using bedtools intersect (-wo -f 0.3 -F 0.3 -e; (Quinlan & Hall, 2010), requiring an overlap of at least 30% of either peak, and the overlapping peaks of both replicates were retained as the accessibility peak set of the respective timepoint.

To determine the chromatin context of TSSs, a 600 bp window (±300 bp) was centered on each obsTSS call (bedtools slop -b 300) or on the center of each enhancer locus (see below) and overlapped with the timepoint-matched H3K27ac, H3K4me1, H3K4me3 and ATAC-Seq peak sets using bedtools annotate (-counts; Quinlan & Hall, 2010). A TSS or locus was considered positive for a mark (or accessible) at a given timepoint if its window overlapped at least one peak of the respective dataset.

### Enhancer start site definition

To obtain a unified set of transcription start sites across development, all TSS calls (obsTSS and uTSS) from the three timepoints were pooled, labelled with their timepoint of origin and merged per strand using bedtools merge (-s -d 50; Quinlan & Hall, 2010), so that TSSs lying within 50 nt of each other on the same strand were collapsed into one TSS cluster while the IDs of all member TSSs were retained. No resulting cluster was wider than 100 nt. Each cluster was represented by its midpoint, and the normalized read counts of its member TSSs were retrieved from the TSSCall detail files by TSS ID and timepoint.

Divergent transcription was identified by pairing a minus-strand cluster with a plus-strand cluster located downstream of it (i.e. transcription oriented away from a shared center), with a maximal distance of 200 bp between cluster midpoints. Candidate pairs were identified using data.table::foverlaps (Pagès, 2017) and assigned one-to-one by a greedy procedure, in which the closest pairs were assigned first. This approach is equivalent to an optimal assignment for this dataset, as only about 2.7% of minus and plus clusters had more than one candidate partner at all, and the closest candidate was at least 52 bp closer than the runner-up (median 85 bp). Clusters without a divergent partner were kept as single-strand loci. Each enhancer locus therefore consisted of either a divergent pair of clusters (center = midpoint between both cluster midpoints) or a single cluster (center = cluster midpoint), so that the unit of analysis is the locus rather than the individual TSS.

Loci containing at least one obsTSS in any timepoint were removed, which also eliminates uTSSs paired with a promoter-proximal TSS (likely promoter-antisense transcription). For the remaining loci, the number of TSSs per strand and the summed normalized read counts (per strand and in total) were determined for each timepoint. A locus was considered transcribed at a timepoint if at least one member TSS was called and was considered bidirectional at that timepoint if TSSs were called on both strands, and unidirectional if TSSs were called on one strand only. Note that this timepoint-specific directionality can differ from the divergent-pair layout of a locus, which is based on the merged TSS clusters of all timepoints.

### Chromatin state and dynamics of enhancers

For each locus and timepoint, a state was assigned from the TSS call and the H3K27ac overlap of the 600 bp window: ON (TSS called and H3K27ac), TxOnly (TSS called, no H3K27ac), MarkOnly (H3K27ac, no TSS called) or off (neither). Loci that were ON in at least one timepoint were defined as the unified set of minimal enhancers. H3K4me1, H3K4me3 and ATAC-Seq overlaps were recorded for characterization but not used for the definition (Supplementary Table S1).

Enhancer dynamics were classified from the binary ON/off pattern across 8, 24 and 48 hpf into seven classes: early-only (1-0-0), mid-only (0-1-0), late-only (0-0-1), early-mid (1-1-0), mid-late (0-1-1), biphasic (1-0-1) and constitutive (1-1-1). Changes in transcription between consecutive timepoints were quantified as log2 fold changes of the summed normalized reads of both strands (pseudocount 0.1). Transitions between states and dynamics classes were visualized as alluvial plots using ggalluvial (Brunson & Read, 2026) in R.

For the genomic distribution of enhancers, the center of each minimal enhancer was intersected with the Ensembl 109 annotation (lncRNA-filtered; bedtools intersect -wao) and assigned to exon, intron, 5′ UTR, 3′ UTR or extragenic. As UTRs are annotated as part of the terminal exon, UTR overlaps were subtracted from the exon counts. Unique locus–feature combinations were counted and displayed as donut charts. To compare chromatin features of enhancers and gene promoters, we calculated for each timepoint the percentage of active enhancers (all, bidirectional and unidirectional) and of obsTSSs called at that timepoint that overlapped each mark or ATAC peak, and displayed them as heatmaps (ggplot2; (Wickham et al., 2016).

### Strand bias analysis of bidirectional enhancer loci

Strand bias was analyzed for all minimal enhancer loci with TSSs called on both strands at a given timepoint (bidirectional loci, as defined above), irrespective of their H3K27ac state at that timepoint. Loci that were bidirectional in at least one timepoint were termed ever-bidirectional (n = 4600). For each bidirectional locus and timepoint, strand bias was calculated as:

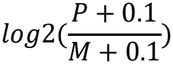

Where P and M are the summed RPM values of all member TSSs on the plus and minus strand, respectively, and 0.1 is used as a pseudocount on the RPM scale. Loci with an absolute strand bias above 1 (more than 2-fold difference between the strands) were assigned a dominant strand accordingly. All other loci were considered balanced. The distribution of strand bias was visualized per timepoint as density ridgelines, and the fraction of loci with more than 2-fold bias was calculated among all bidirectional loci of the respective timepoint.

To assess the stability of strand preference, we compared dominant-strand calls between timepoints for loci that were bidirectional in at least two timepoints (n = 1263). Among these, loci with a dominant strand in at least two timepoints (n = 565) were scored as switching if they were plus-dominant at one and minus-dominant at another timepoint. For pairwise comparisons (8 hpf vs 24 hpf, 24 hpf vs 48 hpf, and 8 hpf vs 48 hpf), only loci with a dominant strand at both timepoints of the pair were included, and the fraction of loci with opposite dominant strands was determined. To test whether this fraction differed from what is expected if strand bias were independent between timepoints, the dominant-strand calls of the second timepoint were randomly permuted among the loci of the comparison 10,000 times, which preserves the overall proportions of plus- and minus-dominant loci. The empirical p-value was calculated as (n(permutations with switching fraction less than or equal to the observed fraction)+1)/(10,000+1), and the permutation mean of approximately 50% was taken as the expectation for independent strand bias. In addition, Spearman’s rank correlation coefficient between the strand biases of two timepoints was calculated for all loci that were bidirectional at both timepoints and visualized as hexagonal binning plots (ggplot2; (Wickham et al., 2016). All analyses were performed in R.

### Annotation of TSSs to genes and gene expression dynamics

obsTSSs were assigned to genes using TSSclassify. As an obsTSS can be associated with several gene IDs (e.g. closely spaced annotated TSSs), ambiguous assignments were resolved by retrieving the TSS of each candidate transcript from the annotation (5′-most coordinate of the exon span of the transcript) and selecting the gene with the TSS nearest to the position of the observed TSS. Candidates at identical distance were retained as co-primary genes. Of 15,456 obsTSS entries with more than one gene ID across all timepoints, 15,385 were resolved to a single gene and 71 (0.5%) remained tied. A gene was considered active at a timepoint if at least one obsTSS was assigned to it, and its reads were summed over all assigned obsTSSs. Genes that were active in at least one timepoint (n = 20,061) were classified into the same seven dynamics classes as the enhancers and visualized as an alluvial plot.

### Gene Ontology enrichment analysis

Enrichment of Gene Ontology (GO) terms of the category biological process was tested using topGO (Alexa et al., 2026) with the weight01 algorithm and Fisher’s exact test. The gene-to-GO mapping was obtained from ENSEMBL (release 109; Yates et al., 2026). As gene universe we used all annotated genes with at least one GO term that were contained in the reference annotation used for TSS calling. Gene sets of interest were the genes active at each timepoint and the genes of each dynamics class. Gene sets with fewer than 20 genes were not analyzed. To avoid small terms rising to the top by chance, GO terms with fewer than 10 annotated genes, fewer than 1 expected gene or fewer than 3 significant genes were excluded. Of the remaining terms, the 50 most significant terms with p ≤ 0.05 were plotted, showing the percentage of annotated genes found in the set, the number of significant genes and the significance of enrichment. The p-values reported are weight01 Fisher p-values without further correction for multiple testing, since this procedure already accounts for the dependencies between GO terms; Benjamini–Hochberg-adjusted values across all tested terms are provided in Supplementary Table 2.

### RfxCas13d protein expression and purification

*E. coli* codon optimized RfxCas13d plasmid (gift from Andreas Möglich Lab from University of Bayreuth) was subcloned into a pET28M expression vector containing a C-terminal His tag. Two SV40 nuclear localization sequences (NLSs) are incorporated at the N- and C-termini of RfxCas13d to facilitate nuclear localization. The resulting construct was transformed into *Escherichia coli* Rosetta cells (DE3), and protein expression was induced with 0.5 mM IPTG. The recombinant protein was purified by Ni-NTA affinity chromatography followed by cation-exchange chromatography using a RESOURCE™ S column (Cytiva). Purified protein was collected, snap-frozen in liquid nitrogen and stored as single-use aliquots at −80°C until use. Detailed information on expression conditions and purification procedure is provided in the Supplementary Methods.

### RfxCas13d mRNA synthesis

The pT3TS-RfxCas13d-2C-NLS (SV40NLS/NP-NLS) plasmid was a gift from Miguel Angel Moreno-Mateos (Addgene plasmid #239816; RRID; Moreno-Sánchez et al., 2025). Plasmid DNA was linearized by restriction digestion with XbaI, and successful linearization was verified by agarose gel electrophoresis. The linearized DNA was purified using the QIAquick PCR Purification Kit (QIAGEN) and used as a template for *in vitro* transcription with the mMESSAGE mMACHINE T3 Transcription Kit (Thermo Fisher Scientific, Ambion, AM1348), according to the manufacturer’s instructions. Following transcription, residual DNA template was removed by DNase treatment. The synthesized mRNA was purified using the Monarch Spin RNA Cleanup Kit (New England Biolabs), and its integrity was assessed by agarose gel electrophoresis.

### gRNA design and preparation

Guide RNAs (gRNAs) targeting the transcripts of interest were designed using the Cas13design tool (https://cas13design.nygenome.org/). To account for variability in *in vivo* targeting efficiency, three gRNAs were designed per target (Hernandez-Huertas et al., 2022; Kushawah et al., 2020; Wessels et al., 2020). For enhancer-derived RNAs, gRNAs were positioned within a 250-bp window downstream of the transcription start sites identified by csRNA-seq (Figure 3, 4), whereas gRNAs targeting *neurog1* were placed within the coding sequence (CDS). For *tbxta* knockdown, three previously validated gRNAs were adopted from Kushawah et al., 2020, targeting sequences distributed across the second and sixth exons. All gRNAs were designed with a 23-nt spacer and a disruption of the first base pair of the gRNA-proximal stem-loop, a modification previously shown to enhance RfxCas13d-mediated RNA targeting (Hernandez-Huertas et al., 2022; Wessels et al., 2020). Chemically modified synthetic gRNAs were ordered from Synthego. Modifications consisted of 2′-O-methyl analogs at the first and last three nucleotides and phosphorothioate linkages between the first three and last two nucleotides at the 5′ and 3′ ends, respectively. In preliminary experiments using in vitro-transcribed (IVT) gRNAs we observed developmental defects in the absence of RfxCas13d. As this toxicity has been attributed specifically to the in vitro transcription reaction rather than to the gRNA sequence itself (Moreno-Sánchez et al., 2025), all experiments reported here were performed with chemically synthesized gRNAs.

Prior to use, gRNAs were folded by denaturation at 95°C for 2 min, followed by incubation on ice for 2 min. Folding buffer was then added to a final concentration of 1× (10× stock: 1 M HEPES-KOH, pH 8.0, 1 M NaCl and 100 mM MgCl₂), and the RNA was incubated at 37°C for 20 min to allow proper folding. Folded gRNAs were stored individually in single-use aliquots at −80°C until use. gRNA sequences are provided in Supplementary table S3F.

### RfxCas13d-RNA complex assembly and embryo microinjection

For *tbxta*-associated knockdowns, NLS-RfxCas13d-NLS protein and the respective folded gRNAs were assembled in a single reaction prior to injection. For *neurog1*-associated knockdowns, approximately 900 pg of 2C-NLS mRNA (SV40NLS/NP-NLS) was used instead of purified NLS-RfxCas13d-NLS protein. In both approaches, the RfxCas13d component was mixed with the respective gRNAs prior to injection. The total amount of gRNA was kept constant at approximately 1000 pg per embryo. For individual target knockdowns, three different gRNAs were used, whereas four gRNAs were combined for simultaneous knockdown of both directional LSE transcripts, with two gRNAs targeting each transcriptional direction. For protein-based knockdowns, embryos received approximately 5 ng of NLS-RfxCas13d-NLS protein per embryo. All embryos were injected in two rounds of 1 nL each, resulting in a total injection volume of 2 nL per embryo. Control embryos were injected with approximately 1000 pg of the respective gRNAs in the absence of RfxCas13d. This control is identical in composition across all experiments irrespective of the RfxCas13d format used, so that control and knockdown groups differ only in the presence of the enzyme. All injections were performed at the one-cell stage.

### RNA isolation and RT-qPCR

Embryos were collected at different developmental stages depending on the experiment, with pools of 15–30 embryos used for each biological replicate. Total RNA was isolated using the peqGOLD TriFast™ (VWR) according to Green & Sambrook (2020). RNA samples were subsequently treated with DNase I in a separate reaction, followed by purification using the Monarch® Spin RNA Cleanup Kit. RNA concentration was determined using the Qubit fluorometric assay. cDNA was synthesized from 1, 1.5 or 2 µg of total RNA using SuperScript IV Reverse Transcriptase (Thermo Fisher Scientific). Quantitative RT-PCR (RT-qPCR) was performed using PowerUp™ SYBR™ Green Master Mix (Thermo Fisher Scientific, A25742) on a CFX Connect™ Real-Time PCR Detection System (Bio-Rad). Melting curve analysis was performed to assess amplification specificity. Three technical replicates were analyzed for each biological replicate, with two to five independent biological replicates included per experiment. Expression levels of target genes were normalized to the housekeeping gene *rpl13a* and to the mean of the corresponding control group. Relative expression levels were calculated using the Pfaffl method (Pfaffl, 2001), incorporating experimentally determined primer efficiencies. Primer sequences for all target and housekeeping genes are provided in Supplementary Table S3G.

### Statistics on qPCR data

All statistical analyses were performed in R (version 4.6.0) using the packages dplyr, tidyr, readxl, ggplot2 and ggpubr. For each target gene, knockdown (KD) samples were compared with the corresponding control samples. The statistical test was selected automatically for each Control/KD comparison based on the distribution of the data. Normality was assessed separately for each group using the Shapiro–Wilk test (α = 0.05) on both the untransformed and natural log-transformed expression ratios. If both groups were consistent with a normal distribution on the untransformed scale, a two-sided Welch’s t-test was applied to the untransformed ratios. If normality was rejected for at least one group on the untransformed scale but not on the log-transformed scale, a two-sided Welch’s t-test was applied to the log-transformed ratios. If neither scale met the normality criterion, or if a group contained fewer than three values, a two-sided Wilcoxon rank-sum test (Mann–Whitney U test) was used. Comparisons with fewer than two values in a group were not tested. Welch’s t-test was chosen because it does not assume equal variances between groups. Significance was defined as p < 0.05 (* p < 0.05, ** p < 0.01, *** p < 0.001, **** p < 0.0001; ns, not significant). Fold changes were calculated as the ratio of the KD mean to the control mean, using both arithmetic and geometric means. The 95% confidence interval of the geometric fold change was obtained by back-transforming the confidence interval of the Welch’s t-test on log-transformed ratios. Knockdown efficiency was expressed as (1 − geometric fold change) × 100%. Test statistics, degrees of freedom, exact p-values, fold changes and confidence intervals for all comparisons are given in Supplementary Table S4A.

### Synthesis of DIG-labeled RNA probes

For *isl1*, a plasmid containing the gene sequence was linearized by restriction digestion with XbaI and purified by ethanol precipitation. For *tbx16*, the probe template was generated by PCR using the corresponding linearized plasmid and primers containing a T7 promoter sequence. DIG-labeled antisense RNA probes were subsequently synthesized by *in vitro* transcription using T3 or T7 RNA polymerase and a DIG RNA labeling mix, following the manufacturer’s instructions. Following transcription, residual DNA templates were removed by DNase I treatment. RNA probes were subsequently purified by lithium chloride/ethanol precipitation, resuspended in nuclease-free water and quantified spectrophotometrically. Probe integrity was assessed by agarose gel electrophoresis before use in whole-mount in situ hybridization (ISH).

### Whole-mount in situ hybridization (ISH)

Embryos were staged according to Kimmel et al. (1995), fixed overnight in 4% paraformaldehyde and washed three times with 1× PBS (phosphate-buffered saline). Embryos were manually dechorionated and dehydrated overnight in methanol at −20°C. Subsequently, embryos were rehydrated stepwise in methanol/PBS and transferred to 100% PBT (1× PBS, 0.1% Tween-20). Embryos were postfixed in 4% paraformaldehyde in 1× PBS for 20 min and washed three times in PBT for 5–10 min each.

Embryos were subsequently washed once with 50% hybridization buffer in PBS and once with 100% hybridization buffer, both without RNA. Prehybridization was performed for 4 h at 70°C in hybridization buffer containing 50% formamide, 5× saline-sodium citrate (SSC) buffer, 50 μg/mL heparin, 50 μg/mL tRNA, 0.1% Tween-20 and 9 mM citric acid. Hybridization was performed overnight at 70°C in the same buffer containing either 10 ng/μL *isl1* probe or 1 ng/μL *tbx16* probe. Following hybridization, embryos were washed twice for 15 min at 70°C in hybridization buffer without RNA. Further washes were performed at room temperature, consisting of one 10 min wash in 50% hybridization buffer and 50% PBS, followed by two 15 min washes in PBS. For antibody incubation, embryos were blocked for 30 min in 0.5% blocking reagent (Roche) and incubated at room temperature with preabsorbed alkaline phosphatase-conjugated anti-digoxigenin antibody (Roche), diluted 1:2000 for *isl1* detection and 1:10,000 for *tbx16* detection in PBT containing 0.5% blocking reagent. Embryos were subsequently washed at least four times for 20 min each in PBT at room temperature. Colorimetric detection was performed in alkaline phosphatase reaction buffer containing 0.1 M Tris-HCl (pH 9.5), 50 mM MgCl₂, 0.1 M NaCl and 0.1% Tween-20. The reaction was stopped by washing embryos once in 1× PBS when the desired color intensity was reached.

### Whole mount ISH imaging and phenotypic assessment

Prior to mounting, embryos were manually deyolked and embedded in 70% glycerol. Embryos were manually oriented under a bridged coverslip for imaging. For *tbx16* whole mount ISH experiments, embryo tails were removed prior to mounting to allow placement of the coverslip. Whole mount ISH-stained embryos were imaged using a Zeiss Axio Imager.M2 microscope equipped with 5× (NA 0.16), 10× (Plan-NEOFLUAR, NA 0.3; 420340-9901) and 20× (Plan-APOCHROMAT, NA 0.8; 420650-9901) objectives. For flat-mounted embryos, 20 optical z-slices were acquired, with the upper and lower imaging limits adjusted according to the individual signal intensity and imaging range. Maximum-intensity projections were generated using Fiji/ImageJ and used for phenotypic assessment.

### smFISH probes

A set of 40 individually TAMRA-labelled oligonucleotide probes (20 nt each) targeting *neurog1* was used for smFISH. The probes were designed by Oka & Sato (2015) and ordered from Biosearch Technologies. Probe sequences are provided in Supplementary Table S3H.

### Embryo preparation and cryosectioning

Embryo preparation and cryosectioning were performed according to a detailed protocol provided by the Vastenhouw laboratory, based on Stapel et al. (2015) with modifications.

Embryos were fixed in 4% formaldehyde in PBT (1× PBS containing 0.1% Tween-20) for 2 h at room temperature, washed twice for 5 min in PBT and manually dechorionated in PBT. Embryos were subsequently incubated in 30% sucrose in PBS for 1 h at room temperature. The sucrose solution was replaced with fresh 30% sucrose, and embryos were incubated at 4°C until they sank (approximately 20 min). The solution was replaced once more with fresh 30% sucrose, followed by overnight incubation at 4°C.

The following day, embryos were embedded in OCT, oriented in the embedding blocks and rapidly frozen in liquid nitrogen, avoiding direct contact between the OCT and liquid nitrogen. Blocks were wrapped in aluminium foil and stored at −80°C until sectioning. Before sectioning, the cryostat was equilibrated to −17°C for approximately 30 min. Cryosections (15 µm) were collected on selected #1.5 coverslips (22 × 22 mm). Coverslips were cleaned by sonication once in 1:50 Mucasol and twice in 100% ethanol, then coated with poly-L-lysine diluted 1:10 in water. Coverslips carrying the sections were stored in sealed six-well plates at −80°C until further processing.

### smFISH

The smFISH protocol was kindly provided by the Vastenhouw laboratory based on Stapel et al. (2015). Coverslips bearing cryosections were post-fixed in 4% formaldehyde in PBS for 10 min and rinsed twice with PBS. Samples were permeabilized by dehydration in ice-cold 70% ethanol for 4 h at 4°C. Following dehydration, coverslips were rinsed with wash buffer (10% formamide, 2× SSC), and 2 mL of fresh wash buffer was added to equilibrate the samples for 5 min at room temperature. For hybridization, probes were used at a final concentration of 100 nM in hybridization buffer containing 10% (w/v) dextran sulfate (Sigma, D8906), 10% formamide (v/v), 1 mg/mL *E. coli* tRNA (Roche), 0.02% BSA, 2 mM vanadyl-ribonucleoside complex (NEB, S1402S), and 2× SSC. Before hybridization, excess wash buffer was carefully removed from the coverslips using filter paper. Coverslips were then placed section-side down onto 150 µL droplets of probe-containing hybridization buffer on Parafilm in a six-well plate. Hybridization was performed for 14–16 h at 30°C. The following day, approximately 100 µL of wash buffer was added to the edge of each coverslip to facilitate removal from the Parafilm. Sections were rinsed with wash buffer and incubated in 2 mL of fresh wash buffer for 30 min at 30°C. For nuclear and cell-boundary staining, sections were subsequently incubated for 30 min at 30°C in 2 mL of wash buffer containing DAPI (1.14 µM) and phalloidin (620 µM). Finally, sections were rinsed with GLOX buffer (10 mM Tris-HCl, pH 7.5, 0.4% glucose, and 2× SSC) and mounted in ProLong Gold mounting medium.

### smFISH imaging and image analysis

Images were acquired using a Nikon Eclipse Ti2 microscope equipped with a CSU-W1 spinning-disk confocal system, a Plan Apo λ 60× oil-immersion objective (NA 1.42), and a Prime BSI Express camera. Image acquisition was controlled using NIS-Elements AR software (version 6.10.01; Laboratory Imaging). Confocal excitation was performed using 405, 488, and 561 nm laser lines. The image-plane pixel size was 0.112 × 0.112 µm. For transcript detection, z-stacks of 22 optical slices were acquired at a fixed z-spacing of 0.3 µm (total depth 6.6 µm) from the 15-µm cryosections. The number of optical slices was determined empirically by examining individual nuclei across multiple images and assessing the number of consecutive slices required to encompass an entire nucleus. The resulting stack size was kept constant across all images. The complete cryosection of each embryo was imaged, and all segmented cells of the section were included in the analysis; no anatomical region of interest was selected. Transcript detection and spot assignment were performed using the Big-FISH Python package (version 0.6.2) as part of the FISH-quant v2 analysis workflow (Imbert et al., 2022). Cell and nuclear segmentation was performed using Cellpose (version 3.1.1.3;Stringer et al., 2021). Transcript detection was performed using the acquired z-stacks, whereas cell and nuclear segmentation was performed in 2D using the central z-slice of each stack. Cell segmentation used the pretrained Cyto3 model for all sections. Nuclear segmentation was performed with the pretrained Cyto3/nuclei model. All segmentation masks were visually inspected, and sections in which nuclear segmentation produced false-positive nuclei were re-segmented with a custom model trained from Cyto3 on manually annotated nuclear images. Following transcript detection and segmentation, the z coordinate of each detected RNA spot was discarded, and the resulting 2D (x, y) spot coordinates were projected onto the cell and nuclear label masks of the central z-slice. Each spot was assigned to the cell whose mask contained its projected position and classified as nuclear if it also fell within the nuclear mask, or as cytoplasmic otherwise; spots outside any segmented cell were excluded. An overview of the image-processing and quantification workflow is provided in Supplementary Figure S5.

### smFISH quantification and statistical analysis

#### Quantification and data structure

For each segmented cell, the numbers of nuclear, cytoplasmic and total RNA spots were determined, together with the corresponding nuclear and cell areas. Areas were converted from pixels to µm² using the image-plane pixel size of 0.112 µm. Cytoplasmic area was calculated as the difference between cell area and nuclear area. Each image file represented one section from an individual embryo. Sections were treated as nested within embryos, with the embryo serving as the unit of biological replication.

Three knockdown experiments were included in the analysis: *neurog1*, LSE (±) and LSE (−), each compared with its corresponding control group. A fourth experiment (LSE (+)) was excluded because fewer than three embryos per condition remained after quality filtering, preventing reliable estimation of between-embryo variation in the mixed-effects models. This exclusion was based on sample size and performed before evaluating the knockdown effect.

#### Cell filtering

Nuclei with an area below 17.1 µm² (1,364 pixels²) were excluded to remove nuclei that were likely only partially represented in the optical section. The same absolute cutoff was applied across all experiments and conditions. Cells with a cell area equal to or smaller than their nuclear area were also excluded as potential segmentation errors. All remaining segmented cells were included, including cells without detected transcripts.

To exclude cells with unusually high transcript counts, an experiment-specific upper threshold for total RNA spots per cell was determined using expressing control cells and applied to both control and knockdown cells. Sections containing fewer than seven cells after filtering were excluded. The detailed derivation and validation of the nuclear-area cutoff and upper RNA threshold are described in the Supplementary Methods.

#### Primary analysis: nuclear transcript density

The effect of each knockdown on nuclear transcript density was evaluated separately for each experiment, using all cells that passed the filtering steps described above, with a negative-binomial generalized linear mixed-effects model (GLMM; nbinom2 parameterization, glmmTMB). Nuclear transcript counts per cell were modelled as a function of experimental condition, with the logarithm of nuclear area included as an offset. Embryo and section nested within embryo were included as random intercepts to account for the hierarchical data structure. The knockdown-to-control rate ratio was calculated as exp(β₁), where β₁ is the coefficient of the condition term, and reported with its 95% Wald confidence interval and z-test p-value. Model-based transcript densities (transcripts per µm²) for a typical embryo were estimated using emmeans with random effects set to zero. Cytoplasmic transcript density was analyzed using the same modelling approach, with cytoplasmic transcript counts as the response variable and the logarithm of cytoplasmic area (cell area minus nuclear area) as the offset. Each knockdown was compared with its corresponding control group. No correction for multiple testing across experiments was applied because each experiment addressed a separate target (details in Supplementary Methods).

#### Secondary analysis: positive-cell fraction and transcript abundance

To distinguish whether changes in nuclear transcript density resulted from a change in the fraction of transcript-positive cells, from a change in transcript density within positive cells, or both, a pre-specified two-part analysis was performed on the same filtered cell population (Fig. 4E; Supplementary Fig. S6E). The fraction of cells with at least one nuclear transcript (Fig. 4E), or at least one transcript anywhere in the cell (Supplementary Fig. S6E), was analyzed using binomial GLMMs (logit link), and nuclear transcript density in positive nuclei using a zero-truncated negative-binomial GLMM with the logarithm of nuclear area as an offset (Supplementary Fig. S6E). All models included random intercepts for embryo and section nested within embryo. Results are given as knockdown-to-control odds ratios and rate ratios with 95% Wald confidence intervals; model-estimated fractions for a typical embryo were also calculated and are shown as model estimates in Fig. 4F. Size-adjusted models (log nuclear or cell area as covariate) served as a sensitivity analysis (Supplementary Table S5B). Model fit was verified with simulation-based residual diagnostics (DHARMa; details in Supplementary Methods, results in Supplementary Table S5F).

### Statistical software and model assessment

All analyses were performed in R (R Core Team, 2026) using the packages glmmTMB (Brooks et al., 2017), emmeans (Lenth et al., 2026), DHARMa (Hartig et al., 2026), dplyr, tidyr, ggplot2 *and* patchwork. Model convergence and random-effect variance estimates were assessed for all models. Model fit was evaluated using simulation-based quantile residual diagnostics implemented in DHARMa. Further details on model diagnostics, sensitivity analyses and software versions are provided in the Supplementary Methods.

## RESULTS

### Capped small RNA-seq identifies transcription start sites throughout zebrafish development

To determine the precise location of enhancer RNAs throughout zebrafish development, we used capped small RNA (csRNA)-sequencing (Duttke et al. (2019), Methods, Fig. 1A). csRNA-seq detects start sites of stable and unstable transcripts at single-nucleotide resolution, while being highly sensitive and capturing transcription dynamics. Although the original study demonstrated its applicability to various eukaryotic cell types, tissues and organisms, its implementation in zebrafish embryos required significant adjustments to the input material (Methods). Four biological replicates were prepared per developmental stage, comprising 350–694 embryos at 75% epiboly (8 hours post-fertilization (hpf)), 200–260 embryos at Prim-5 (24 hpf), and 201–250 embryos at the Long pec stage (48 hpf). We sequenced all prepared libraries with an average of ∼63 million reads per sample.

**Figure 1.**
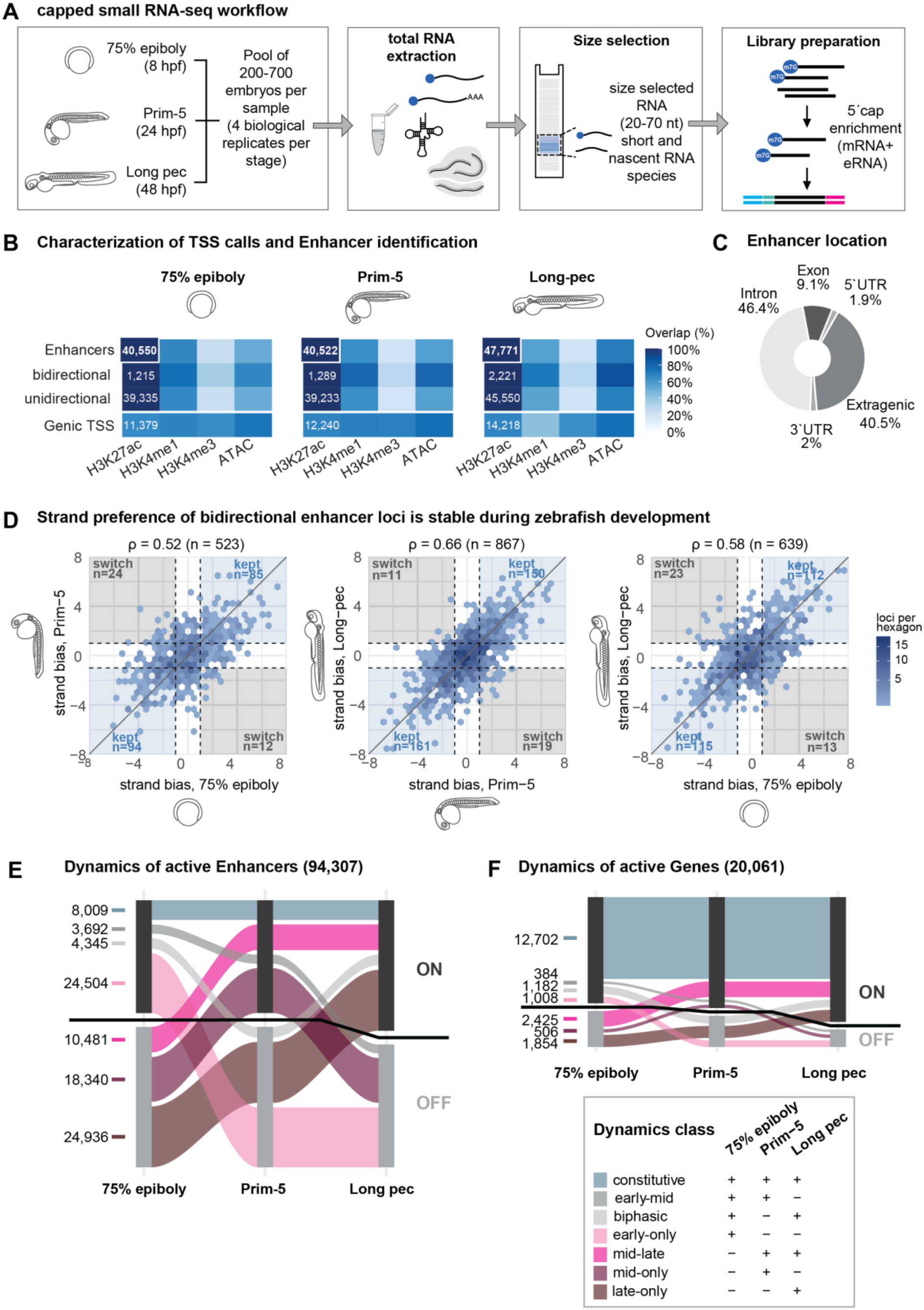
Characterization of transcription start sites throughout zebrafish development using csRNA-seq. **(A)** Workflow of capped small RNA sequencing (csRNA-seq). Total RNA was extracted from pools of 200–700 staged zebrafish embryos per sample, collected at 75% epiboly (8 hpf), Prim-5 (24 hpf) and Long pec (48 hpf), with four biological replicates per stage. After size selection of short and nascent RNA species (20–70 nt), 5′-cap enrichment was performed during library preparation to select for capped, nascent RNA species, including 5′ ends of mRNAs and enhancer RNAs (eRNAs). See Methods for details. **(B)** Overlap of enhancers and gene TSSs with ChIP-seq and ATAC-seq signal at 75% epiboly (8 hpf), Prim-5 (24 hpf), and Long Pec (48 hpf). Enhancers are defined as unannotated transcription start sites that overlap with H3K27ac ChIP signal (n = 40,550, 40,522, and 47,771 loci, respectively) and are further classified into monodirectional (n = 39,335, 39,233, and 45,550) and bidirectional Enhancers (n = 1,215, 1,289, and 2,221). Gene TSS represents all annotated transcription start sites, for which a TSS was called at the respective timepoint (n = 11,379, 12,240, and 14,218). Color indicates the percentage of loci overlapping a peak of the respective dataset. **(C)** Distribution of enhancer TSSs throughout the genome. Most enhancer TSSs originate from annotated introns (46.4%) or extragenic space (40.5%); exons (9.1%), 5’UTRs (1.9%), and 3’UTRs (2.0%) make up the remainder. **(D)** Strand preference of bidirectional enhancer loci is stable during development. Hexagonal binning scatter plots of the strand bias (log2 of plus- versus minus-strand signal) of bidirectional loci at pairs of timepoints (75% epiboly versus Prim-5, Prim-5 versus Long Pec, and 75% epiboly versus Long Pec). Dashed lines indicate a 2-fold bias. Loci beyond these thresholds at both timepoints have a dominant strand that was either kept (blue) or switched (grey), with the number of loci given in each quadrant. The solid diagonal marks identical bias at both timepoints- Spearman’s ρ and the number of loci that were bidirectional at both timepoints (n) are given above each plot. Color indicates the number of loci per hexagon. **(E)** Activity dynamics of enhancer TSSs across development. Alluvial plot of all enhancer TSSs detected at one or more timepoints (n = 94,307). At each stage (75% epiboly, Prim-5, Long pec), loci are split into active (ON, TSS called at that stage) and inactive (OFF); band width is proportional to the number of loci. Bands are coloured by dynamics class, defined by the combination of activity across the three stages (see key in F; + active, – inactive); numbers on the left give the number of loci per class. **(F)** Activity dynamics of gene TSSs across development. Alluvial plot as in **(E)** for annotated gene TSSs active at one or more timepoints (n = 20,061). In contrast to enhancers, gene TSSs are dominated by constitutive activity (12,762 TSSs, 64%) and show fewer stage-specific changes. The key defines the seven dynamics classes for **(E)** and **(F)**: constitutive (+ + +), early-mid (+ + –), biphasic (+ – +), early-only (+ – –), mid-late (– + +), mid-only (– + –) and late-only (– – +).

Next, we used an adapted version of TSScall (Henriques et al., 2018; see Methods) to call transcription start sites at each timepoint with single-nucleotide precision, as well as determine the transcription rate of these start sites by evaluating signal strength. In total, we identified 17,456, 18,280, and 21,205 annotated, genic transcription start sites (genic TSS), and 337,946, 272,320, and 337,791 novel transcription start sites at 8 hpf, 24 hpf, and 48 hpf, respectively (Supplementary Table S1). Starting from this dataset, we constructed a unified set of novel TSSs expressed at any point in our developmental time course (Supplementary Table S1; see Methods). To identify enhancer TSSs within this set, we overlaid them with publicly available ATAC-seq (Bogdanović et al., 2016; Marlétaz et al., 2018) and ChIP-seq data sets of histone marks, namely H3K27ac, H3K4me1, and H3K4me3, all of which have classically been used to identify enhancers genome-wide (Bogdanović et al., 2012; see Methods). We defined enhancers by three minimal criteria: transcriptional activity, absence of overlap with a genic TSS (see Methods), and overlap with a ChIP–seq peak for the histone mark H3K27ac. H3K27ac distinguishes active from poised enhancers (Creyghton et al., 2010; Rada-Iglesias et al., 2011) and marks enhancers in zebrafish embryos (Bogdanović et al., 2012). We deliberately did not require H3K4me1 signal, as genes associated with H3K27ac-enriched enhancer regions were shown to be similarly expressed, irrespective of H3K4me1 status (Creyghton et al., 2010), or exclude H3K4me3 signal, as H3K4me3 has also been reported at active enhancers (Pekowska et al., 2011).

Previous approaches required bidirectionality as a defining feature of enhancers (Andersson et al., 2014; Mikhaylichenko et al., 2018). However, recent studies showed that functional enhancer RNAs (eRNAs) originate not only from bidirectional loci (De Santa et al., 2010; Gil & Ulitsky, 2018; Lai et al., 2015), but also from unidirectional ones (Austenaa et al., 2015; Henriques et al., 2018; Sartorelli & Lauberth, 2020). For this purpose, we did not use bidirectionality as a criterion for enhancer definition, although our data can distinguish these cases. Overall, our criteria were met by 40,550, 40,522, and 47,771 enhancer TSSs at 8 hpf, 24 hpf, and 48 hpf, respectively. These stemmed from 94,307 individual enhancer loci (Fig. 1B). In support of our choice of enhancer definition and consistent with known enhancer chromatin signatures, enhancer TSSs across all three developmental stages overlapped well with H3K4me1 ChIP–seq and ATAC-seq/DNase I accessibility signal (Fig. 1B) (Creyghton et al., 2010; Duttke et al., 2019; Heintzman et al., 2007; Young et al., 2017). In contrast, genic TSSs displayed a strong overlap with the promoter mark H3K4me3 (Heintzman et al., 2007) (Fig. 1B).

The genomic distribution of enhancer-associated transcription revealed a substantial contribution of intragenic regions, with 46.4% of identified elements located within introns and a further 9.1% overlapping exons (Fig. 1C). In comparison, previous H3K27ac-based enhancer annotations in zebrafish reported a predominantly intergenic distribution, with approximately 66–67% of typical enhancers and super-enhancers located in intergenic regions (Pérez-Rico et al., 2017). This difference may reflect the distinct experimental approaches and criteria used to identify regulatory elements. Nevertheless, the substantial representation of intronic regions in our dataset is consistent with observations in human tissue-specific enhancer annotations, where intronic enhancer-like signatures are particularly prevalent (Borsari et al., 2021). Notably, 9.1% of enhancer TSSs mapped to exonic regions, suggesting that enhancer-associated transcription is not restricted to intronic and intergenic regions. This observation is consistent with recent findings demonstrating that protein-coding exons can also exhibit enhancer activity across different species (Mouren et al., 2026).

Although we did not require bidirectionality to define enhancers, our data allowed us to examine how transcription is distributed between the two strands of enhancer loci. At individual timepoints, 3.0%, 3.2%, and 4.6% of active enhancers were transcribed from both strands (1,215, 1,289, and 2,221 loci at 8, 24, and 48 hpf, respectively; Fig. 1B), and 4,600 of the 94,307 loci show bidirectional eRNA expression at one or more timepoints. To test whether bidirectional transcription is symmetric or favors one strand, we calculated the strand bias of each bidirectional locus as the log_2_ ratio of plus- to minus-strand signal. 53-55% of loci showed a >2-fold strand bias at each timepoint. However, strand bias among bidirectional loci was unimodal and centered near zero, without distinct plus- or minus-dominant classes (Supplementary Fig. S1A). Strand preference of individual enhancer loci was nevertheless stable over development: of 565 loci with a dominant strand in at least two timepoints, 79 (14%) changed the dominant strand, far below the ∼50% expected if the bias was independent between timepoints (17%, 9% and 14% switching for 8 vs 24, 24 vs 48 and 8 vs 48 hpf, respectively; p < 0.0001 for each comparison in a permutation test; Supplementary Fig. S1B). This bias was also correlated between timepoints (Spearman ρ = 0.52-0.66, n=523-867 loci; Fig.1D), and the correlation did not decline with increasing temporal distance (ρ = 0.58 for 8 vs 48 hpf compared with ρ = 0.52 for 8 vs 24 hpf). As these values stem from independent libraries for each timepoint, our results argue that strand bias among individual enhancer loci is not random, but a stable feature over the course of development.

Next, we examined how gene and enhancer activity changes over our time course. To this end, we assigned each TSS locus to one of seven classes, corresponding to all possible combinations of the three time points (8, 24 and 48 hpf) at which it was active: 1) constitutive (active at all observed timepoints), 2) early-only (active at 8 hpf only), 3) early-mid (active at 8 hpf & 24 hpf), 4) mid-only (active at 24 hpf only), 5) mid-late (active at 24 hpf & 48 hpf), 6) late-only (active at 48 hpf only), and 7) biphasic (active at 8 hpf and 48 hpf, but not at 24 hpf). Only 8.5% of enhancer loci were constitutively active, while more than 90% showed dynamic transcriptional patterns (Fig. 1E). This is consistent with the established role of developmental enhancers in mediating spatiotemporal gene regulation during embryogenesis (Bogdanović et al., 2012; Zabidi et al., 2015).

The striking dynamics we found for enhancer TSSs are in strong contrast to genic TSSs that we co-identified in our data set. Here, constitutive TSSs comprised 63.3% of our data set (Fig. 1F). To test whether the dynamics of genic TSSs reflect known developmental programs, we performed GO enrichment analysis on the genes active at each timepoint and in each dynamics class (see Methods). The constitutively active class showed significant enrichment for GO terms associated with fundamental cellular and developmental processes. These included RNA metabolism (RNA processing, splicing and ribosome biogenesis), protein synthesis and homeostasis (translation, translational initiation and protein homeostasis), and gene expression regulation (chromatin organization, nucleosome assembly and transcriptional regulation) (Supplementary Fig. 1C). In addition, a subset of constitutively active genes was associated with developmental processes, including gastrulation, convergent extension, heart looping and embryonic morphogenesis. The same terms also dominated GO analysis of all genes active at each individual time point, because the constitutive class accounts for most genes active at any given stage (Supplementary Table S2).

In contrast, the remaining dynamics classes were enriched for GO terms associated with specific developmental processes. The second- and third-largest classes, mid-late (12.1%) and late-only genes (9.2%), were enriched for GO terms specific to processes associated with these developmental stages. Mid-late genes were primarily related to blood and circulatory functions, including oxygen transport, blood coagulation and complement activation, as well as cardiac and skeletal muscle contraction. In addition, enrichment of sprouting angiogenesis, lymphangiogenesis and neuron differentiation points to ongoing vascular and nervous system development during this period. These findings are consistent with the onset of heartbeat and blood circulation around this developmental stage (Kimmel et al., 1995; Stainier, 2001) (Supplementary Fig. 2A).

Late-only genes were strongly enriched for GO terms associated with neuronal communication and signaling, including regulation of calcium ion-dependent exocytosis, neurotransmitter transport, neuropeptide signaling and Rab protein signal transduction. In addition, enrichment of cellular responses to calcium ions, calcium and sodium ion transmembrane transport, and GPCR-mediated signaling points to the functional specialization of cellular signaling mechanisms. These findings are consistent with the progressive functional organization of neuronal networks and the maturation of neurotransmitter-mediated signaling and sensorimotor behaviors (Brustein et al., 2003; Saint-Amant & Drapeau, 1998). Notably, eye-related terms, including lens development in the camera-type eye and visual perception, were exclusively enriched in the late-only class, consistent with the structural and functional maturation of the visual system during this period (Easter & Nicola, 1996; Greiling & Clark, 2009). In addition, enrichment of ossification and homophilic cell-cell adhesion reflects ongoing skeletal development and tissue organization during the pharyngula period (Mork & Crump, 2015; Sampedro et al., 2018; Supplementary Fig. 2B).

The remaining four dynamics classes comprised substantially fewer genes, leading to fewer terms passing our filtering thresholds (see Methods) and GO term enrichment statistics becoming less reliable. Early-only genes were enriched for GO terms associated with cell cycle regulation and early developmental processes, including mitotic cell cycle phase transition and heart morphogenesis. The enrichment of cell cycle-related terms is consistent with the developmental regulation of cell-cycle dynamics during early embryogenesis (Kimmel et al., 1994), while the enrichment of heart morphogenesis-related terms reflects the early specification and subsequent differentiation of cardiac progenitors during zebrafish gastrulation (J. Liu & Stainier, 2012).

Additional enrichment for defense response, immune response and G protein-coupled receptor signaling pathway indicates the involvement of genes associated with cellular signaling and response mechanisms at this stage. Although functional immune responses become more apparent later in zebrafish embryogenesis, innate immune-related gene expression is established during early development (Sun et al., 2014) (Supplementary Fig. S2C). Interestingly, spliceosome assembly-related terms were specifically enriched in both early-only and early-mid dynamics classes. These included formation of quadruple SL/U4/U5/U6 snRNP, spliceosomal tri-snRNP complex assembly and mRNA 5’-splice site recognition. The enrichment of these terms highlights the representation of genes involved in core spliceosomal functions among early active genes (Supplementary Fig. S2C, D). The importance of RNA-processing machinery during early embryogenesis is further supported by studies in zebrafish demonstrating dynamic regulation of splicing factors and alternative splicing during embryonic development, including their activation in association with zygotic genome activation and their expression during gastrulation (Z. Liu et al., 2022; Xiao & Wang, 2022).

The remaining two classes, mid-only and biphasic genes displayed relatively few GO terms (Supplementary Fig. S2E, F). The mid-only class showed only three enriched terms (potassium ion transport, G protein-coupled receptor signaling pathway and actin cytoskeleton organization). In contrast, the biphasic class was enriched for embryonic hematopoiesis, potentially reflecting the involvement of genes associated with hematopoietic programs during early primitive specification and the emergence of definitive hematopoiesis during later development (Jagannathan-Bogdan & Zon, 2013; Stosik et al., 2022). Additional enriched terms included carbohydrate transport, regulation of monoatomic ion transmembrane transport, protein homooligomerization, purine nucleotide biosynthetic process and visual perception (Supplementary Fig. S2F).

Together, our csRNA-seq time course identifies enhancer TSSs at single-nucleotide resolution and resolves their transcriptional dynamics during early embryogenesis. GO enrichment of genes with annotated TSSs mirrored known developmental programs, supporting the sensitivity of our approach to stage-specific transcription.

### RfxCas13d-mediated perturbation of enhancer RNAs affects developmental gene expression in zebrafish

Following the identification of actively transcribed enhancers during zebrafish development, we next sought to perturb specific eRNAs by use of a CRISPR-RfxCas13d-mediated knockdown approach. Because eRNAs are short-lived and only present in the nucleus (Andersson et al., 2014; De Santa et al., 2010; Kim et al., 2010), they are difficult to target for RfxCas13d-mediated degradation. We thus adapted a previously established protocol (Hernandez-Huertas et al., 2022; Kushawah et al., 2020) for the use of RfxCas13d targeting in zebrafish embryos to our specific needs. In more detail, we first constructed a RfxCas13d variant that carries two NLS sequences for efficient nuclear targeting and expressed and purified the recombinant protein. Moreover, we optimized gRNA and protein injection ratios to yield the most efficient KD efficiency possible, while not triggering toxic effects in the embryos. For knockdowns targeting mRNAs, we used one of two delivery formats depending on when the target is expressed. For the early-expressed *tbxta*, we injected ∼5 ng of NLS-RfxCas13d-NLS protein, pre-assembled with the respective gRNAs into ribonucleoprotein complexes before injection. For the later expressed *neurog1*, we instead injected ∼900 pg of RfxCas13d mRNA. All gRNAs were chemically modified to enhancer their stability (Synthego Corporation) and designed with a 23-nt spacer and a stem loop disruption, a modification previously shown to enhance RfxCas13d-mediated RNA targeting (Hernandez-Huertas et al., 2022; Wessels et al., 2020). The target was addressed using three gRNAs, with a total of approximately 1000 pg gRNA injected per embryo. The assembled components were injected into one-cell-stage embryos in two successive 1-nL injections (2 nL total per embryo) (see Methods).

Before targeting enhancer transcripts, we tested our optimized protocol on a protein-coding gene with a well-characterized developmental role. The zebrafish *tbxta* gene, also known as *no tail* (*ntl*), encodes a T-box transcription factor required for early mesoderm development (Garnett et al., 2009). Loss of *tbxta* function produces the characteristic no-tail phenotype (Halpern et al., 1993), a readout scored by eye that makes the gene a convenient benchmark for gene perturbation technologies. Critically, RfxCas13d-mediated *tbxta* knockdown has already been demonstrated in zebrafish embryos (Kushawah et al., 2020), providing a direct point of comparison for our protocol. RNA-seq data from zebrafish development (White et al., 2017) show strong *tbxta* expression throughout gastrulation, including at 50% epiboly (Supplementary Fig. S3). This is why we assessed *tbxta* knockdown efficiency at this stage by RT-qPCR. *tbxta* transcript levels were significantly reduced in RfxCas13d-injected embryos relative to controls that had been injected with gRNAs alone (Welch’s t-test, p < 0.0001; Supplementary Fig. S4A). Injected embryos also developed the no-tail phenotype at Prim-15, with an extraordinary penetrance of 82–98% across five independent experiments (Supplementary Figure S4B). We classified phenotypic severity by the extent of posterior axis truncation as follows: class I, mild to moderate phenotypes with a shortened and partially malformed tail; class II, extremely shortened tail (Supplementary Fig. S4C).

Motivated by the high knockdown efficiency that we achieved for *tbxta* mRNA, we next applied our optimized protocol to *tbxta*-linked eRNAs. *tbxta* expression is controlled by four *cis*-regulatory elements: Two of these, termed E1 (50 bp long) and E2 (39 bp long), are located just upstream of the *tbxta* TSS (Fig. 2A, C), respond to BMP/Wnt and Nodal signaling, and drive *tbxta* expression throughout the margin of the animal during gastrulation (Harvey et al., 2010). The additional two distal elements, termed Hox element 1 and 2, located ∼24 kb and ∼28 kb upstream (Fig. 2A, D), support robust *tbxta* expression in the tailbud and posterior somites during somitogenesis and were also shown to drive expression during gastrulation using transgenic reporter assays (Ye et al., 2021).

**Figure 2.**
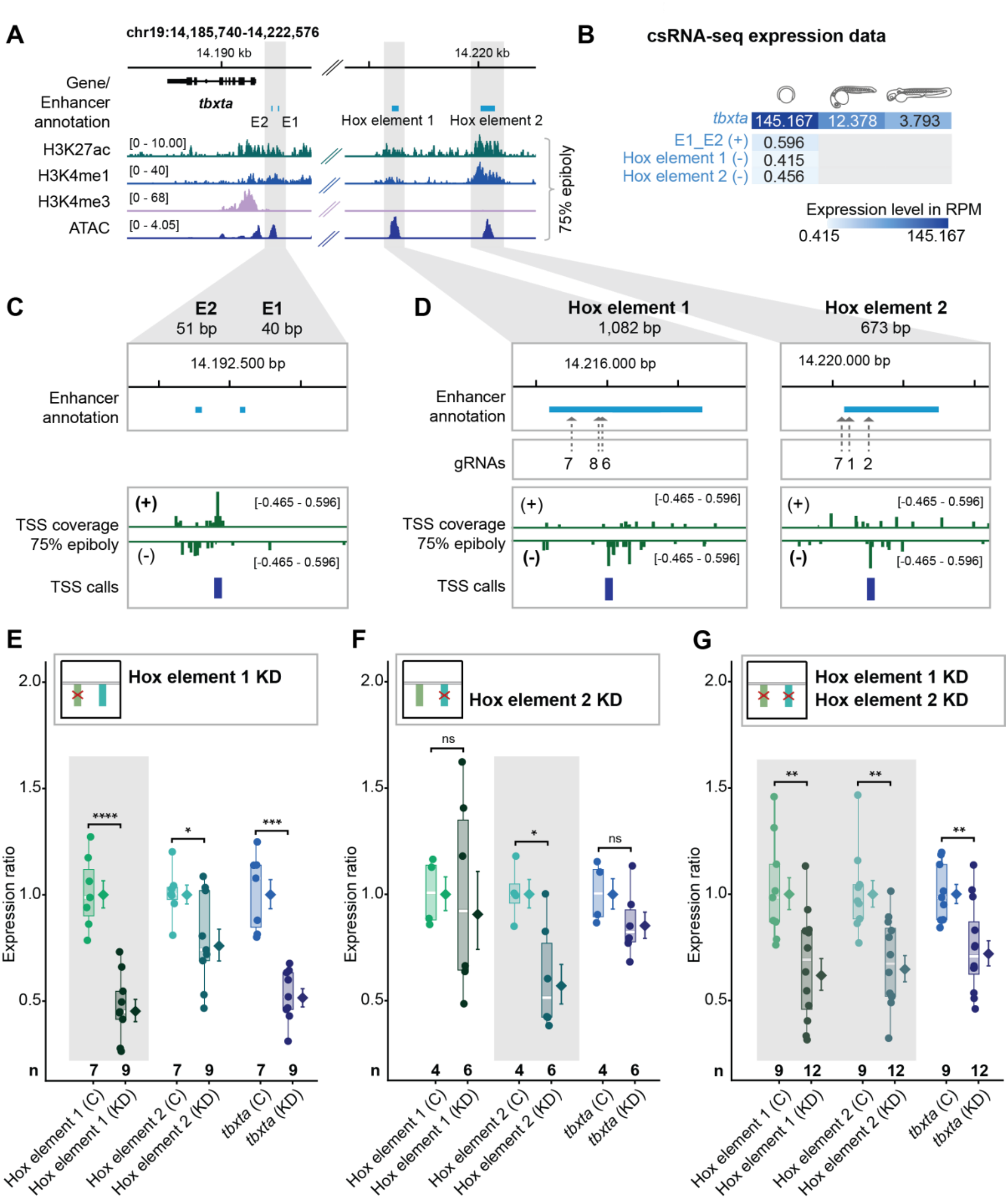
CRISPR–RfxCas13d-mediated depletion of enhancer-derived transcripts from Hox element 1 and Hox element 2 in zebrafish embryos. **(A)** Overview of the *tbxta* locus and its associated *cis*-regulatory elements (chr19:14,185,740–14,222,576; danRer11); the break indicates that the intervening region is not drawn to scale. Two small enhancer elements, E1 (40 bp) and E2 (51 bp), were identified upstream of *tbxta* in close proximity to its transcription start site (TSS), 984 bp and 665 bp upstream of it respectively (Harvey et al., 2010). Two additional, more distal elements, located 24.44 kb and 28.49 kb upstream of the *tbxta* TSS, were previously identified as Hox13-binding sites and shown to support robust *tbxta* expression (Ye et al., 2021); these are referred to as Hox element 1 and Hox element 2, respectively. Shown from top to bottom: gene and enhancer annotation, H3K27ac, H3K4me1 and H3K4me3 ChIP-seq (Bogdanović et al., 2012) and ATAC-seq (Bogdanović et al., 2016) profiles, all at 75 % epiboly. Grey shading marks the four regulatory elements; data ranges are indicated in brackets. **(B)** Heat map of csRNA-seq expression levels (reads per million, RPM) for TSS calls overlapping previously annotated gene and enhancer loci, shown for the *tbxta* gene TSS, the single TSS call located between E1 and E2 (E1_E2), Hox element 1 and Hox element 2 at 75% epiboly, Prim-5 and Long pec stages. The transcribed strand of each element is given in parentheses. Grey fields indicate stages at which no TSS call was detected for the respective element. **(C)** IGV browser view of the E1 and E2 region (E1, 40 bp; E2, 51 bp; chr19:14,191,800–14,193,200; danRer11). Shown from top to bottom: enhancer annotation, strand-specific TSS coverage and TSS calls from csRNA-seq at 75% epiboly. A single TSS call lies between the two elements and is transcribed from the plus strand. Data ranges are indicated in brackets. **(D)** IGV browser views of Hox element 1 (1,082 bp; chr19:14,215,400–14,217,000) and Hox element 2 (673 bp; chr19:14,219,500–14,221,000) (danRer11), showing the positions of the gRNA target sites. Tracks as in **(C)**. Three gRNAs were designed per element, positioned within a 250-bp window downstream of the respective TSS. Both elements are transcribed from the minus strand. **(E–G)** Relative expression of the Hox element 1- and Hox element 2-derived transcripts and of *tbxta* at 75% epiboly, measured by RT-qPCR after KD of Hox element 1 **(E)**, Hox element 2 **(F)**, or both elements simultaneously **(G)**. NLS-RfxCas13d-NLS protein was assembled with the gRNAs shown in **(D)** into ribonucleoprotein complexes and injected into one-cell-stage embryos, using three gRNAs per target for the single KDs and two gRNAs per target for the double KD; control embryos received the corresponding gRNA set without RfxCas13d protein. Expression ratios were calculated using the Pfaffl method and are shown as box-and-whisker plots (center line, median; box, interquartile range; whiskers, minimum and maximum). Points represent biological replicates, each a pool of 15–20 embryos, collected from two to four independent injection experiments; n is given below each box. The diamond and bars next to each box show the geometric mean ± standard error, calculated on log-transformed expression ratios. Grey shading indicates the respective KD target(s). *tbxta* expression was measured alongside each enhancer KD to assess the contribution of the enhancer-derived transcripts to *tbxta* expression. KD of Hox element 1 reduced its own transcript by 54.8%, the Hox element 2 transcript by 24.1% and *tbxta* by 48.7%; KD of Hox element 2 reduced its own transcript by 43.0%, without significant effects on the Hox element 1 transcript or on *tbxta*; simultaneous KD of both elements reduced Hox element 1, Hox element 2 and *tbxta* transcripts by 38.2%, 35.3% and 28.0%, respectively. Statistical significance was assessed by two-sided Welch’s *t*-test on untransformed values; normality was confirmed for all comparisons shown by Shapiro–Wilk testing (see Methods). Asterisks indicate p-values (ns, not significant; * p < 0.05; ** p < 0.01; *** p < 0.001; **** p < 0.0001). Full statistics are given in Supplementary Table S4A.

At the 75% epiboly stage, our csRNA-seq data revealed only a single enhancer TSS between the proximal elements E1 and E2 (0.596 Reads per million (RPM) (Fig. 2B), however, we found both Hox elements to be unidirectionally transcribed (Fig. 2B, D; 0.415 and 0.456 RPM respectively). The subsequent integration of our csRNA-seq data with ATAC-seq (Bogdanović et al., 2016) and H3K4me1/H3K27ac ChIP-seq profiles (Bogdanović et al., 2012) further supported the regulatory potential of all four enhancer regions at the 75% epiboly stage (Fig. 2A). Because our data more allowed for the distinct detection of the enhancer TSSs of both Hox elements, we opted for knocking down these two eRNAs using our optimized RfxCas13d system. For this we designed our gRNAs within a 250-bp window downstream of the transcription start sites identified by csRNA-seq analogues to the gene KD (Fig. 2D).

In doing so, we could efficiently deplete the Hox element 1-associated eRNA (Welch’s t-test, p < 0.0001), as measured by RT-qPCR at 50% epiboly (Fig. 2E). The depletion of Hox element1 eRNA concomitantly led to a 48% reduction in *tbxta* expression (Fig. 2E). Next, when we targeted the eRNA transcribed from Hox element 2, we also found it to be significantly reduced (Welch’s t-test, p = 0.013). In contrast, however, the concomitant reduction of *tbxta* expression by just about 14% was not significant (Fig. 2F). Having detected a reduction in *tbxta* levels by degrading both Hox element 1 and 2-linked eRNAs, we next asked whether a double knockdown of both eRNAs would result in an even more pronounced loss of *tbxta* transcript. To accomplish a double knockdown, we combined two gRNAs targeting each transcript, while keeping the total gRNA amount constant at approximately 1000 pg per embryo. Interestingly, the simultaneous knockdown of both eRNAs, which could be efficiently achieved (Hox element 1, p = 0.0042, Hox element 2, p = 0.0016) (Fig. 2G), only resulted in a 28% reduction of *tbxta* levels, arguing against an additive effect of a double knockdown as compared to individual eRNA knockdowns.

Because both the knockdown of Hox element 1 eRNA and the simultaneous knockdown of both eRNAs significantly reduced *tbxta* mRNA levels, we expected this condition to generate a detectable phenotype. To test this, we examined embryo morphology at the Prim-15 stage, when loss of *tbxta* function produces the characteristic no-tail phenotype (Halpern et al., 1993). In contrast to our expectation, none of the eRNA knockdowns produced a severe no-tail phenotype (Supplementary table S4B), indicating that the reduction in *tbxta* expression achieved here was insufficient to cause an overt morphological defect. To examine possible defects not apparent from overall animal morphology, we additionally performed whole-mount in situ hybridization (WISH) for *tbx16* at the Prim-5 stage for all prior eRNA KD experiments, as *tbx16* serves as an early mesodermal marker gene and had already shown to be reduced in Hox element 1 deletion experiments (Ye et al., 2021). However, we detected no significant difference between knockdown and control embryos in this molecular readout of mesoderm development (Supplementary Fig. S4D, Supplementary table S4B). Together, these observations suggest that a partial reduction in *tbxta* transcript levels is tolerated during tail and mesoderm development, potentially reflecting the differential sensitivity of developmental processes to *tbxta* dosage. Similar dosage-dependent effects have been described for mammalian Brachyury (*T*), the orthologue of zebrafish *tbxta* (Schulte-Merker et al., 1994), in mouse embryos and human gastruloid models (Bulger et al., 2023; Kispert & Herrmann, 1994).

In summary, these experiments show that eRNAs from Hox elements 1 and 2 can be depleted individually and simultaneously with our optimized NLS-RfxCas13d-NLS system (Fig. 2E-G). Despite their predicted instability and predominant nuclear localization (Andersson et al., 2014; De Santa et al., 2010; Kim et al., 2010), eRNA levels could be specifically reduced for all tested eRNAs with each knockdown leading to a simultaneous reduction of *tbxta* levels. Interestingly, although all KD targets could be significantly reduced, knockdown of the transcript associated with Hox element 2 did not result in a significant reduction in target gene expression. On the one hand, this supports the specificity of our KD approach and suggests an absence of detectable off-target effects on target gene expression. On the other hand, Ye et al., 2021 reported stronger Hox13b binding at Hox element 1 than at Hox element 2, suggesting that the two elements may contribute to target gene regulation to different extents. However, RfxCas13d-mediated knockdown of *tbxta*-linked eRNAs reduced *tbxta* transcript levels less efficiently than direct targeting of *tbxta* mRNA: 48% for Hox element 1, 15% for Hox element 2, and 28% for the double knockdown (Fig. 2E–G), compared with 71% for the mRNA-directed guides (Supplementary Fig. S4A). This weaker knockdown may explain the absence of detectable morphological changes at the Prim-5 and Prim-15 stages.

### Enhancer RNAs that originate from the LSE enhancer of *neurog1* contribute to Rohon-Beard neuron development

To extend our investigation of eRNA function in zebrafish development, we next examined the role of enhancer transcription at the *neurogenin1* (*neurog1*) locus. *neurog1* encodes a proneural basic helix–loop–helix transcription factor expressed in discrete domains of the zebrafish neural plate from the end of gastrulation (Blader et al., 1997; Korzh et al., 1998), where it is required for the formation of primary sensory neurons (Cornell & Eisen, 2002; Golling et al., 2002). Its expression is controlled by several enhancers, named by the regions they were found to drive *neurog1* expression. The Lateral stripe element (LSE), the anterior neural plate element (ANPE) and an element (LATE), that was found to be expressed in the diencephalon and hindbrain (Blader et al., 2003, 2004). Together they generate a spatially complex pattern (Fig. 3A, Blader et al., 2003, 2004), making the locus well suited to asking whether individual enhancer transcripts make separable contributions.

**Figure 3.**
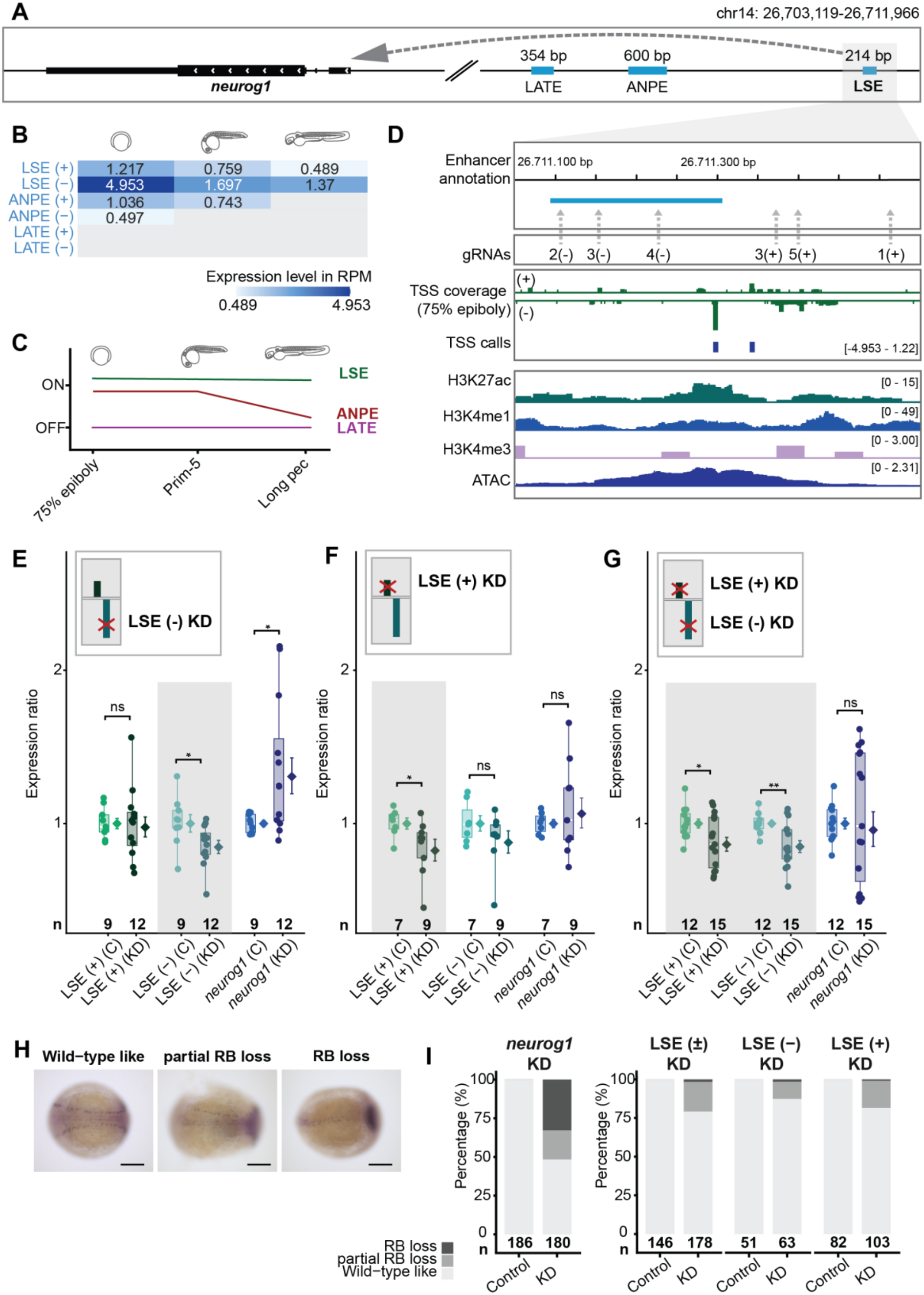
CRISPR–RfxCas13d-mediated depletion of *neurog1*-associated enhancer transcripts and their contribution to the development of Rohon-Beard neurons. (A) Overview of the *neurog1* locus and its associated cis-regulatory elements (chr14:26,703,119–26,711,966; danRer11). The three enhancer elements shown are LATE; 354 bp, the Anterior Neural Plate Enhancer (ANPE; 600 bp) and the Lateral Stripe Element (LSE; 214 bp). Element coordinates follow the DANIO-CODE annotation (Baranasic et al., 2022). The LATE, ANPE and LSE regions were originally identified by reporter deletion analysis (Blader et al., 2003, 2004), where they are defined relative to the *neurog1* start site rather than by genomic coordinates; the annotated intervals used here therefore need not match those boundaries exactly. The break in the line indicates that the distal region is not drawn to scale. The dashed arrow indicates regulation of *neurog1* by the LSE. **(B)** Heat map of csRNA-seq expression levels (reads per million, RPM) for TSS calls overlapping previously annotated gene and enhancer loci, shown for LSE, ANPE and LATE in both transcriptional orientations (+/−) at 75% epiboly, Prim-5 and Long pec stages. Gray fields indicate stages at which no TSS call was detected for the respective element and orientation. **(C)** Schematic of the temporal activity of the *neurog1*-associated enhancer elements LSE, ANPE and LATE at 8, 24 and 48 hpf (75% epiboly, Prim-5 and Long pec stages), based on the csRNA-seq TSS calls shown in (B). LSE remains transcriptionally active across all three stages, ANPE is no longer detected at 48 hpf, and no TSS was detected at LATE at any stage analyzed. **(D)** IGV browser view of the LSE locus (chr14:26,711,050–26,711,550; danRer11), corresponding to the region boxed in (A), showing the positions of the gRNA target sites relative to the TSSs identified by csRNA-seq at 75% epiboly. Three gRNAs per orientation were designed within a 200-bp region downstream of the respective TSS, targeting transcripts originating from both transcriptional orientations; the strand targeted by each gRNA is given in parentheses. Shown from top to bottom: enhancer annotation, gRNA target sites, strand-specific TSS coverage and TSS calls from csRNA-seq at 75% epiboly, H3K27ac, H3K4me1 and H3K4me3 ChIP-seq (Bogdanović et al., 2012) and ATAC-seq (Bogdanović et al., 2016) profiles. Data ranges are indicated in brackets. **(E–G)** Knockdown of LSE-derived transcripts. Relative expression of LSE (+), LSE (−) and *neurog1* transcripts at 75% epiboly, measured by RT-qPCR after CRISPR–RfxCas13d-mediated knockdown of LSE (−) (**E**; four independent injection experiments, 15 or 30 embryos per pool; LSE (−), p = 0.037; LSE (+), p = 0.96; *neurog1*, p = 0.017), of LSE (+) (**F**; three independent injection experiments, 15 or 25 embryos per pool; LSE (+), p = 0.044; LSE (−), p = 0.30, Wilcoxon rank-sum test; *neurog1*, p = 0.38), or of both LSE-derived transcripts simultaneously (LSE (±)) (**G**; four independent injection experiments, 17–30 embryos per pool; LSE (+), p = 0.030; LSE (−), p = 0.0035; *neurog1*, p = 0.98, Wilcoxon rank-sum test). Insets indicate the targeted transcript(s). At the one-cell stage, 2C-NLS-RfxCas13d mRNA was co-injected with three gRNAs per target (single KDs) or two gRNAs per target (double KD). C, control (embryos injected with the respective gRNAs only, without RfxCas13d mRNA); KD, knockdown. Expression ratios were calculated using the Pfaffl method. Box plots show the median (center line), the interquartile range (box) and the minimum and maximum values (whiskers); points represent biological replicates (pools of embryos) and n is given below each box. The diamond and bars next to each box indicate the geometric mean ± standard error, calculated on log-transformed expression ratios. Gray shading marks the respective KD target(s); *neurog1* expression was measured to assess the contribution of the enhancer-derived transcripts to *neurog1* expression. P-values are from Welch’s t-tests unless stated otherwise; tests were selected on the basis of Shapiro–Wilk normality testing (see Methods). Asterisks indicate unadjusted p-values (ns, not significant; * p < 0.05; ** p < 0.01; *** p < 0.001; **** p < 0.0001). Full statistics are given in Supplementary Table S4A.

Before targeting *neurog1*-linked eRNAs, we tested the direct knockdown of the *neurog1* transcript (as we did for *tbxta* before, Supplementary Fig. S4A). Because *neurog1* is not expressed until the end of gastrulation (Supplementary Fig. S3, Korzh et al., 1998; White et al., 2017), its knockdown provides a more stringent test of the RfxCas13d system than *tbxta* does. To address this, we delivered RfxCas13d as mRNA rather than as purified protein, an approach previously shown to outperform protein–gRNA complexes for genes expressed from 7–8 hpf onward (Moreno-Sánchez et al., 2025). This strategy proved to be effective. RT-qPCR at 75% epiboly revealed a 42% reduction in *neurog1* transcript levels relative to controls (Welch’s t-test, p = 0.002; Supplementary Fig. S4E). Next, we asked whether this depletion was sufficient to perturb development. *neurog1* is expressed in the neural plate at the end of gastrulation, preceding primary neuron differentiation (Blader et al., 1997; Korzh et al., 1998; Ma et al., 1996a) and is therefore required for the formation of Rohon-Beard (RB) sensory neurons and dorsal root ganglia (Cornell & Eisen, 2002; Dyer et al., 2014). Whole mount ISH revealed the expected loss of RB neurons in 51.7% of *neurog1* knockdown embryos (Supplementary Fig. S4F, G). Taken together, thus, the RfxCas13d-mediated knockdown of *neurog1* leads to a significant reduction of transcript levels and a scorable phenotype, providing the baseline against which we decided to pursue *neurog1* eRNA depletion.

csRNA-seq detected robust enhancer TSSs at the LSE in all three developmental stages (Fig. 3B, C). Moreover, the csRNA-seq signal overlapped with H3K27ac, H3K4me1, and ATAC-seq enrichment (Fig. 3D), consistent with the established regulatory role of the LSE. Among these, LSE is required for *neurog1* expression in the lateral stripes of the posterior neural plate, which contain the precursors of Rohon–Beard sensory neurons (Blader et al., 2003), while *neurog1* itself is required for Rohon–Beard neuron formation, as shown by morpholino knock-down (Cornell & Eisen, 2002). For ANPE, bidirectional enhancer TSSs were detected at 75% epiboly, resolving to a single, unidirectional TSS at Prim-5, with no TSS detectable at Long pec. This progression parallels the characterization of the ANPE as a neural plate element (Blader et al., 2003). In contrast, no TSS was detected at the LATE element at any stage analyzed (Fig. 3B, C). This is likely a sensitivity limitation of our bulk approach: LATE drives *neurog1* expression in the diencephalon and hindbrain of the embryonic brain (Blader et al., 2004), and transcripts from these spatially restricted domains are expected to fall below the detection threshold in whole-embryo libraries.

As we found LSE to be transcribed throughout all developmental stages that we analyzed and because it directs the formation of RB neurons, we selected the eRNAs emanating from the LSE for further functional analysis. Our csRNA-seq data revealed two distinct bidirectional enhancer TSSs at the LSE (Fig. 3B, D). However, we found the usage of both TSSs to be strongly biased between strands. At 75% epiboly the negative-strand transcript (LSE (-)) had a TSS with 4.95 RPM, whereas the positive-strand transcript (LSE (+)) TSS was only a quarter as prominent (∼1.2 RPM) (Fig. 3B, D). This asymmetry prompted us to ask whether the two transcripts might contribute differently to regulate *neurog1* expression. Intriguingly, such question cannot be addressed by conventional enhancer perturbation approaches such as Cas9-mediated deletion (Thompson et al., 2020; Torbey et al., 2018; Ye et al., 2021), CRISPRi (Chan et al., 2025; Chong-Morrison et al., 2023), or transgenic reporter assays (Blader et al., 2003, 2004), all of which require the removal or silencing of the enhancer element in its entirety. To disentangle their potentially differential effect on *neurog1* expression, we designed three separate knockdown experiments to target the negative-strand transcript (LSE (-)), the positive-strand transcript (LSE (+)), or both simultaneously (LSE (±)) and assessed each by RT-qPCR at 75% epiboly and by whole-mount ISH against the *isl-1* gene, which labels primary neurons, including the Rohon-Beard neurons in the dorsal spinal cord (Inoue et al., 1994), at the 6-somite stage to score the formation of RB neurons. Because genomic deletion of the LSE reduces *neurog1* expression (Blader et al., 2003, 2004), we expected depletion of either eRNA to lower *neurog1* transcription, possibly to a different extent. When targeting the abundant LSE (−) transcript by our RfxCas13d system, we were able to significantly reduce its levels (15% decrease; Welch’s t-test, p = 0.037), while leaving the LSE (+) transcript unchanged (Fig. 3E). This confirms that the two divergent LSE transcripts can be depleted independently. It further argues against collateral activity of RfxCas13d (Moreno-Sánchez et al., 2025) under our conditions: the LSE (+) transcript is produced from the same regulatory element, in the same cells, and is immediately adjacent to the targeted transcript, making it a stringent reporter for sequence-independent cleavage of neighboring RNAs. Its unchanged levels indicate that depletion was confined to the intended target. The effect on the target gene, however, was the opposite of what we had predicted: *neurog1* expression increased by approximately 31% (fold change, 1.306; Welch’s t-test, *p* = 0.017) (Fig. 3F), in contrast to the 42% reduction in *neurog1* transcript levels observed following direct targeting of *neurog1* (Welch’s t-test, *p* = 0.002). Despite this increase, whole-mount ISH against *isl1* revealed RB neuron defects in 13% of embryos (8/63), although these consisted predominantly of a reduced number of *isl1*-positive cells rather than complete RB neuron loss (Fig. 3 H, I). Even though RB precursors are specified during late gastrulation, depending on appropriate *neurog1* expression during this stage, where the fate is determined, the direction of this *neurog1* transcript abundance (increase) in this window, does not correspond to a simple loss of *neurog1* function. Since proneural activity is dose- and context-sensitive, with *neurog1* misexpression sufficient to induce ectopic neurons (Blader et al., 1997; Ma et al., 1996), elevated levels would not be expected to be phenotypically neutral. To determine whether the elevated *neurog1* levels persist for longer, are reversed, or reflect a shift in the timing of *neurog1* expression would require a fine-sliced developmental time course.

We next targeted the less abundant LSE (+) transcript for RfxCas13d-mediated degradation. RT-qPCR confirmed its significant and likewise strand-specific depletion (18% decrease; Welch’s t-test, p = 0.043; n = 7 control, 9 knockdown), while the non-targeted LSE (−) transcript remained again unaffected (Fig. 3F). In contrast to depleting LSE (−), the depletion of LSE (+) did not significantly change *neurog1* expression. Transcript levels instead varied widely across embryos with no directional trend. Intriguingly, though, 18% of embryos (19/103) displayed a partial loss of RB neurons (Fig. 3 H, I). We attribute this to variable knockdown efficiency between embryos: in a subset, *neurog1* may fall below the level required for normal RB specification, while averaging across embryos masks this effect. The partial penetrance of the phenotype is consistent with such batch-to-batch variability.

Finally, we depleted both LSE enhancer transcripts simultaneously, which resulted in a significant reduction of both targeted eRNAs: LSE (−) eRNA was reduced by 15% (Welch’s t-test, p = 0.003), while LSE (+) eRNA was reduced by ∼14% (Welch’s t-test, p = 0.03) (n = 12 control, 15 knockdown). As was the case for the LSE (+) knockdown, *neurog1* expression again showed no significant change, but pronounced batch-to-batch variability in which individual batches (17-30 embryos) either showed strong *neurog1* up- or downregulation (Fig. 3G). *isl1* whole mount ISH on this double knockdown revealed reduced RB neuron formation in ∼21% of the knockdown embryos (37/178). Amongst these phenotypes the complete loss of RB neurons occurred in only ∼2% (3/178) of cases, compared with the far higher proportion of complete RB neuron loss ∼32% (59/180) following direct *neurog1* mRNA knockdown (Fig. 3 I).

Together, these results show that LSE-derived transcripts can be depleted by our RfxCas13d system and that their depletion is associated with impaired RB neuron formation. The effects of LSE eRNA depletion on *neurog1* transcript levels, however, did not follow our expectations. Because the LSE is required for *neurog1* expression (Blader et al., 2003), we expected that depleting the non-coding transcripts generated from it would lead to lower *neurog1* levels. This is not what we observed (Fig. 3E-G). Depletion was nonetheless strand-specific in each single knockdown, with the transcript from the opposite strand unchanged (Figs. 3E, F), indicating that the two divergent transcripts can be perturbed independently of each other even though their TSSs lie within 46 bp. Of the three knockdowns, only LSE (−) depletion significantly altered steady-state *neurog1* transcript levels, which rose rather than fell; depletion of the LSE (+) transcript or of both together produced no significant change, instead broadening the distribution of *neurog1* levels in either direction (Figs. 3E-G). The phenotypes, however, did not follow this pattern. In all three knockdowns the phenotypes were milder than those following a direct *neurog1* knockdown, consisting predominantly of partial rather than complete RB neuron loss. (Fig. 3I). In our experiments a complete loss of RB neurons is essentially confined to the direct *neurog1* mRNA knockdown (Supplementary Fig. S4).

In summary, the relationship between *neurog1* transcript levels and RB neuron phenotype is harder to interpret than it first seemed. Two readouts were used. *neurog1* steady-state transcript levels were quantified by qRT-PCR in whole embryos at 75% epiboly (8 hpf), shortly after the onset of *neurog1* expression, and RB neurons were scored by *isl1* in situ hybridization at the 6-somite stage (12 hpf). These stages sample RB development at two defined points relative to fate determination: the RB gene regulatory network operates at the neural plate border from 70% epiboly through the 2-somite stage (Rossi et al., 2009), and at bud stage *neurog1* is expressed in the lateral stripes of the posterior neural plate from which RB neurons arise (Blader et al., 2003). The transcript measurement at 75% epiboly therefore falls within the window in which RB fate is determined, whereas the 6-somite count lies after its completion and reports the resulting phenotype. The relationship between the two is nonetheless not straightforward. As *neurog1* was quantified at a single stage, the increase measured at 75% epiboly does not need to persist across the remainder of the specification window. More fundamentally, steady-state mRNA abundance is an indirect and noisy proxy for enhancer output, since it integrates transcription, processing and decay across the whole embryo; the variability we observed may therefore obscure a real relationship between LSE transcript depletion and *neurog1* regulation rather than reflect its absence. We therefore turned to an assay that reports nascent transcription directly following LSE perturbation, resolved within the window in which RB neurons are specified.

### Single-molecule imaging reveals that the LSE eRNAs sustain *neurog1* transcription

Bulk RT-qPCR reports steady-state mRNA levels across the whole embryo, a signal dominated by the stable cytoplasmic pool, so changes in transcription are diluted and effects confined to the spatially restricted *neurog1* domain are underrepresented. We therefore turned to single-molecule fluorescence in situ hybridization (smFISH; Stapel et al., (2015)), which resolves *neurog1* RNA in single cells and separates the nuclear from the cytoplasmic pool. Because the nuclear pool comprises nascent transcripts as well as newly synthesized transcripts awaiting export, it tracks ongoing transcription more closely than total mRNA does, thus providing a suitable read-out of nascent transcription. To increase signal intensity we used an smFISH protocol adapted to cryosections (see Methods), stained nuclei with DAPI, cell outlines with phalloidin (Fig. 4A) and detected *neurog1* mRNA with TAMRA-labeled probes (Oka & Sato, 2015). Images were analyzed with FISH-quant v2 (Imbert et al., 2022). Transcripts were detected in three dimensions, dense clusters resolved into single transcripts, and each transcript assigned to the nucleus or cytoplasm of cells segmented with Cellpose (Stringer et al., 2021; Stringer & Pachitariu, 2025; Supplementary Fig. S5A). Nuclear and cytoplasmic transcript densities (transcripts per µm²) were compared separately between knockdown and control embryos, considering only nuclei with an area of at least 17.1 µm² to exclude partially sectioned nuclei (see Methods; Supplementary Fig. S6A, B; embryo and cell numbers in Supplementary Table S5A). Effects are reported as rate ratios (RR, knockdown/control), with RR < 1 indicating a reduction. To exclude partially sectioned nuclei, only nuclei with an area of at least 17.1 µm² - 50% of the equatorial cross-section - were analyzed (Supplementary Fig. S6A, B). We found, that nuclear cross-sectional areas were slightly larger in knockdown embryos, most notably following a LSE (±) KD (Supplementary Fig. S6C; Supplementary Table S5D). This may indicate slight morphological or developmental differences between conditions, however, the estimated knockdown effects were nonetheless essentially unchanged across all cutoffs tested, including no cutoff (Supplementary Fig. S6D; Supplementary Table S5C). Signal at 75% epiboly, the stage used for RT-qPCR measurements throughout this study (Fig. 3E, G; Supplementary Fig. S4E), was too weak to quantify *neurog1* mRNA reliably, so we performed all smFISH experiments at bud stage (10 hpf), a developmental stage where *neurog1* expression is approximately six-fold higher (Supplementary Fig. S3). To exclude reduced KD efficiency, we confirmed the efficient *neurog1* knockdown at the bud stage by RT-qPCR (Supplementary Fig. S5B) before analyzing smFISH data for *neurog1*, LSE (±) and LSE (−). KD conditions (for the LSE (+) KD we unfortunately could not record a sufficiently rich smFISH dataset; see Methods).

**Figure 4.**
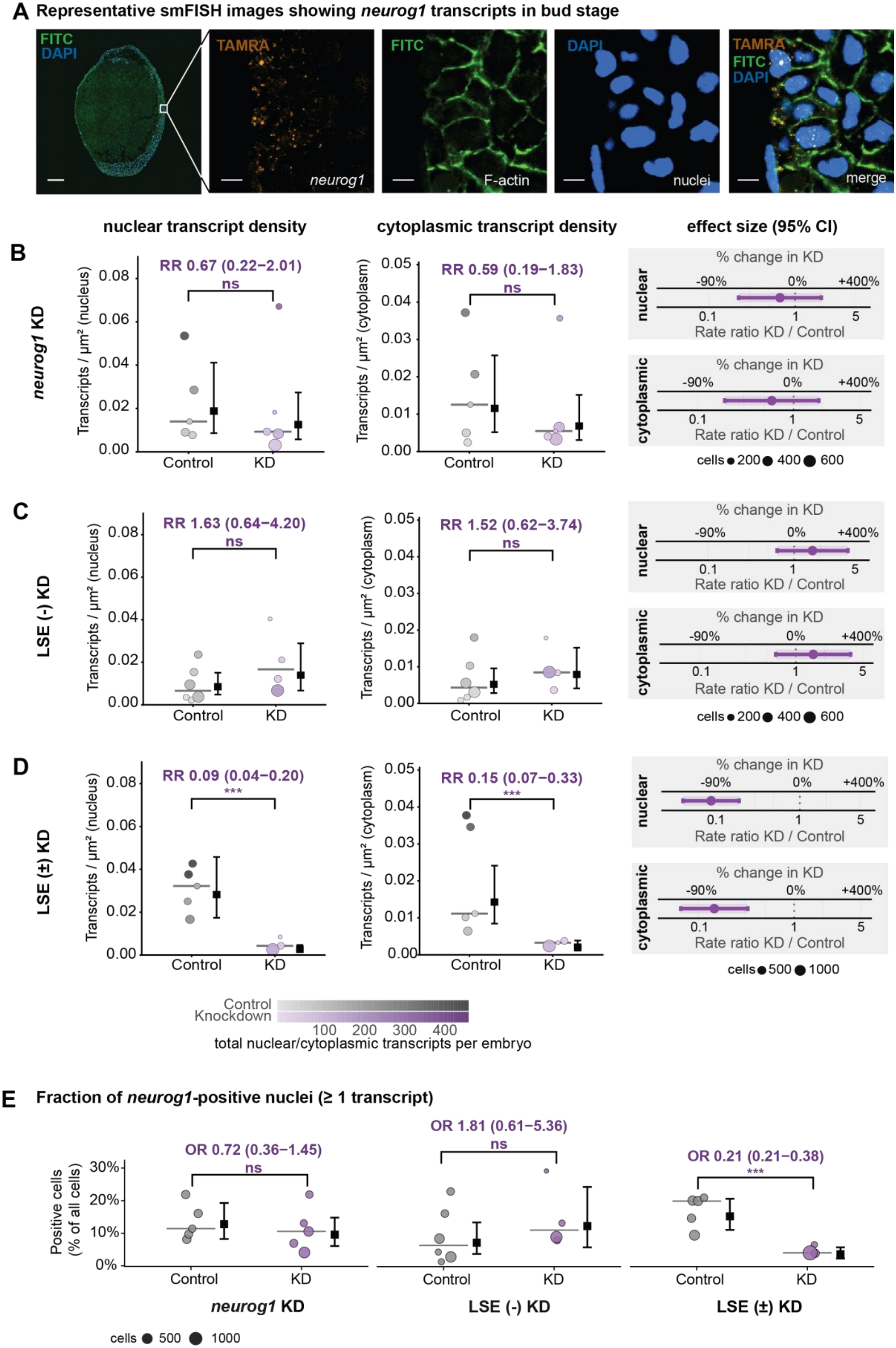
smFISH analysis of *neurog1* transcript density and the fraction of *neurog1*-positive nuclei after knockdown of *neurog1* or LSE transcripts. (A) Representative single-molecule fluorescence in situ hybridization (smFISH) images of *neurog1* transcripts in a section of a bud-stage embryo. Left, overview of the section showing F-actin (FITC-phalloidin, green) and nuclei (DAPI, blue). Transcripts were quantified in all segmented cells of the entire section; no anatomical subregion was selected. The boxed region is enlarged on the right for display purposes only, showing *neurog1* transcripts (TAMRA, orange), F-actin (FITC-phalloidin, green) and nuclei (DAPI, blue) as single channels and as a merged image. Shown is a single optical slice; transcript quantification was performed on the full z-stack, with spots assigned to cell and nuclear masks segmented in the central optical slice (see Methods). Scale bars: 100 µm (overview) and 5 µm (enlargements). **(B–D)** Nuclear (left) and cytoplasmic (middle) *neurog1* transcript density, given as transcripts per µm² of nuclear or cytoplasmic area, at bud stage in control and knockdown (KD) embryos after *neurog1* KD (B; n = 5 control and 5 KD embryos, 2,693 cells), LSE(−) KD (C; n = 6 control and 4 KD embryos, 2,475 cells) and LSE(±) KD (D; n = 5 control and 3 KD embryos, 3,424 cells). Only nuclei with an area of at least 17.1 µm² and sections with at least 7 cells were analyzed, and cells exceeding an upper threshold on total transcripts were removed (see Methods and Supplementary Fig. S6). Each circle is one embryo and gray horizontal bars show the median. Circle size shows the number of cells analyzed per embryo; because cell numbers differ between experiments, a separate size key is given at the lower right of each row. Circle shading shows the total number of transcripts detected per embryo in the compartment plotted (control, gray; KD, purple; key below D). Black squares and error bars show model estimates for a typical embryo with 95% confidence intervals (CIs). These come from a negative binomial generalized linear mixed model (NB GLMM) with log compartment area as an offset and random intercepts for embryo and for section nested within embryo. The bracket labels give the KD/control rate ratio (RR) with its 95% CI and the significance of the Wald test. The panels on the right plot the same RR and 95% CI for the nuclear (top) and cytoplasmic (bottom) compartment on a logarithmic scale (bottom axis), with the matching percentage change on the top axis; the dotted line marks RR = 1 (no change). Within B–D, all panels in a column share the same axis ranges. **(E)** Fraction of *neurog1*-positive nuclei, defined as nuclei with at least one detected transcript and given as a percentage of all analyzed cells, after *neurog1* KD (left), LSE(−) KD (middle) and LSE(±) KD (right). Embryos, cells and filtering criteria are the same as in B–D. Circles, median bars, black squares and error bars are as in B–D, except that circle color indicates only the condition (control, gray; KD, purple) and one size key applies to all three panels. Model estimates come from a binomial GLMM with a logit link and random intercepts for embryo and for section nested within embryo. The bracket labels give the KD/control odds ratio (OR) with its 95% CI and the significance of the Wald test. ns, not significant; ***, p < 0.001. Full statistics are given in Supplementary Table S5A (B–D) and S5B (E, on/off model for nuclear transcripts). Supplementary Table S5B also contains the analysis of transcript amount in positive nuclei, and Supplementary Table S5F gives model diagnostics (DHARMa) for all models.

As a result of targeting RfxCas13d to *neurog1* mRNA directly, both nuclear and cytoplasmic *neurog1* transcript densities fell by 33% and 41%, respectively (nuclear: RR = 0.67, 95% CI 0.22–2.01, p = 0.47; cytoplasmic: RR = 0.59, 95% CI 0.19–1.83, p = 0.36; Fig. 4B; Supplementary Table S5A). Thus, smFISH detected a reduction of *neurog1* transcripts comparable to the ∼40% decrease measured by RT-qPCR after *neurog1* knockdown (Supplementary Fig. S4E), confirming that the smFISH protocol quantitatively reports *neurog1* transcript levels *in vivo*. Because the smFISH protocol is experimentally demanding (Methods), all smFISH experiments reported in this study had to be based on a small number of embryos, which reduces their statistical power.

In contrast to targeting *neurog1* mRNA directly, depletion of the LSE (-) eRNA transcript altered *neurog1* levels in the opposite direction. Nuclear transcript density showed an increase of approximately 1.6-fold (RR = 1.63, 95% CI 0.64–4.20, p = 0.31; Fig. 4C; Supplementary Table S5A), accompanied by a comparable increase in the cytoplasmic *neurog1* pool (RR = 1.52, 95% CI 0.62–3.74, p = 0.36; Fig. 4C). This observed increase of *neurog1* levels following an LSE (-) eRNA KD is consistent with our bulk measurements at 75% epiboly. At this stage we had found *neurog1* expression to be significantly elevated to approximately 1.3-fold of control levels (p = 0.017; Fig. 3E). Thus, two independent experimental techniques, applied at two developmental stages, provide evidence that, surprisingly, a reduction in LSE (−) eRNA levels increases *neurog1* expression.

Last, we simultaneously depleted both LSE transcripts, which resulted in a pronounced and statistically significant effect on *neurog1* transcript levels (Fig. 4D and Supplementary Table S5A). Nuclear *neurog1* transcript density fell to roughly a tenth of control levels (RR = 0.09, 95% CI 0.04–0.20, p < 0.001), with the cytoplasmic pool reduced to a comparable extent (RR = 0.15, 95% CI 0.07–0.33, p < 0.001). These smFISH results somewhat disagree with our RT-qPCR results following an LSE (±) KD, which detected highly variable *neurog1* levels in the presence of a reliable reduction of both eRNA transcripts (Fig. 3G). The observed differences likely reflect the later developmental stage analyzed by smFISH (bud stage vs. 75% epiboly) and the higher spatial resolution of smFISH compared with whole-embryo RT-qPCR.

We next analyzed whether the reduction of *neurog1* levels reflected fewer transcript-positive nuclei, fewer transcripts within positive nuclei, or both, by modeling these two contributions separately (two-part analysis; Fig. 4E, Supplementary Fig. S6E; Supplementary Table S5B). This analysis revealed that the estimated proportion of nuclei with at least one detectable transcript decreased from 15% in controls to 4% after LSE (±) KD (binomial GLMM, odds ratio (OR) = 0.21, 95% CI 0.12–0.38, p < 0.001; Fig. 4E). Transcript density within the nuclei that remained positive was also reduced, by approximately 69% (zero-truncated negative-binomial GLMM, RR = 0.31, 95% CI 0.20–0.47, p < 0.001). The estimate of transcript density in positive nuclei is size-adjusted, that is, it includes nuclear area as an additional covariate; for LSE (±) KD the unadjusted model of transcript density in positive nuclei had a singular fit, but gave a similar result (RR = 0.28, 95% CI 0.19–0.43, Supplementary Fig. S6E).

Taken together, the overall reduction in nuclear *neurog1* transcript density after LSE (±) KD therefore reflects both a lower proportion of transcript-positive nuclei and fewer transcripts in those nuclei that remained positive. Furthermore, the drastic effect of an LSE (±) eRNA knockdown on *neurog1* levels highlights the essentiality of enhancer function for gene expression during development (see Discussion).

## DISCUSSION

Enhancer transcription has been documented extensively, but whether enhancer transcripts themselves contribute to target gene regulation in a living embryo, and whether the two transcripts of a bidirectional enhancer do so differently, has remained untested. Combining a time-resolved csRNA-seq atlas of zebrafish embryogenesis with transcript-specific RfxCas13d depletion at the two loci, we found that enhancer-derived transcripts contribute to the expression of their target genes at two independent loci. At the *neurog1* lateral stripe element (LSE), depletion of both transcripts strongly reduced *neurog1* expression and perturbed Rohon–Beard neuron development, whereas depletion of the minus-strand transcript (LSE (-)) alone did not. Instead it led to an increase in *neurog1* expression. In contrast, depletion of the plus-strand transcript (LSE (+)) produced no significant change. The transcripts from a single enhancer are therefore not necessarily functionally interchangeable. Because RfxCas13d acts on the RNA and leaves the enhancer DNA intact, these effects are attributable to the transcripts, rather than to the element itself.

### Transcript-specific depletion using the RfxCas13d system

We chose RfxCas13d because, unlike approaches that target enhancer DNA (Chan et al., 2025; Chong-Morrison et al., 2023; Thompson et al., 2020; Torbey et al., 2018; Ye et al., 2021), it depletes individual transcripts without altering the genomic sequence or disrupting other functions of the element, such as transcription factor binding. Knockdown efficiency was non-uniform across targets. For *neurog1* we observed a less complete depletion than for *tbxta*, both in transcript reduction and in phenotypic penetrance (Figs. 3,4). Two factors likely contribute to this obervation. First, target transcripts that are expressed later during embryogenesis require sustained RfxCas13d and gRNA activity, while rapid embryonic cell divisions dilute the injected components. And second, transcript abundance itself influences depletion efficiency. The efficiency of an RfxCas13d knockdown in zebrafish embryos therefore not only depends on gRNA properties but also on the expression dynamics and abundance of the target transcript.

Concerns have been raised about collateral RNA degradation by Cas13 systems in eukaryotic cells (Ai et al., 2022; Buchman et al., 2020; Huynh et al., 2020; Y. Li et al., 2023; Shi et al., 2023; Tong et al., 2023). We found no evidence of such activity. A reduction of the abundance of non-targeted transcripts occurred in some experiments (e.g. Fig. 2E), but not systematically across multiple knockdown. Systematic collateral degradation is therefore unlikely to account for these changes, which may instead reflect direct or indirect consequences of target depletion or regulatory interactions between neighbouring transcriptional units.

### Hox-element transcripts reduce *tbxta* expression without a morphological phenotype

The depletion of either Hox element transcript resulted in a pronounced reduction in *tbxta* mRNA, yet neither individual nor simultaneous depletion caused an overt developmental phenotype. In addition, the expression of the mesodermal marker *tbx16* was also found unchanged by whole mount ISH. Ye et al. (2021) reported strongly reduced *tbx16* expression in homozygous Hox element 1 deletion lines. This highlights the discrepancy, which is instructive here: The partial depletion of an abundant transcript is not equivalent to removing the element, which also eliminates transcription factor binding and may also alter the local three-dimensional chromatin organization. A reduction in *tbxta* mRNA of the magnitude we achieved (Fig. 2E-G) therefore appears insufficient to perturb mesoderm formation detectably, which places a lower bound on the dosage sensitivity of this process rather than arguing against a function for the transcripts. Interestingly, studies of other vertebrate *tbxta* (*brachyury)* loci have demonstrated that multiple enhancers can cooperate to maintain robust notochord expression (Kemmler et al., 2023), highlighting the potential contribution of enhancer redundancy to developmental robustness (Kemmler et al., 2023). In addition, *tbxta* function is non-cell-autonomous: transplantation experiments have shown that *tbxta* mutant cells can contribute to tail mesoderm in a wild-type environment (Martin & Kimelman, 2008). Even if transcript depletion reduces *tbxta* expression in a subset of cells, those cells may therefore still participate in normal development, surrounded by neighbors with sufficient *tbxta* function. Depletion of the Hox element 1 transcript produced the strongest reduction in *tbxta* expression and was accompanied by a decrease in the non-targeted Hox element 2 transcript, suggesting functional coupling between the two elements - a possibility we will return to below.

### Strand-dependent effects at the LSE

The *tbxta*-associated elements we examined are predominantly unidirectionally transcribed, whereas the *neurog1* elements, including the LSE, are bidirectional. These configurations have been associated with distinct classes of enhancer-derived transcripts, often termed 1D and 2D eRNAs, which differ in length, polyadenylation and splicing (Lam et al., 2014; Sartorelli & Lauberth, 2020; Wang et al., 2026). The two loci therefore allowed us to compare the depletion of transcripts with different properties.

At the LSE, the three knockdowns did not behave equivalently. Depletion of the more abundant LSE (−) transcript, which is transcribed towards the target gene, significantly increased *neurog1* expression rather than reducing it, whereas depletion of LSE (+) produced highly variable changes with no significant mean effect, as did simultaneous depletion of both transcripts at 75% epiboly. In the smFISH experiments at bud stage, LSE (−) depletion alone again gave a non-significant increase in nuclear *neurog1* transcript density, consistent in direction with the bulk measurement. The LSE (+) knockdown could not be assessed, as too few embryos passed filtering. The pronounced reduction in *neurog1* transcription was observed only after simultaneous depletion of both transcripts. The two transcripts therefore do not contribute equivalently to *neurog1* regulation, although the strong requirement emerges only when both are removed, a pattern compatible with transcripts that act together at the locus while differing in their individual contributions.

The variability of the bulk measurements has a plausible source beyond batch-to-batch differences: expression and phenotype were assayed at different times. Whole-embryo RT-qPCR was performed at 75% epiboly (8 hpf), within the window in which the RB gene regulatory network operates at the neural plate border (70% epiboly to the 2-somite stage; Rossi et al., 2009), whereas RB neurons were scored by *isl1* in situ hybridization at the 6-somite stage (12 hpf), after cell fates have been determined. Changes in *neurog1* expression at 8 hpf therefore need not persist across the specification window or predict the later phenotype. Whole-embryo RT-qPCR also integrates transcription, processing and decay across cell populations where *neurog1*-expression is not guided by the LSE, so changes restricted to a subset of cells may be obscured.

Phenotypically, LSE knockdowns reduced RB neuron numbers unilaterally rather than mosaically, in contrast to the more pronounced loss after direct *neurog1* knockdown. This is consistent with a moderate disturbance of *neurog1*-dependent specification, and with RB fate being sensitive to modest changes in *neurog1* level in either direction. *neurog1* allocates neural plate border progenitors between RB neurons and neural crest, a balance restricted by Delta/Notch signalling (Cornell & Eisen, 2002; Dyer et al., 2014). A related role for *neurog1* in sensory neuron fate determination has been demonstrated in dorsal root ganglion precursors, where loss of *neurog1* shifts differentiation towards a glial fate (McGraw et al., 2008). An irregular spatial arrangement of the remaining *isl1*-positive cells was also frequently observed, which may reflect altered fate allocation, altered positioning, or spatially heterogeneous knockdown efficiency; the present experiments do not distinguish these possibilities.

### Bidirectional enhancers show a stable strand preference

Distinct functions for the two transcripts of a bidirectional enhancer have been reported previously (Refael et al., 2024; M. Yang et al., 2020). Our data indicate that the basis for such differences may be widespread: The stability of strand preference across the time course, in independently prepared libraries, argues that the relative initiation frequency of the two strands is an intrinsic property of each locus rather than a sampling artifact, possibly encoded in its sequence, as proposed for human promoters (Duttke et al., 2019). We cannot formally exclude a contribution of strand-specific differences in mappability or capture efficiency, which would produce a similarly stable asymmetry. At the LSE the two transcripts demonstrably differ in their effect on *neurog1* expression, but a stable strand preference does not by itself establish that the transcripts are functionally distinct at other loci.

### A model for eRNA contribution to the local regulatory state

Taken together, our observations support a model in which enhancer-derived transcripts contribute to the local regulatory state of their enhancer in a strand-dependent manner, rather than acting as stoichiometric activators of the target promoter. The clearest indication is the increase in *neurog1* expression after depletion of LSE (−). Increased target abundance following perturbation of a regulatory input is not without precedent: morpholino-mediated interference with *neurog1* has been reported to increase its own transcript levels, potentially through negative feedback (Jeong et al., 2006), and depletion of an eRNA was shown to upregulate its target at the *Lhb* locus (Refael et al., 2024). Enhancer-derived transcripts may therefore do more than promote target expression; one possibility is that their abundance shapes the local chromatin environment and enhancer–promoter communication.

The decrease of the non-targeted Hox element transcript after depletion of its partner is of interest in this light. Depletion of specific eRNAs has been shown to disrupt enhancer–promoter interactions, implicating these transcripts in the maintenance of local three-dimensional architecture (H. Yang et al., 2020), and non-coding RNAs can contribute directly to long-range regulatory contacts (Sagropoulou et al., 2026). Whether comparable mechanisms operate at the LSE or the Hox elements remains to be established. Our model predicts that strand-specific eRNA depletion alters the recruitment of transcriptional cofactors and enhancer-promoter contacts, which could be tested by ChIP-qPCR and Micro-Capture-C, respectively. If LSE-derived transcripts influence *neurog1*-dependent specification through variability between neighbouring cells rather than through mean transcript abundance, single-cell or spatially resolved analyses will be required to detect it.

### Limitations

A few limitations constrain the interpretation of our data. First, our enhancer catalog rests on deliberately minimal criteria, transcriptional activity together with H3K27ac, so the ∼94,300 loci are best regarded as candidate enhancers. Because we analyzed whole embryos and called TSSs at a fixed read threshold, our dynamics classes describe bulk-level rather than cell-type-specific activation: an element scored as inactive may remain active in a small or shifting population, apparent turnover may partly reflect changes in cell-type composition, and eRNAs from rare cell types fall below threshold, biasing the catalog towards broadly and strongly transcribed enhancers. The threshold also tempers the contrast between the pronounced turnover of enhancer transcription and the largely constitutive behaviour of genic TSSs: because eRNAs are expressed far below mRNA levels, enhancer signal lies closer to the limit of detection, so part of this difference reflects expression level rather than regulatory behaviour. Resolving these cases, and asking whether strand preference varies between cell types, will require csRNA-seq of sorted or otherwise enriched populations.

Second, enhancer target genes cannot be assigned reliably genome-wide. The Hi-C datasets available for zebrafish embryogenesis (Franke et al., 2021; Kaaij et al., 2018) resolve topological domains and large loops, but not individual enhancer–promoter interactions. We therefore compared two proximity-based strategies, assignment to the nearest annotated gene or to the gene with the closest actively used promoter (the nearest obsTSS called at the same timepoint); the latter avoids assigning enhancers to silent genes, the former is independent of expression. Both rely on linear distance alone, whereas enhancers can act across large distances (Lettice et al., 2003), bypass intervening genes (Fulco et al., 2016; Schoenfelder & Fraser, 2019) or act in clusters such as super-enhancers (Hnisz et al., 2013; Whyte et al., 2013). Consistent with this, the closest active promoter was often distant (median ∼20 kb; >100 kb for 12–14% of loci), the two strategies agreed for only ∼70% of loci, and assignments based on the closest active promoter changed between timepoints for 18% of loci, increasingly so with distance. Both also favor constitutively active genes and can be confounded by alternative promoter usage, as exemplified by *neurog1*. In exploratory analyses, changes in enhancer activity were only weakly coupled to changes in the nearest annotated gene (Spearman ρ < 0.1 for log2 fold changes), and the dominant enhancer strand was unrelated to the strand of the assigned gene beyond 5 kb. Given how unstable the assignments are, these analyses are uninformative about the underlying enhancer–target relationship rather than evidence against it. We therefore performed our knockdowns at the *tbxta* and *neurog1* loci, whose targets are established by previous functional studies (Blader et al., 2003; Ye et al., 2021). Systematic target assignment, and a test of strand-specific eRNA contributions beyond individual model loci, will require combining our catalog with higher-resolution conformation data such as promoter-capture Hi-C, Micro-C or HiChIP.

Third, several caveats apply to the knockdowns themselves. RfxCas13d can cleave its target co-transcriptionally as well as after release, so our data cannot distinguish a requirement for the LSE transcripts as molecules from one for the act of their transcription; separating these would require perturbations that block transcription without degrading the transcript, or the reverse. We also cannot state how completely the transcripts were depleted in the cells that matter: whole-embryo RT-qPCR at 75% epiboly indicated a reduction of ∼14–15% per transcript (Fig. 3G), whereas the nuclear *neurog1* reduction measured by smFISH at bud stage was near-complete (Fig. 4D). These measurements differ in stage and spatial resolution and are not directly comparable. Because the LSE transcripts share the spatially restricted domain of *neurog1*, whole-embryo RT-qPCR averages affected cells against a large majority that never transcribe the element and substantially underestimates the local depletion, which for a locally acting transcript is the relevant quantity. As we did not quantify LSE transcripts at bud stage, the depletion achieved at the stage analyzed by smFISH remains unknown. Finally, nuclear and cytoplasmic *neurog1* densities were reduced similarly, which on its own does not localize the effect to transcription. However, this is expected for a chronic perturbation delivered at the one-cell stage: by bud stage the cytoplasmic pool has approached a new steady state set by the reduced synthesis rate, and a nuclear-specific deficit would be diagnostic only for acute depletion. Separating an effect on synthesis from one on stability will require direct measurements of nascent transcription, such as intronic probes or metabolic labelling, together with a determination of *neurog1* mRNA half-life.

### Conclusion

Enhancer usage is highly dynamic during zebrafish development, and enhancer-derived transcripts contribute to gene regulation *in vivo*. RfxCas13d provides a versatile means of depleting individual enhancer transcripts across targets of differing abundance, and such depletion can produce loss-of-function phenotypes - though not at every target. This suggests that the consequences depend on transcript abundance, developmental timing and the regulatory context of the element. Context may matter at a finer scale as well: the same sense-strand eRNAs have been shown to support basal target expression while mediating estrogen-induced repression (M. Yang et al., 2020). Thus, eRNA function need not be fixed but can depend on the surrounding regulatory environment. Our study extends the experimental toolbox for interrogating enhancer RNA function and provides a framework for dissecting the contribution of enhancer-derived transcripts to gene regulation in a living vertebrate organism.

## DATA AVAILABILITY

All sequencing data generated in this study have been deposited in the NCBI Gene Expression Omnibus (GEO) database under accession code *(accession code pending)*. The raw imaging data (smFISH experiments) underlying the results presented in this study, are available from the corresponding author upon reasonable request.

## CODE AVAILABILITY

Code for the adapted version of TSSCall is available at GitHub under https://github.com/kuhnlab-bayreuth/TSSCall_float. Shell and R-Scripts for the analysis of csRNA Seq data are available from the corresponding author upon request. The scripts used for data processing and analysis of smFISH data, are available from the corresponding author upon reasonable request.

## ACKNOWLEDGEMENT

We thank Stefan Schuster for providing access to the zebrafish facility and for sharing zebrafish and laboratory resources. We thank Janet Wackenreuter for conducting preliminary experiments. We thank Peter Machnik for preparing the injection needles. We thank Lisa Hülsman for statistical support and Andreas Möglich and Miguel A. Moreno-Mateos for providing plasmids. We thank Nadine Vastenhouw for sharing her smFISH protocol and Maciej Kerlin for his practical advice. We thank Mathieu Preussner (Lecaudey Laboratory, University of Frankfurt, Germany) for practical advice on phalloidin staining.

Claude Opus 5.5 (Anthropic) was used for minor language editing and to assist in writing and revising R scripts for statistical analysis. There, the authors defined the statistical approach and model specifications, reviewed, tested and ran all code, and validated outputs by checking summary statistics manually against the raw data.

## AUTHOR CONTRIBUTION

S.K., C.-D.K. and G.B. conceived and designed the study. S.K. performed all experiments except smFISH, carried out the statistical analysis of the qPCR and smFISH data and prepared all figures. A.P. performed csRNA-seq analysis and all associated statistics. J.S. established the smFISH pipeline and performed all smFISH experiments and imaging, with microscopy support from J.L.V. P.W.-R. performed preliminary experiments and helped establishing the Rfx-Cas13d system. E.A.C.-A. supervised and advised on smFISH microscopy, G.B. supervised the zebrafish experiments. C.-D.K. supervised the project and acquired funding. S.K. and C.-D.K. wrote the manuscript, with contributions from A.P. and J.S. All authors read and approved the final manuscript.

## SUPPLEMENTARY DATA

Supplementary Data (Supplementary Methods, Supplementary Figures S1-S6 and Supplementary Tables S1-S5) are available with this article.

## FUNDING

This study was primarily funded by the German Research Foundation (DFG), Grants KU 3514/6-1 and KU 3514/3-1 to C.-D.K. C.-D.K. also acknowledges support from the Heisenberg Program of the DFG (KU 3514/4-1), and by the University of Bayreuth. G.B. acknowledges support from the DFG (BE 1902/8-1).

## CONFLICT OF INTEREST

The authors declare no conflicts of interest.

## Notes

### Competing Interest Statement

The authors have declared no competing interest.

