## Supplementary_Data for "Strand-specific Cas13 knockdown reveals regulatory roles of enhancer RNA transcripts in zebrafish development"

[*] To whom correspondence should be addressed: claus.kuhn@uni-bayreuth.de


#### Supplementary Information


Supplementary Methods

Supplementary Figures (Supplementary Figures S1-S6)

Supplementary Tables (Supplementary Table S1-S5)

### SUPPLEMENTARY METHODS

#### Detailed csRNA-seq library preparation

##### RNA extraction

Total RNA was extracted from zebrafish embryos using peqGOLD TriFast™ according to (Green & Sambrook, 2020). All centrifugation steps were performed at 4°C using a Sorvall™ RC 6 Plus Centrifuge (Thermo Scientific™) equipped with a Sorvall™ SS-34 fixed-angle rotor. All embryos belonging to each biological replicate were processed together. Embryos were homogenized in peqGOLD TriFast™ using a Potter-Elvehjem tissue grinder with a PTFE pestle. The homogenate was divided between two 30 mL centrifuge tubes (Corex No. 8445) and incubated for 5 min at room temperature (RT) to allow complete dissociation of nucleoprotein complexes. Chloroform (200 µL per 1 mL TriFast™) was added, and samples were mixed vigorously and incubated for another 3 min at RT.

Phase separation was performed by centrifugation for 15 min at 12,000 × g. The upper aqueous phase containing RNA was carefully transferred in equal portions into two new 15 mL centrifuge tubes (Corex No. 8441). RNA was precipitated by adding 0.5 mL ice-cold isopropanol per milliliter of initially used TriFast™ and 1 µL of glycogen (20 mg/mL) as a co-precipitating carrier. Samples were mixed vigorously, incubated for 10 min at RT and centrifuged for 10 min at 12,000 × g. The supernatant was discarded, and the RNA pellets were washed with approximately 7 mL of ice-cold 75% ethanol. Following centrifugation at 7,500 × g, the supernatant was removed, and the pellets were briefly air-dried to remove residual ethanol. RNA was resuspended in 100 µL DEPC-treated water.

RNA concentration was initially measured at a 1:10 dilution. For subsequent UREA-PAGE, the remaining sample was mixed 1:1 with 2× formamide loading dye without Xylene Cyanole and stored at −80°C until further processing. RNA concentration was determined using a Qubit 3.0 Fluorometer with the Qubit RNA High Sensitivity Assay Kit (Q32852, Invitrogen). RNA integrity was assessed using the Agilent 5200 Fragment Analyzer System with the DNF-471 RNA Kit (15 nt, Agilent Technologies).

##### Enrichment of short RNA species by UREA-PAGE

Short RNAs and nascent RNA transcripts were enriched by denaturing urea-polyacrylamide gel electrophoresis (UREA-PAGE). Gels were prepared using Mini-PROTEAN Spacer Plates with 1.0 mm integrated spacers (#1653311) and Mini-PROTEAN Short Plates (#1653308) (Bio-Rad). Electrophoresis was performed using a Mini-PROTEAN Vertical Electrophoresis System and a PowerPac Universal Power Supply (Bio-Rad). Gels were prepared one day before electrophoresis and stored overnight at RT in a humid chamber. For two 1 mm gels, a 15% UREA-PAGE gel solution was prepared using 8.4 mL ROTIPHORESE Sequencing Gel

Concentrate (25%, 19:1), 4.2 mL ROTIPHORESE Sequencing Gel Diluent (50%, w/v, 8.3 M urea), 1.4 mL ROTIPHORESE Sequencing Gel Buffer Concentrate (50%, w/v, 8.3 M urea in 10× TBE), 112 µL 10% ammonium persulfate (APS) and 5.6 µL TEMED. Previously frozen RNA samples were thawed on ice. Gels were pre-run for 20 min at 200 V using 1× TBE as running buffer. During the pre-run, RNA samples and the RNA ladder were denatured for 3 min at 75°C using a ThermoMixer C (Eppendorf) and immediately chilled on ice. The ladder consisted of IDT 20/100 DNA Ladder (#51-05-15-02, Integrated DNA Technologies) and RiboRuler Low Range RNA Ladder (#SM1833, Thermo Scientific), covering a size range of 20–1000 nt. Between 20 and 30 µg of total RNA were loaded per lane, depending on the library. Gel wells were thoroughly rinsed before loading to remove accumulated urea. Electrophoresis was performed at 200 V for approximately 45 min or until the bromophenol blue band had migrated more than two-thirds of the gel. Following electrophoresis, gels were stained with SYBR Gold for 15 min on a WiseMix Rocking Shaker RK-2D (witeg), washed once with running buffer and transferred to plastic wrap for imaging using a BIO View Transilluminator (biostep GmbH). RNA fragments between 20 and 70 nt were excised under UV illumination using a UV transilluminator (Konrad Benda Laborgeräte) and disposable scalpels (B. Braun), excluding the more abundant tRNA and rRNA species. RNA was recovered from the excised gel fragments using the crush-and-soak method. For this purpose, 0.5 mL PCR tubes were perforated four times using a Sterican No. 14 cannula (G 23 × 1¼", B. Braun) and placed inside 1.5 mL LoBind tubes. Two gel pieces were transferred into each perforated tube and centrifuged for 3 min at maximum speed to crush the gel. Remaining gel pieces were cut into smaller fragments and transferred into the PCR tubes. Subsequently, 400 µL gel elution buffer (20 mM Tris-HCl, pH 7.5, 0.25 M sodium acetate, 1 mM EDTA and 0.25% SDS in DEPC-treated water), adapted from Nilsen (2013), was added. Gel elution was performed for 3–3.5 h at 23°C with agitation at 500 rpm in the dark to minimize UV exposure. The resulting gel slurry was transferred using cut 1000 µL filter tips into Spin-X centrifuge tube filters with 0.45 µm nylon membranes (Corning) and centrifuged for 2 min at 1,000 × g. The filtered RNA samples were transferred into fresh 1.5 mL LoBind tubes and precipitated overnight at −80°C using two volumes of 100% ethanol and 1 µL glycogen (20 mg/mL).

#### 5′-cap enrichment

To enrich for capped RNA species, RNA samples were first treated with Terminator 5′-phosphate-dependent exonuclease (Lucigen, #TER51020), which degrades RNA molecules carrying 5′-monophosphate ends. Before treatment, samples were pelleted by centrifugation for 30 min at maximum speed, washed with 1 mL ice-cold 75% ethanol and centrifuged for another 5 min. Residual ethanol was removed by brief air-drying, and RNA pellets were resuspended in DEPC-treated water. RNA concentration was determined using the Qubit RNA

High Sensitivity Assay Kit, and fragment-size distribution was assessed using the Agilent 5200 Fragment Analyzer System with the DNF-470 Small RNA Kit (Agilent Technologies). For each Terminator reaction, 3 µL RNA sample was combined with 5 µL reaction master mix containing 2 µL 10× Thermopol Buffer, 0.25 µL RNasin (40 U/µL), 1 µL Terminator Exonuclease (1 U/µL) and DEPC-treated water to a final master mix volume of 5 µL. Reactions were incubated for 1 h at 30°C to digest 5′-monophosphorylated RNA species. Following Terminator treatment, RNA was subjected to two consecutive dephosphorylation steps using Quick Calf Intestinal Phosphatase (Quick CIP, 5 U/µL, NEB, #M0525) to remove residual terminal phosphates. For the first reaction, 20 µL of the Terminator-treated sample was supplemented with 30 µL master mix containing 5 µL 10× CutSmart Buffer, 0.75 µL Quick CIP and 24.25 µL DEPC-treated water, resulting in a final reaction volume of 50 µL. The reaction was incubated for 45 min at 37°C, followed by enzyme inactivation for 90 sec at 75°C. Samples were immediately chilled on ice. For the second reaction, an additional mixture containing 8.5 µL DEPC-treated water, 1 µL 10× CutSmart Buffer and 0.5 µL Quick CIP was added to the sample and incubated for another 30 min at 37°C.

#### Phenol-chloroform extraction

Following the two dephosphorylation steps, RNA was purified by phenol-chloroform extraction. Samples were adjusted to a final volume of 200 µL using DEPC-treated water, and an equal volume of ROTI Aqua-P/C/I (#X985.1, Carl Roth) was added. Samples were vortexed for approximately 20 sec and centrifuged for 5 min at maximum speed. The upper aqueous phase was transferred into a fresh LoBind tube. An equal volume of chloroform was added, followed by vortexing for 20 sec. The upper aqueous phase was subsequently transferred into a new reaction tube. RNA was precipitated by adding one-tenth volume of 3 M sodium acetate (NaOAc), 2.5 volumes of 100% ethanol and 1 µL glycogen (20 mg/mL). Samples were stored overnight at −80°C.

#### 5′-decapping

Enriched RNA was subsequently treated with RNA 5′ pyrophosphohydrolase (RppH, 5 U/µL, NEB, #M0356) to remove pyrophosphate groups, including the 5′-terminal m7GpppG cap structure, generating 5′-monophosphorylated RNA suitable for subsequent adapter ligation. RppH was used for all libraries. Before decapping, precipitated RNA samples were pelleted, washed with ethanol and quality-controlled as described for the 5′-cap enrichment procedure. Decapping reactions were prepared by adding a master mix containing 0.8 µL 10× Thermopol Buffer, 0.3 µL RNasin (40 U/µL), 3 µL 50% PEG 8000 and 1 µL RppH (5 U/µL) to the RNA sample. Reactions were incubated for 1.5 h at 37°C. Subsequent library preparation steps were performed without intermediate purification.

#### Adapter ligation and reverse transcription primer hybridization

Illumina-compatible CleanTag adapters, adapted from Shore et al. (2016), were used for library preparation. The adapters were modified to prevent adapter-dimer formation during library preparation. The 5′ RNA adapter contained a barcode and a unique molecular identifier (UMI). Adapter sequences and chemical modifications are provided in Supplementary Table S3E. Following decapping, a 3′ DNA adapter was ligated using truncated T4 RNA ligase 2 KQ (NEB, #M0373). The ligation master mix contained 0.4 µL 10× Ligase Buffer, 0.7 µL RNasin (40 U/µL), 1.6 µL 50% PEG 8000, 0.3 µL 10 µM 3′ DNA adapter and 1 µL T4 RNA Ligase 2 truncated KQ (200 U/µL). The reaction was incubated for 1 h at 22°C. Before the second adapter ligation, the reverse transcription primer (RTP; Supplementary Table S3E) was hybridized to the ligated RNA. This step was performed to prevent adapter-dimer formation by hybridizing the primer to excess unligated 3′ adapter molecules, thereby converting single-stranded adapters into double-stranded DNA molecules that are not substrates for T4 RNA ligase 1. For hybridization, 1 µL of 2.5 µM RTP was added, followed by incubation for 2 min at 75°C, 30 min at 37°C and 15 min at 25°C. Before use, adapters were denatured for 2 min at 75°C, immediately chilled on ice and used within 15 min to minimize the formation of secondary structures. The 5′ RNA adapter containing the barcode and UMI was subsequently ligated using T4 RNA ligase 1 (NEB, #M0204). The ligation master mix contained 0.5 µL 10× Ligase Buffer, 0.4 µL 10 mM ATP, 1.8 µL 50% PEG 8000, 0.3 µL 10 µM 5′ RNA adapter and 1 µL T4 RNA ligase 1 (10 U/µL). The reaction was incubated for 1.5 h at 25°C.

#### Reverse transcription and PCR amplification

Adapter-ligated RNA was reverse-transcribed into cDNA using SuperScript IV reverse transcriptase (200 U/µL, Invitrogen, #18090010). The reverse transcription master mix contained 1 µL 5× SuperScript IV Buffer, 1 µL 10 mM dNTPs, 1.1 µL DTT (100 mM), 0.75 µL SuperScript IV and 1.4 µL DEPC-treated water, resulting in a total master mix volume of 5.25 µL. The complete preceding reaction (17 µL) was combined with the master mix, resulting in a final reverse transcription reaction volume of 22.25 µL. Reverse transcription was performed for 10 min at 50°C, followed by 10 min at 80°C. The complete reverse transcription reaction was used directly for PCR without intermediate purification or concentration measurement. PCR amplification was performed using Phusion High-Fidelity DNA Polymerase (2 U/µL, NEB, #M0530). The PCR master mix contained 10 µL 5× HF Buffer, 1 µL 10 mM dNTPs, 2.5 µL 10 µM RP1 primer, 2.5 µL 10 µM RPI primer, 0.5 µL Phusion DNA Polymerase and 20.25 µL DEPC-treated water, resulting in a master mix volume of 27.75 µL. The complete reverse transcription reaction (22.25 µL) was combined with the PCR master mix, resulting in a final PCR volume of 50 µL. Reverse transcription and PCR primer sequences are provided in Supplementary Table S3E. Primers were derived from the Illumina TruSeq Small RNA Sample

Preparation Kit. PCR was performed using a peqSTAR Thermocycler (PEQLAB Biotechnologie GmbH) for 12–15 cycles. The cycling program consisted of an initial denaturation at 98°C for 30 sec, followed by 12–15 cycles of denaturation at 98°C for 10 sec, annealing at 72°C for 20 sec and elongation at 72°C for 30 sec. A final extension was performed at 72°C for 7 min, followed by a hold at 4°C.

#### Purification of amplified libraries using AMPure XP beads

Amplified double-stranded cDNA libraries were purified using AMPure XP beads (Beckman Coulter). A bead-to-sample ratio of 1.5:1 was used to remove DNA fragments shorter than 100 bp, including residual PCR primers. Beads were thoroughly mixed by vortexing before addition to the samples. After mixing, samples were incubated for 10 min at RT and subsequently placed on a DynaMag-2 magnetic rack (Thermo Scientific). Once the supernatant had cleared, it was discarded, and the beads were washed twice with 200 µL freshly prepared 80% ethanol. During washing, tubes were flipped three to four times to ensure efficient washing. Residual ethanol was removed by brief air-drying, and the purified DNA was eluted in 15 µL DEPC-treated water. Library concentration was determined using the Qubit dsDNA High Sensitivity Assay Kit (Q32851, Invitrogen), and fragment-size distribution was assessed using the Agilent 5200 Fragment Analyzer System with the DNF-477 HS Small Fragment dsDNA Kit (Agilent Technologies). Purified libraries were stored at −80°C until final size selection.

#### Final size selection by UREA-PAGE

Following quality control, a second size-selection step was performed using 6% UREA-PAGE to remove residual primers, free adapters and adapter dimers. Gels were prepared one day before electrophoresis and stored overnight at 4°C. Electrophoresis was performed using a Hoefer SE400 Air-Cooled Vertical Electrophoresis Unit (Hoefer) with a gel size of 16 × 18 cm and a thickness of 0.75 mm. For one 0.75 mm gel, the 6% UREA-PAGE gel solution was prepared using 4.8 mL ROTIPHORESE Sequencing Gel Concentrate (25%, 19:1), 13.2 mL ROTIPHORESE Sequencing Gel Diluent (50%, w/v, 8.3 M urea), 2 mL ROTIPHORESE Sequencing Gel Buffer Concentrate (50%, w/v, 8.3 M urea in 10× TBE), 160 µL 10% APS and 8 µL TEMED. Before loading, DNA samples were thawed on ice and mixed with 6× Orange DNA Loading Dye and DEPC-treated water. Additionally, 1 µL ROTIPHORESE Sequencing Gel Diluent (50%, w/v, 8.3 M urea) was added to facilitate sample loading. Gels were pre-run for 15 min at 80 V in 1× TBE running buffer. Electrophoresis was initiated at 80 V for 15 min, followed by 2.5 h at 180 V. An O'RangeRuler 20 bp DNA Ladder was used as a size reference. Library fragments of approximately 153–202 bp were excised under UV illumination. DNA was recovered by overnight elution at RT with agitation at 900 rpm in 200 µL gel elution buffer containing 0.5 M LiCl, 0.1% SDS, 5 mM EDTA and 10 mM Tris-HCl, pH 7.5. Following elution, samples were filtered and purified using the same procedure as described for the initial UREA-PAGE recovery, including ethanol precipitation with two volumes of 100% ethanol and 1 µL glycogen (20 mg/mL). Final library quality and fragment-size distribution were assessed using the Agilent 5200 Fragment Analyzer System before sequencing.

#### RfxCas13d protein expression and purification

The RfxCas13d coding sequence was obtained from pT119_pET_28b_CasRx_CodonOpt (A. Möglich Lab) and subcloned into a pET28M expression vector containing a C-terminal $His_6$ tag with two SV40 nuclear localization sequences (NLSs), positioned at the N- and C-termini of RfxCas13d, respectively. The modified plasmid was transformed into *Escherichia coli* Rosetta cells, and protein expression was induced with 0.5 mM IPTG at an $OD_{600}$ of 0.6–0.8. Cells were incubated for an additional 3 h at 37°C, harvested by centrifugation and resuspended in lysis buffer containing 50 mM HEPES-KOH (pH 7.5), 500 mM KCl, 10% (v/v) glycerol, 10 mM imidazole and 1 mM DTT, supplemented with protease inhibitors. Cell suspensions were snap-frozen in liquid nitrogen and stored at −80°C until further processing. After thawing, samples were adjusted with lysis buffer, treated with lysozyme and sonicated using six cycles of 30 s pulse-on and 30 s pulse-off. Lysates were clarified by centrifugation at 10,000 rpm for 35 min at 4°C. The resulting supernatants were incubated with equilibrated Ni-NTA resin (QIAGEN) for 1 h on a roller shaker. The resin was subsequently washed with 20 column volumes (CV) of lysis buffer, followed by 5 CV of high-salt lysis buffer containing 50 mM HEPES-KOH (pH 7.5), 1 M KCl, 10% (v/v) glycerol, 10 mM imidazole and 1 mM DTT, and a final wash with 10 CV of lysis buffer. Bound protein was eluted with 20 CV of elution buffer containing 50 mM HEPES-KOH (pH 7.5), 500 mM KCl, 10% (v/v) glycerol, 500 mM imidazole and 1 mM DTT. The eluted protein was adjusted to a final salt concentration of 100 mM by dilution with dilution buffer (50 mM Tris-HCl, pH 7.5, 2 mM DTT) and high-salt chromatography buffer (50 mM Tris-HCl, pH 7.5, 2 M KCl, 2 mM DTT). After filtration through a 0.2 µm filter, the protein was further purified by cation-exchange chromatography using a RESOURCE™ S column (6 mL; Cytiva). The column was equilibrated with 5% high-salt chromatography buffer (buffer B), and the sample was loaded at a flow rate of 1 mL/min. Following a column wash with 5% buffer B for 3 column volumes (CV), bound protein was eluted using a linear gradient from 5% to 40% buffer B over 10 CV at a system flow rate of 2 mL/min. Fractions containing purified protein were pooled, snap-frozen in liquid nitrogen and stored as single-use aliquots until use.

#### Detailed smFISH image processing and quantification

The image-processing workflow consisted of three parallel steps: transcript detection, nuclear segmentation and cell segmentation. The resulting segmentation masks and transcript coordinates were subsequently combined for nucleus–cell matching and assignment of individual RNA spots (Supplementary Figure S5).

##### Transcript detection

Images were subjected to Gaussian background removal using bigfish.stack.remove_background_gaussian with $\sigma = 5$. This parameter was selected to exceed the expected lateral spot radius of approximately 2.2 pixels, with the aim of reducing slowly varying background while preserving diffraction-limited RNA signals. For each image, an elbow plot was generated to determine the spot-detection intensity threshold individually. The threshold was selected at the elbow of the curve, where the decrease in the number of detected spots began to level off, providing an empirical criterion for distinguishing candidate RNA spots from background noise.

In smFISH, multiple fluorescently labelled probes hybridize to a single target transcript, producing a diffraction-limited fluorescent spot. The expected dimensions of individual transcript spots were estimated based on the optical properties of the imaging system to define the spatial scale for spot detection (Cole et al., 2011). The lateral and axial spot radii were calculated as follows:

$$r_{xy} = (0.61 \times \lambda) / NA \quad \textbf{(lateral radius)}$$

$$r_z = 0.88 \times \lambda / (\eta - \sqrt{(\eta^2 - NA^2)}) \quad \textbf{(axial radius)}$$

where (\lambda) is the emission wavelength (580 nm), (NA) is the numerical aperture (1.42), and (\eta) is the refractive index of the immersion medium (1.515). The resulting theoretical spot radii were 249 nm laterally and 517 nm axially, corresponding to a z-y-x spot-radius parameter of (517, 249, 249) nm. Candidate RNA spots were detected using bigfish.detection.detect_spots, which enhances spot-like structures using a Laplacian-of-Gaussian filter, identifies local intensity maxima using a multidimensional maximum filter, and retains candidates exceeding the specified intensity threshold. Potential duplicate coordinates were removed. To improve the detection of closely spaced transcripts in dense and bright regions, bigfish.detection.decompose_dense was subsequently applied to the background-corrected images and initially detected spot coordinates. After testing different parameter settings, the default parameters were retained because they provided the best results for the images analyzed. These parameters were $\alpha = 0.5$, defining the reference spot intensity using the median intensity; $\beta = 1$, the multiplier applied to the intensity threshold for identifying dense regions; and $\gamma = 5$, controlling the scale of the Gaussian filter used for background estimation during decomposition. This procedure estimates the number and positions of individual transcripts in regions where conventional local-maximum detection may underestimate spot numbers.

#### Cell and nuclear segmentation

Cell and nuclear segmentation was performed in 2D using the central z-slice of each image stack as an approximation of cell and nuclear outlines. Cell segmentation was performed for all sections using Cellpose (version 3.1.1.3;Stringer et al., 2021) with the pretrained Cyto3 model and a diameter parameter of 80 pixels. Nuclear segmentation was performed with the pretrained Cyto3/nuclei model using a diameter parameter of 55 pixels. All segmentation masks were visually inspected. For sections in which nuclear segmentation produced false-positive nuclei, a custom model was trained on manually annotated nuclear images, using the Cyto3 model as the starting model, and these sections were re-segmented with this model using a diameter parameter of 55 pixels. All other sections were analyzed with the pretrained model.

#### Image processing software

Fiji/ImageJ (version 1.54p; Schneider et al., 2012) was used to separate the DAPI, FITC, and TAMRA channels (nuclei, phalloidin stain, and smFISH probes, respectively) and extract the central z-slice from each image stack for segmentation. Transcript detection and assignment of RNA spots to individual cells and nuclei were performed using the Big-FISH Python package (version 0.6.2) within the FISH-quant v2 analysis workflow (Imbert et al., 2022; Python 3.8). Cell and nuclear segmentation was performed using Cellpose (version 3.1.1.3; Stringer et al., 2021). The custom nuclear segmentation model was trained using the Cellpose graphical user interface (version 3.1.1.3) and subsequently integrated into the Python-based analysis pipeline.

#### Detailed smFISH image analysis and data processing

Image analysis was performed using the FISH-quant v2 pipeline (Imbert et al., 2022), followed by further processing and statistical analysis using a custom-adapted R script. For each experiment, the resulting cell-level measurements were exported as individual CSV files. Each file represented one imaged section or slice from an embryo. Files were assigned to the respective embryo and experimental condition based on their file names. The embryo was considered the biological unit of replication, and measurements from multiple files belonging to the same embryo were retained as individual observations while accounting for their hierarchical structure in the statistical models. The analysis included three knockdown experiments: *neurog1* KD, LSE (±) KD and LSE (−) KD. The LSE (+) KD experiment was excluded from the analysis because of insufficient data. Files that could not be read or lacked required measurement columns were excluded. No additional files were manually excluded. Cells with missing or non-finite nuclear or cell-area measurements were removed.

#### Nuclear-area filtering and cutoff validation

To reduce potential bias arising from incomplete nuclear cross-sections in the 15 µm cryosections, a minimum nuclear-area cutoff was applied before quantifying nuclear transcript density (Supplementary Figure S6). The expected equatorial cross-sectional area of a nucleus was estimated assuming spherical geometry, using a radius of 3.3 µm derived from a measured nuclear z-height of 6.6 µm. This yielded an estimated equatorial area of approximately 34.2 $µm^2$. Nuclear areas were converted from $pixels^2$ to $µm^2$ using a pixel size of 0.112 µm per pixel. Four candidate thresholds, corresponding to 40%, 50%, 60% and 70% of the estimated equatorial nuclear area, were evaluated. To test whether the choice of cutoff affected the results, the primary model was refitted without a cutoff, at each candidate threshold and at the data-driven cutoff described below. All other filters, including the upper threshold on total transcripts per cell, were kept at the values of the primary analysis (Supplementary Figure S6D; Supplementary Table S5C). The primary analysis used a pre-specified threshold of 50% (approximately 17.1 $µm^2$), which was applied to all segmented cells, irrespective of whether transcripts were detected, and to all experiments and conditions alike.

The suitability of the selected cutoff was additionally assessed using a data-driven approach. To keep this assessment independent of the experimental condition, control and knockdown cells of all three experiments were pooled. Nuclei with an area of at least 70% of the estimated equatorial area (approximately 23.9 $µm^2$) were used as the reference group, representing nuclei most likely to be completely captured in the section. Nuclear transcript density was compared between this reference group and progressively smaller nuclear-area classes using negative binomial generalized linear mixed-effects models. Nuclear transcript counts were modeled as a function of nuclear-area class, with the logarithm of nuclear area included as an offset and embryo included as a random intercept. Nuclear-area classes were defined using 2 $µm^2$ intervals. For each nuclear-area class, the estimated transcript rate was expressed relative to the reference group, together with its 95% confidence interval. Starting from the reference group, the analysis proceeded toward smaller nuclear areas. A class was considered consistent with the reference if its 95% confidence interval included a rate ratio of 1. The procedure stopped at the first class that differed from the reference, an empty class, or a class containing fewer than 20 cells or fewer than five embryos. The lower boundary of the last class consistent with the reference was recorded as the data-driven cutoff (Supplementary Table S5E). This analysis served as an additional validation of the pre-specified cutoff; the data-driven cutoff was not used for the primary analysis. Finally, to test whether the cutoff removed a different proportion of nuclei in control and knockdown embryos, the removal of each nucleus (yes/no) was modeled with a binomial GLMM including experimental condition as a fixed effect and random intercepts for embryo and for section nested within embryo; results are reported as odds ratios with 95% Wald confidence intervals (Supplementary Figure S6C; Supplementary Table S5D).

#### Cell filtering and upper transcript-count threshold

Following nuclear-area filtering, cells were retained only if their total cell area exceeded their nuclear area, ensuring a positive cytoplasmic area for subsequent analysis. Cytoplasmic area was calculated by subtracting nuclear area from total cell area. To limit the influence of cells with exceptionally high numbers of detected RNA molecules, an upper threshold was applied to the total number of *neurog1* transcripts per cell (nuclear and cytoplasmic transcripts combined). For each experiment, the threshold was calculated from expressing control cells (at least one detected transcript) as the median plus four times the median absolute deviation (MAD) of log-transformed total transcript counts, using log(1 + transcript count). The resulting threshold was back-transformed to the original transcript-count scale. Cells exceeding this threshold were excluded from both control and knockdown groups. At least 20 expressing control cells were required to calculate the threshold. The threshold was determined separately for each experiment at the primary nuclear-area cutoff and subsequently kept constant during the sensitivity analyses using alternative nuclear-area thresholds. After application of the filters and transcript-count threshold, files containing fewer than seven cells were excluded from the analysis. The resulting cell-level dataset was used for the primary nuclear and cytoplasmic transcript-density analyses. The same set of retained cells was used for both analyses.

#### Statistical analysis of nuclear and cytoplasmic transcript density

Nuclear transcript density was analyzed separately for each knockdown experiment using negative-binomial generalized linear mixed-effects models (GLMMs) implemented in the R package glmmTMB (Brooks et al., 2017). Nuclear transcript counts per cell were used as the response variable, with experimental condition (control or knockdown) included as a fixed effect. The logarithm of nuclear area was included as an offset to account for differences in nuclear size. Random intercepts were included for embryo and imaging file nested within embryo. The models used a negative-binomial distribution with a quadratic mean–variance relationship (NB2). The effect of knockdown was reported as the exponentiated condition coefficient, corresponding to the rate ratio of nuclear transcript density in knockdown relative to control cells. Rate ratios are presented with 95% Wald confidence intervals and p-values from Wald z-tests. Cytoplasmic transcript density was analyzed using the same modelling approach and the same retained cells. Cytoplasmic transcript counts per cell were used as the response variable, with the logarithm of cytoplasmic area included as an offset. Random intercepts were included for embryo and imaging file nested within embryo. The resulting rate ratios represent differences in nuclear or cytoplasmic transcript density between knockdown and control cells, accounting for the respective nuclear or cytoplasmic area. Model fit was assessed using simulated residual diagnostics implemented in the DHARMa package (Hartig et al., 2026). Dispersion, zero inflation and residual uniformity were evaluated for the negative-binomial models. For binomial models, potential associations between scaled residuals and nuclear or cell area were assessed using Spearman's rank correlation. Diagnostic results for all models are provided in Supplementary Table S5F.

#### Two-part analysis of transcript detection and abundance

To further investigate whether knockdown effects were associated with changes in the fraction of cells containing detectable transcripts or with changes in transcript abundance within expressing cells, a pre-specified two-part analysis was performed using the same filtered cell population as in the primary analysis. First, binomial GLMMs (logit link) were used to analyze the fraction of cells containing at least one nuclear transcript and the fraction of cells containing at least one transcript anywhere within the cell. Transcript presence or absence was modelled as a function of experimental condition, with random intercepts for embryo and for section nested within embryo. The effects of knockdown were expressed as odds ratios with 95% Wald confidence intervals. Second, nuclear transcript abundance was analyzed exclusively in cells containing at least one nuclear transcript. A zero-truncated negative-binomial GLMM was fitted, with log nuclear area included as an offset and the same nested random-effects structure as in the primary model. The resulting rate ratio describes the difference in nuclear transcript density between knockdown and control cells among nuclei with detectable transcripts. Together, the two parts decompose the effect estimated in the primary analysis (Fig. 4F, Supplementary Fig. S6G; Supplementary Table S5B). As secondary analyses, size-adjusted models were fitted by including standardized log-transformed nuclear area (models of nuclear transcripts) or cell area (model of transcripts anywhere in the cell) as a covariate. These analyses were used to assess whether differences in nuclear or cell size influenced the estimated knockdown effects (unadjusted and size-adjusted estimates are given side by side in Supplementary Table S5B).

#### Sensitivity analyses and model diagnostics

The robustness of the primary nuclear transcript-density results was assessed by repeating the complete analysis using alternative nuclear-area cutoffs. In addition to the pre-specified cutoff of 50% of the equatorial cross-sectional area, models were fitted without a nuclear-area cutoff, with cutoffs corresponding to 40%, 60% and 70% of this area**,** and with the data-driven cutoff. The upper transcript-count threshold determined at the primary cutoff was kept constant across these analyses. All remaining filtering steps and model specifications were unchanged. Model fit was assessed using simulated quantile residuals generated with the R package DHARMa (250 simulations per model) (Hartig et al., 2026). For the negative-binomial GLMMs analyzing nuclear and cytoplasmic transcript density, dispersion, zero inflation and residual uniformity (Kolmogorov–Smirnov test) were evaluated. For the zero-truncated negative-binomial models, dispersion and residual uniformity were assessed. For the binomial GLMMs, potential associations between scaled residuals and nuclear or cell area were examined using Spearman’s rank correlation. Model diagnostic results are provided in Supplementary Table S5F. Each knockdown was compared with its own Control embryos; no correction for multiple testing across experiments was applied. All statistical analyses were performed in R (Core Team, 2026) using glmmTMB (Brooks et al., 2017) (version 1.1.14), emmeans (Lenth et al., 2026) (version 2.0.4) and DHARMa (Hartig et al., 2026) (version 0.5.0). Statistical tests were two-sided, and p-values below 0.05 were considered statistically significant.

### SUPPLEMENTARY FIGURES

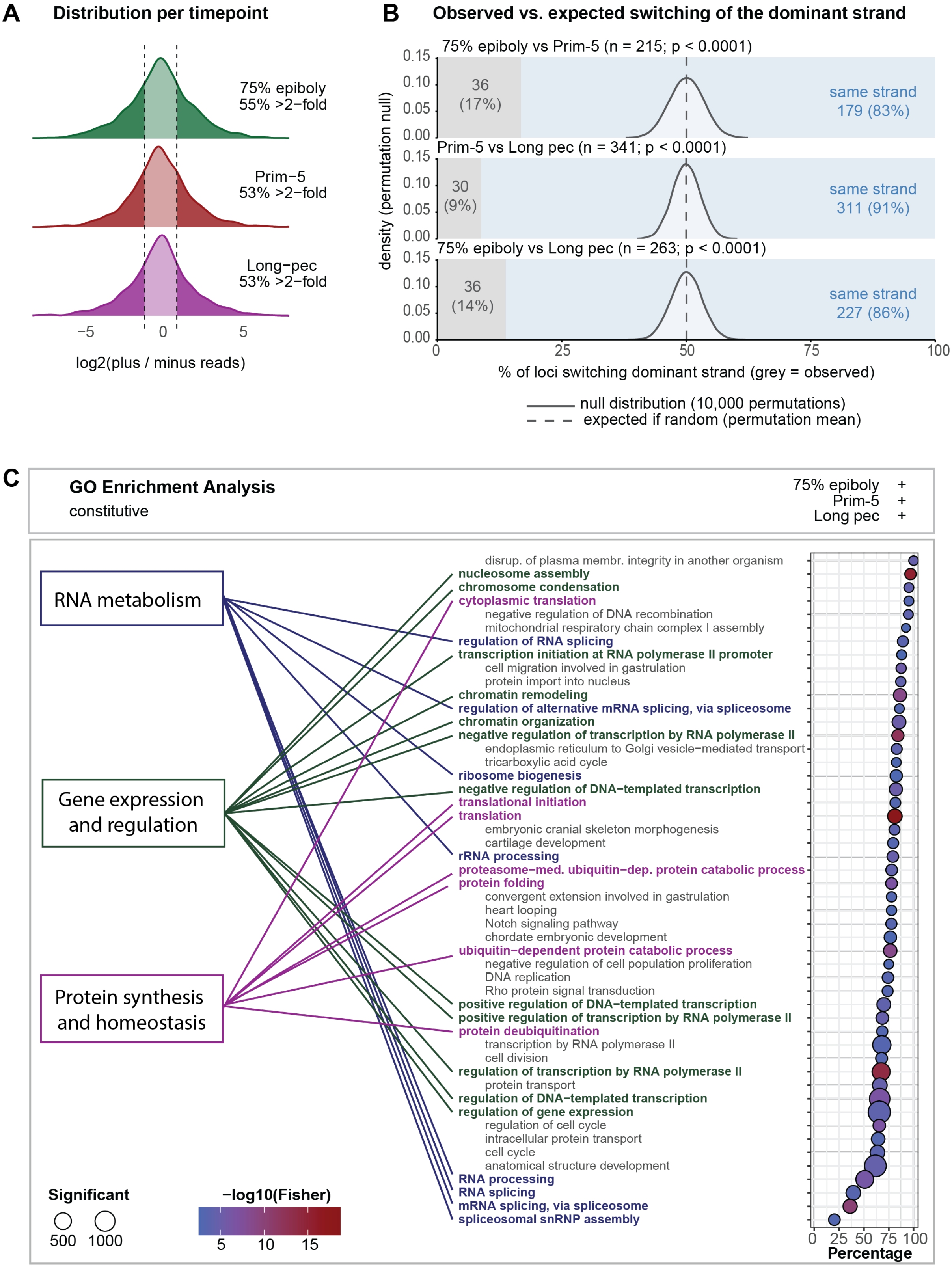

**Supplementary Figure S1. Strand bias of bidirectional enhancer loci and GO enrichment of constitutively active genes. (A)** Distribution of the strand bias (log2 of plus- versus minus-strand reads) of bidirectional enhancer loci at 75% epiboly, Prim-5 and Long pec. Dashed lines indicate a 2-fold bias. The percentage of loci with a more than 2-fold bias is given for each timepoint. **(B)** Observed versus expected switching of the dominant strand between pairs of timepoints. Only loci with a dominant strand (more than 2-fold bias) at both timepoints of a comparison were included (n is given above each panel). Grey area: loci that switched their dominant strand; blue area: loci that kept it (number of loci and percentage). Solid line: null distribution of the percentage of switching loci obtained from 10,000 permutations of the dominant-strand calls of the second timepoint among the loci of the comparison; dashed line: permutation mean (expectation if strand bias were independent between timepoints). p-values are empirical ($p < 0.0001$ for all comparisons). **(C)** GO enrichment analysis (biological process) of genes that are constitutively active at all three timepoints ($n = 12,702$). Terms were grouped into the categories RNA metabolism, gene expression and regulation, and protein synthesis and homeostasis (indicated by colors of the connecting lines). Dot size indicates the number of significant genes, color the −log10 of the Fisher p-value (weight01) and the x-axis the percentage of the annotated genes of a term that were found in the gene set. The most significant terms passing the filtering criteria are shown (see Methods).

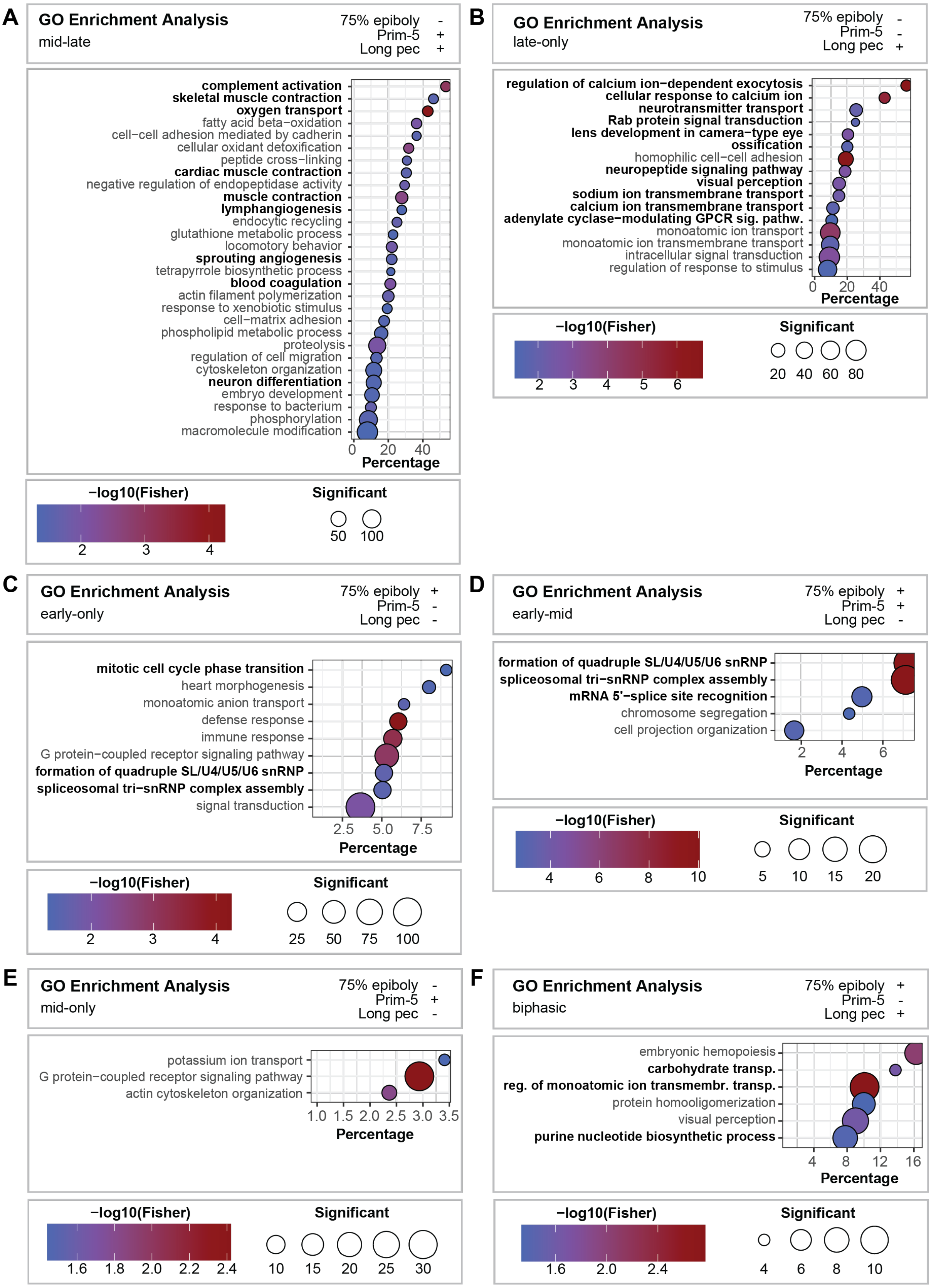

A
GO Enrichment Analysis
mid-late
75% epiboly -
Prim-5 +
Long pec +
complement activation
skeletal muscle contraction
oxygen transport
fatty acid beta−oxidation
cell−cell adhesion mediated by cadherin
cellular oxidant detoxification
peptide cross−linking
cardiac muscle contraction
negative regulation of endopeptidase activity
muscle contraction
lymphangiogenesis
endocytic recycling
glutathione metabolic process
locomotory behavior
sprouting angiogenesis
tetrapyrrole biosynthetic process
blood coagulation
actin filament polymerization
response to xenobiotic stimulus
cell−matrix adhesion
phospholipid metabolic process
proteolysis
regulation of cell migration
cytoskeleton organization
neuron differentiation
embryo development
response to bacterium
phosphorylation
macromolecule modification
0 20 40
Percentage
−log10(Fisher)
2 3 4
Significant
50 100
B
GO Enrichment Analysis
late-only
75% epiboly -
Prim-5 -
Long pec +
regulation of calcium ion−dependent exocytosis
cellular response to calcium ion
neurotransmitter transport
Rab protein signal transduction
lens development in camera−type eye
ossification
homophilic cell−cell adhesion
neuropeptide signaling pathway
visual perception
sodium ion transmembrane transport
calcium ion transmembrane transport
adenylate cyclase−modulating GPCR sig. pathw.
monoatomic ion transport
monoatomic ion transmembrane transport
intracellular signal transduction
regulation of response to stimulus
0 20 40
Percentage
−log10(Fisher)
2 3 4 5 6
Significant
20 40 60 80
C
GO Enrichment Analysis
early-only
75% epiboly +
Prim-5 -
Long pec -
mitotic cell cycle phase transition
heart morphogenesis
monoatomic anion transport
defense response
immune response
G protein−coupled receptor signaling pathway
formation of quadruple SL/U4/U5/U6 snRNP
spliceosomal tri−snRNP complex assembly
signal transduction
2.5 5.0 7.5
Percentage
−log10(Fisher)
2 3 4
Significant
25 50 75 100
D
GO Enrichment Analysis
early-mid
75% epiboly +
Prim-5 +
Long pec -
formation of quadruple SL/U4/U5/U6 snRNP
spliceosomal tri−snRNP complex assembly
mRNA 5'−splice site recognition
chromosome segregation
cell projection organization
2 4 6
Percentage
−log10(Fisher)
4 6 8 10
Significant
5 10 15 20
E
GO Enrichment Analysis
mid-only
75% epiboly -
Prim-5 +
Long pec -
potassium ion transport
G protein−coupled receptor signaling pathway
actin cytoskeleton organization
1.0 1.5 2.0 2.5 3.0 3.5
Percentage
−log10(Fisher)
1.6 1.8 2.0 2.2 2.4
Significant
10 15 20 25 30
F
GO Enrichment Analysis
biphasic
75% epiboly +
Prim-5 -
Long pec +
embryonic hemopoiesis
carbohydrate transp.
reg. of monoatomic ion transmembr. transp.
protein homooligomerization
visual perception
purine nucleotide biosynthetic process
4 8 12 16
Percentage
−log10(Fisher)
1.6 2.0 2.4
Significant
4 6 8 10

**Supplementary Figure S2. GO enrichment of genes in dynamic activity classes.** GO enrichment analysis (biological process) of genes in dynamic activity classes: **(A)** mid-late (n = 2,425), **(B)** late-only (n = 1,854), **(C)** early-only (n = 1,008), **(D)** early-mid (n = 384), **(E)** mid-only (n = 506), **(F)** biphasic (n = 1,182). Bold terms are marking terms connected to developmental milestones for the respective activity timepoints. Dot size indicates the number of significant genes, color the −log10 of the Fisher p-value (weight01) and the x-axis the percentage of the annotated genes of a term that were found in the gene set. Significant terms passing the filtering criteria are shown (see Methods).

**A** **Experimental timeline**

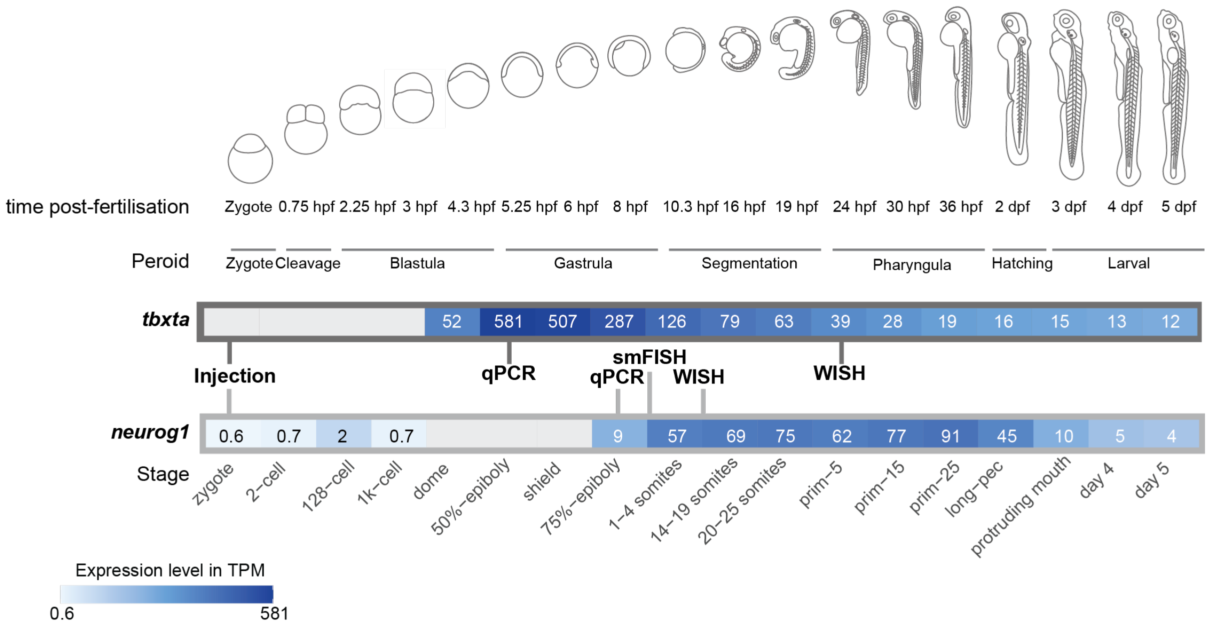



**Supplementary Figure S3. Expression of *tbxta* and *neurog1* during zebrafish embryonic development and experimental timeline.**

**(A)** Overview of *tbxta* and *neurog1* expression during zebrafish embryonic development, showing the corresponding developmental stages and time post-fertilization. Heat maps indicate transcript abundance in transcripts per million (TPM), taken from White et al. (2017); numbers within the heat maps give the expression level at the respective stage, and grey fields indicate stages for which no data were available. Experimental procedures and sampling time points are indicated between the two heat maps, including injection at the one-cell stage, RT-qPCR, smFISH and whole-mount in situ hybridization (WISH). The developmental timeline was redrawn after White et al. (2017).

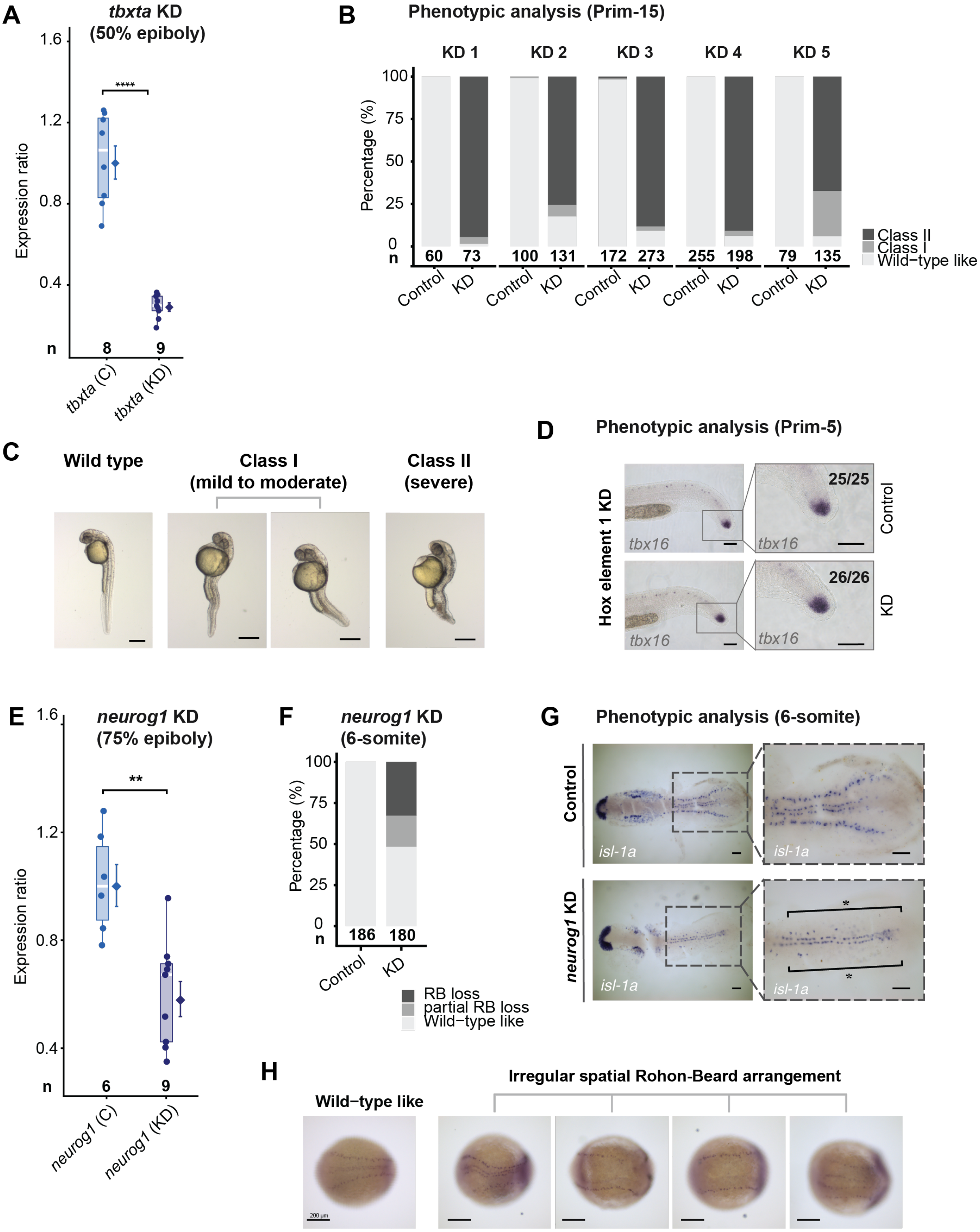

A
tbxta KD
(50% epiboly)
Expression ratio
1.6
1.2
0.8
0.4
****
n
8
9
tbxta (C)
tbxta (KD)

B
Phenotypic analysis (Prim-15)
KD 1
KD 2
KD 3
KD 4
KD 5
Percentage (%)
100
75
50
25
0
n
60
73
100
131
172
273
255
198
79
135
Control
KD
Control
KD
Control
KD
Control
KD
Control
KD
Class II
Class I
Wild−type like

C
Wild type
Class I
(mild to moderate)
Class II
(severe)

D
Phenotypic analysis (Prim-5)
Hox element 1 KD
tbx16
25/25
tbx16
Control
tbx16
26/26
tbx16
KD

E
neurog1 KD
(75% epiboly)
Expression ratio
1.6
1.2
0.8
0.4
**
n
6
9
neurog1 (C)
neurog1 (KD)

F
neurog1 KD
(6-somite)
Percentage (%)
100
75
50
25
0
n
186
180
Control
KD
RB loss
partial RB loss
Wild−type like

G
Phenotypic analysis (6-somite)
Control
isl-1a
isl-1a
neurog1 KD
isl-1a
*
*
isl-1a

H
Wild−type like
Irregular spatial Rohon-Beard arrangement
200 µm

**Supplementary Figure S4. CRISPR–RfxCas13d-mediated knockdown of *tbxta* and *neurog1* recapitulates the characteristic No-Tail phenotype and affects Rohon-Beard neuron development.**

**(A)** Relative *tbxta* mRNA expression following CRISPR–RfxCas13d-mediated knockdown, assessed at 50 % epiboly by RT-qPCR. NLS-RfxCas13d-NLS protein was co-injected at the one-cell stage with three *tbxta*-targeting gRNAs taken from Kushawah et al. (2020); control embryos received the same gRNA set without RfxCas13d protein. Expression ratios were calculated using the Pfaffl method (Pfaffl, 2001). Data are shown as box-and-whisker plots with the median indicated by the white center line, the interquartile range by the box and the minimum and maximum values by the whiskers. Points represent biological replicates and n is given below each box. The diamond and bars to the right of each box indicate the geometric mean ± standard error, calculated on log-transformed expression ratios and back-transformed. Replicates were collected from three independent injection experiments, each consisting of a pool of 15 embryos. Knockdown reduced *tbxta* expression by 71 % (geometric fold change 0.29, 95 % CI 0.23–0.37). Statistical significance was determined by a two-sided Welch's t-test on untransformed values (**** $p < 0.0001$); full statistics are given in Supplementary Table S4A. **(B)** Distribution of the phenotypic classes defined in (C) at the Prim-15 stage following *tbxta* knockdown, shown separately for five independent knockdown experiments (KD 1–KD 5) and their matched controls. The number of embryos scored is given below each bar. **(C)** Representative phenotypes at the Prim-15 stage of embryos injected with NLS-RfxCas13d-NLS protein and *tbxta*-targeting gRNAs, compared with wild-type-like embryos. Class I comprises mild to moderate phenotypes with a shortened and partially malformed tail (two examples shown), whereas Class II represents the severe phenotype, characterised by an extremely shortened tail. Lateral views, anterior to the top. Scale bars, 1000 µm.**(D)** Whole-mount in situ hybridization (WISH) analysis of *tbx16* expression in control and Hox element 1 knockdown embryos at the Prim-5 stage. Representative embryos are shown in lateral view, anterior to the left; magnified views of the tailbud region are shown on the right. $n = 25$ control and $n = 26$ knockdown embryos analyzed. Scale bars, 100 µm; full phenotypic scoring of all WISH experiments is given in Supplementary Fig. S4B. **(E)** Relative *neurog1* expression following CRISPR–RfxCas13d-mediated knockdown, assessed at 75 % epiboly by RT-qPCR. Expression ratios were calculated using the Pfaffl method (Pfaffl, 2001) relative to the control group. Data are shown as box-and-whisker plots with the median indicated by the white center line, the interquartile range by the box and the minimum and maximum values by the whiskers. Points represent biological replicates ($n = 6$ control, $n = 9$ KD), each a pool of 15 or 30 embryos from three independent injection experiments. The diamond and bars to the right of each box indicate the geometric mean ± standard error, calculated on log-transformed expression ratios and back-transformed. Knockdown reduced *neurog1* expression by 42% (geometric fold change 0.58, 95% CI 0.43–0.78). Statistical significance was determined by a two-sided Welch's t-test on untransformed values (** $p < 0.01$); full statistics are given in Supplementary Table S4A. **(F)** Quantification of the phenotypic categories at the 6-somite stage following *neurog1* knockdown, showing the proportion of embryos classified as wild-type-like, partial RB loss or complete RB loss. A total of 186 control and 180 knockdown embryos were scored across two independent experiments. **(G)** Representative WISH images showing *isl1a* expression in control and *neurog1* knockdown embryos at the 6-somite stage. Embryos were fixed, deyolked and flat-mounted, and are shown in dorsal view with anterior to the left. Magnified views of the trunk region are shown on the right. Asterisks mark regions with altered spatial distribution and reduced abundance of *isl1a*-positive Rohon-Beard (RB) neurons. Scale bars, 100 µm. **(H)** Representative WISH images illustrating wild-type-like and irregular spatial arrangements of *isl1a*-positive RB neurons following *neurog1* knockdown. The examples show variation in the spatial distribution and organization of RB neurons that does not necessarily involve their complete loss. Dorsal views, anterior to the right. Scale bars, 200 µm.

**A** **smFISH pipeline**

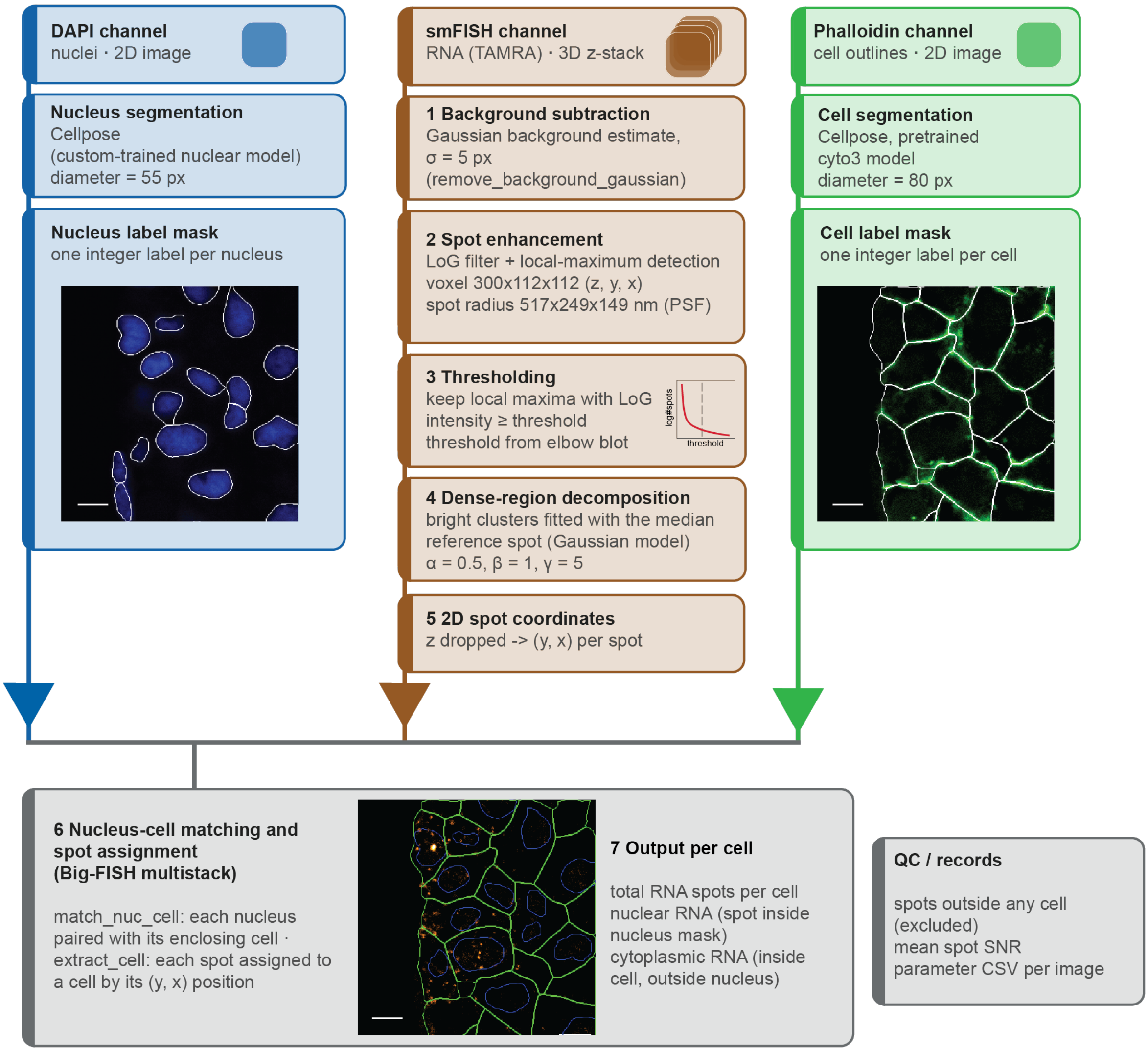



**B** ***neurog1* KD (bud stage)**

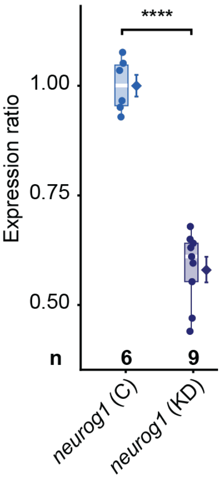

**Supplementary Figure S5. smFISH image-analysis pipeline and validation of the *neurog1* knockdown at bud stage.**

**(A)** Image-analysis pipeline. Three channels were processed per image: nuclei (DAPI, 2D), cell outlines (phalloidin, 2D) and *neurog1* smFISH signal (TAMRA, 3D z-stack). Nuclei were segmented with Cellpose using a custom-trained nuclear model (diameter 55 px), and cells with the pretrained Cellpose cyto3 model (diameter 80 px) (Stringer et al., 2021; Stringer & Pachitariu, 2025), yielding one integer label per nucleus and per cell. The smFISH channel was analyzed with Big-FISH, part of FISH-quant v2 (Imbert et al., 2022). The background was first subtracted using a Gaussian background estimate ($\sigma = 5$ px). Spots were then enhanced with a Laplacian-of-Gaussian (LoG) filter and detected as local maxima (voxel size $300 \times 112 \times 112$ nm, z, y, x; spot radius $517 \times 249 \times 149$ nm, corresponding to the point-spread function). Local maxima with a LoG intensity at or above a threshold were kept, the threshold being chosen from the elbow of the plot of spot number against threshold. Bright clusters were fitted with the median reference spot (Gaussian model; $\alpha = 0.5$, $\beta = 1$, $\gamma = 5$) to estimate the number of transcripts they contain, and spot coordinates were projected to 2D (y, x). Each nucleus was then paired with its enclosing cell, and each spot was assigned to a cell by its position (Big-FISH multistack). The output per cell was the total number of transcripts, the number of nuclear transcripts (spots inside the nuclear mask) and the number of cytoplasmic transcripts (spots inside the cell but outside the nucleus). Spots outside any cell were excluded, and the mean spot signal-to-noise ratio and all parameters were recorded for each image. Scale bars, 5 µm. **(B)** RT-qPCR of *neurog1* expression in control and *neurog1* KD embryos at bud stage, confirming that the knockdown was still effective at the stage used for smFISH. Expression was normalized to *rpl13a* and is shown relative to the mean of the control samples. Box plots show the median and interquartile range, with dots for individual biological samples; the point and bar to the right show the mean ± SEM. $n = 6$ control and 9 KD samples. *neurog1* expression in KD embryos was reduced to 0.58 of control levels (geometric fold change, 95% CI 0.51–0.66; KD efficiency 42%); Welch t-test, $t = 11.27$, $df = 12.79$, $p = 5.2 \times 10^{-8}$ (****). Full statistics are given in Supplementary Table S4A.

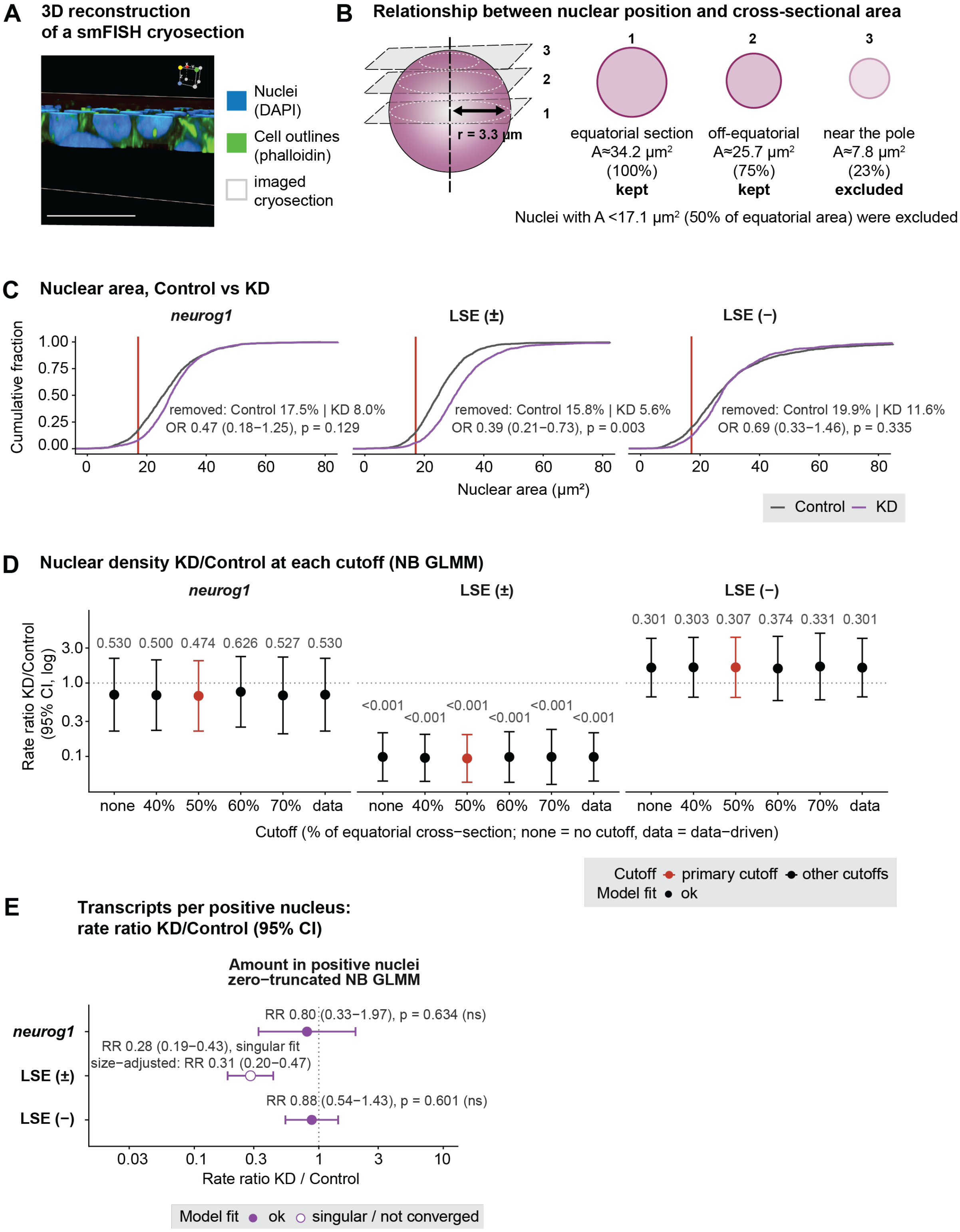

A
3D reconstruction of a smFISH cryosection
Nuclei (DAPI)
Cell outlines (phalloidin)
imaged cryosection

B
Relationship between nuclear position and cross-sectional area
3
2
1
r = 3.3 µm
1
equatorial section
A≈34.2 $µm^2$
(100%)
**kept**
2
off-equatorial
A≈25.7 $µm^2$
(75%)
**kept**
3
near the pole
A≈7.8 $µm^2$
(23%)
**excluded**
Nuclei with A <17.1 $µm^2$ (50% of equatorial area) were excluded

C
Nuclear area, Control vs KD
Cumulative fraction
1.00
0.75
0.50
0.25
0.00
*neurog1*
removed: Control 17.5% | KD 8.0%
OR 0.47 (0.18−1.25), p = 0.129
0 20 40 60 80
LSE (±)
removed: Control 15.8% | KD 5.6%
OR 0.39 (0.21−0.73), p = 0.003
0 20 40 60 80
LSE (−)
removed: Control 19.9% | KD 11.6%
OR 0.69 (0.33−1.46), p = 0.335
0 20 40 60 80
Nuclear area ($µm^2$)
Control
KD

D
Nuclear density KD/Control at each cutoff (NB GLMM)
Rate ratio KD/Control (95% CI, log)
3.0
1.0
0.3
0.1
*neurog1*
0.530 0.500 0.474 0.626 0.527 0.530
none 40% 50% 60% 70% data
LSE (±)
<0.001 <0.001 <0.001 <0.001 <0.001 <0.001
none 40% 50% 60% 70% data
LSE (−)
0.301 0.303 0.307 0.374 0.331 0.301
none 40% 50% 60% 70% data
Cutoff (% of equatorial cross−section; none = no cutoff, data = data−driven)
Cutoff
primary cutoff
other cutoffs
Model fit
ok

E
Transcripts per positive nucleus: rate ratio KD/Control (95% CI)
Amount in positive nuclei
zero−truncated NB GLMM
*neurog1*
RR 0.80 (0.33−1.97), p = 0.634 (ns)
LSE (±)
RR 0.28 (0.19−0.43), singular fit
size−adjusted: RR 0.31 (0.20−0.47)
LSE (−)
RR 0.88 (0.54−1.43), p = 0.601 (ns)
0.03 0.1 0.3 1 3 10
Rate ratio KD / Control
Model fit
ok
singular / not converged

**Supplementary Figure S6. Nuclear-area cutoff and decomposition of the knockdown effect.**
Nuclei whose cross-section in the optical section is much smaller than the nuclear equator were treated as clipped and excluded. The cutoff was defined a priori from nuclear geometry as 50% of the equatorial cross-section (17.1 $\mu m^2$, 1,364 $pixels^2$). The primary cutoff is shown in red in (C) and (D). **(A)** Three-dimensional reconstruction of a confocal image stack of a bud-stage cryosection comprising 20 optical sections. Nuclei (DAPI) are shown in blue and cell outlines (phalloidin) in green; the white box outlines the imaged cryosection. Scale bar, 55 μm. The section thickness is of the same order as the nuclear diameter, so that many nuclei are cut rather than captured at their equator. **(B)** Relationship between the position of a nucleus within the section and its cross-sectional area (A). A spherical nucleus with a radius (r) of 3.3 μm has an equatorial cross-section of 34.2 $\mu m^2$ (100%, plane 1); sections taken away from the equator yield progressively smaller areas. The planes shown are examples (plane 2, 1.65 μm from the center: 25.7 $\mu m^2$, 75%; plane 3, 2.9 μm from the center: 7.8 $\mu m^2$, 23%). Nuclei with an area below 17.1 $\mu m^2$ were excluded from the primary analysis. **(C)** Cumulative distribution of nuclear area in control and knockdown (KD) embryos for each experiment (all segmented nuclei). Text in each panel: percentage of all segmented nuclei removed by the primary cutoff in control and KD embryos, and the odds ratio (OR) KD/control for a nucleus being removed, with 95% Wald confidence interval (CI) and p-value, from a binomial generalized linear mixed model (GLMM), removed ~ condition + (1 | embryo/section). The proportion of removed nuclei did not differ significantly between conditions in the *neurog1* and LSE (−) experiments, whereas in the LSE (±) experiment fewer nuclei were removed in KD than in control embryos (5.6% vs 15.8%; OR 0.39, $p = 0.003$) (Supplementary Table S5D).
**(D)** KD/control rate ratio (RR) of nuclear transcript density at each cutoff, from the negative-binomial (NB) GLMM used in Figure 4 (nuclear spots ~ condition + offset(log nuclear area) + (1 | embryo/section)). All segmented cells were included, except cells with a cell area ≤ nuclear area, cells above an upper threshold on total RNA and sections with < 7 cells. The threshold was the median + 4 × median absolute deviation (MAD) of log(1 + total RNA) of the expressing control cells at the primary cutoff, and was kept at that value for every cutoff. The model is shown without a nuclear-area cutoff (none), at 40–70% of the equatorial cross-section, and at a data-driven lower limit (data; 3.9 $\mu m^2$, below which there were too few nuclei to evaluate; Supplementary Table S5E). Points and bars: RR with 95% Wald CI (logarithmic scale); numbers above: p-values; dotted line: RR = 1 (no change). All models converged. The RR varied only slightly across cutoffs (*neurog1* 0.67–0.76; LSE (±) 0.09–0.10; LSE (−) 1.58–1.68), indicating that the estimates are robust to the choice of cutoff (Supplementary Table S5C). **(E)** RR KD/control of the transcript rate in nuclei with ≥ 1 transcript, from a zero-truncated NB GLMM (nuclear spots ~ condition + offset(log nuclear area) + (1 | embryo/section)). This is the "amount" part of a two-part (hurdle) decomposition of the knockdown effect; the corresponding "on/off" part, the fraction of transcript-positive nuclei, is shown in Figure 4E. The cells were selected as in Figure 4; only transcript-positive nuclei entered this model: 293 nuclei from 5 control / 5 KD embryos for *neurog1*, 341 from 5 / 3 embryos for LSE (±), and 218 from 6 / 4 embryos for LSE (−). Points and bars: RR with 95% Wald CI (logarithmic scale); dotted line: RR = 1; ns, not significant. Open symbol: singular fit; the p-value of this model is not interpreted. For LSE (±), the same model adjusted for centered log nuclear area gave RR 0.31 (0.20–0.47). Full statistics are given in Supplementary Table S5B.

### SUPPLEMENTARY TABLES

Supplementary Table S1_TSS-Calls

Supplementary Table S2_GO-Statistics

Supplementary Table S3_Reagents and oligonucleotides

Supplementary Table S4_Knockdown validation

Supplementary Table S5_smFISH statistics
